# Pooled Gaussian Models for Single-Cell Inference and Prediction

**DOI:** 10.64898/2026.12.18.775337

**Authors:** Conrad Oakes, Lior Pachter

**Affiliations:** Division of Biology and Biological Engineering, California Institute of Technology, Pasadena, CA, 91125, USA; Department of Computing and Mathematical Sciences, California Institute of Technology, Pasadena, CA, 91125, USA

**Keywords:** perturbation prediction, single-cell RNA-seq, pooled Gaussian model, drug combination, genetic interaction

## Abstract

Predicting how cells respond to drugs and genetic perturbations, and to combinations of them, is a central goal of single-cell perturbation screens. We introduce PING (Perturbation Inference via Networked Gaussians) for such predictions. PING summarizes expression using gene programs and fits a pooled Gaussian model in which each perturbation’s response is shrunk toward zero according to its measurement noise. It predicts unmeasured conditions with a single model for drugs and genes alike: a combination keeps a shared fraction of the summed single effects, plus a correction specific to each perturbation. The effect of a perturbation that was never measured is extrapolated from chemically or functionally similar measured ones. We compare PING to 16 published methods, including deep-learning methods and two that build on pretrained foundation-model embeddings. On a drug screen in human PBMCs and two CRISPR screens in K562 cells, in tasks ranging from predicting pairs from single perturbations to predicting the effects of entirely new perturbations, PING is the most accurate method on nearly every task while training up to 100,000 times faster than the deep-learning baselines. On drug pairs predicted from single drugs, for example, PING reaches cosine similarity 0.86 and RRMSE 0.49, against 0.80 and 0.56 for the best published method, scGen. Its parameters correspond to interpretable gene programs and belong to individual perturbations, so the fitted model shows how each drug’s or gene’s effect changes in combination, and these per-perturbation changes predict how held-out pairs depart from additivity. These results raise questions about the current value of single-cell foundation models for predicting perturbation responses. PING is implemented as a Python package, available at https://github.com/pachterlab/OP_2026 together with the notebooks reproducing every figure and table.

## Introduction

The scaling of single-cell genomics assays has enabled, in recent years, their use for studying the effects of genetic, pharmacological, and microbial perturbations on cells. However, despite numerous machine learning frameworks for inference and prediction with such data, the genomics setting presents unique challenges, including numerous technical artifacts, complex inherent biological stochasticity, and heterogeneous data.

In recent years, neural network based methods have become increasingly popular as tools for inferring and predicting the response of single cells to perturbations because they offer flexibility and scalability, and the underlying methods have developed at an extraordinary pace as neural networks have been researched. Current methods for inference with drug perturbations include CPA (1), chemCPA (2), scVIDR (3), scGen (4), CellOT (5), CellFlow (6), PerturbNet (7), biolord (8), and ARC/STATE (9) (summarized in Table 1). These attempt to solve the prediction task with models that typically have millions of parameters, and in the largest cases hundreds of millions, which comes at a cost in interpretability, as the latent spaces are difficult to understand. Moreover, several benchmarks suggest that existing deep-learning tools often fail to outperform simple linear baselines for perturbation prediction (10).

**Table 1.**
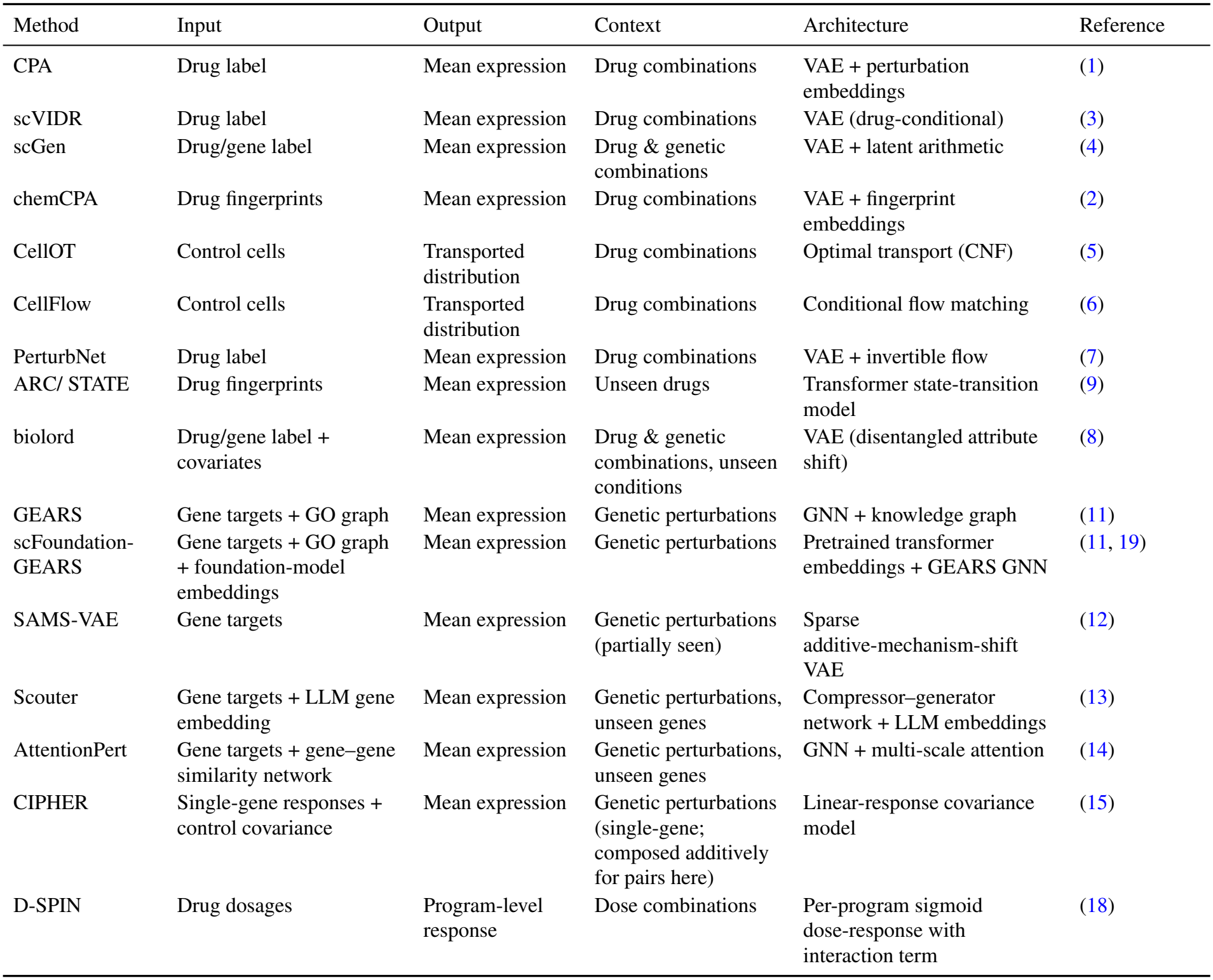
Baseline methods benchmarked against PING in this paper.

| Method | Input | Output | Context | Architecture | Reference |
|---|---|---|---|---|---|
| CPA | Drug label | Mean expression | Drug combinations | VAE + perturbation embeddings | (1) |
| scVIDR | Drug label | Mean expression | Drug combinations | VAE (drug-conditional) | (3) |
| scGen | Drug/gene label | Mean expression | Drug & genetic combinations | VAE + latent arithmetic | (4) |
| chemCPA | Drug fingerprints | Mean expression | Drug combinations | VAE + fingerprint embeddings | (2) |
| CellOT | Control cells | Transported distribution | Drug combinations | Optimal transport (CNF) | (5) |
| CellFlow | Control cells | Transported distribution | Drug combinations | Conditional flow matching | (6) |
| PerturbNet | Drug label | Mean expression | Drug combinations | VAE + invertible flow | (7) |
| ARC/ STATE | Drug fingerprints | Mean expression | Unseen drugs | Transformer state-transition model | (9) |
| biolord | Drug/gene label + covariates | Mean expression | Drug & genetic combinations, unseen conditions | VAE (disentangled attribute shift) | (8) |
| GEARS | Gene targets + GO graph | Mean expression | Genetic perturbations | GNN + knowledge graph | (11) |
| scFoundation-GEARS | Gene targets + GO graph + foundation-model embeddings | Mean expression | Genetic perturbations | Pretrained transformer embeddings + GEARS GNN | (11, 19) |
| SAMS-VAE | Gene targets | Mean expression | Genetic perturbations (partially seen) | Sparse additive-mechanism-shift VAE | (12) |
| Scouter | Gene targets + LLM gene embedding | Mean expression | Genetic perturbations, unseen genes | Compressor–generator network + LLM embeddings | (13) |
| AttentionPert | Gene targets + gene–gene similarity network | Mean expression | Genetic perturbations, unseen genes | GNN + multi-scale attention | (14) |
| CIPHER | Single-gene responses + control covariance | Mean expression | Genetic perturbations (single-gene; composed additively for pairs here) | Linear-response covariance model | (15) |
| D-SPIN | Drug dosages | Program-level response | Dose combinations | Per-program sigmoid dose-response with interaction term | (18) |

Additionally, genetic perturbations, such as those by CRISPR-seq or Perturb-seq methods, are analogous to drug perturbations in the sense that similar methods can be used for inference and prediction. Indeed, there have been several models developed with this analogy in mind, such as the previously mentioned scGen and biolord, plus methods such as GEARS (11), SAMS-VAE (12), Scouter (13), AttentionPert (14), and CIPHER (15).

A further family of methods, namely single-cell “foundation models” (e.g. scGPT, scFoundation, Geneformer, UCE, scBERT, GenePT), pretrain large transformer architectures on broad scRNA-seq corpora and repurpose the learned representations for perturbation-effect prediction. Two large-scale benchmarking efforts (PerturBench (16) and scPerturBench (17)) each compared a broad range of published and baseline models, including several single-cell foundation models, and both corroborated the finding of Ahlmann-Eltze et al. (10) that no model architecture consistently outperforms simpler baselines.

We hypothesized that a pooled Gaussian model, a step beyond basic linear baselines yet far simpler than deep neural networks, could be competitive across a wide range of inference and prediction tasks with current datasets while also being more interpretable. We developed an implementation called PING (Perturbation Inference via Networked Gaussians), which emphasizes interpretable predictions of transcriptional responses to perturbations (Figure 1). PING is a statistical framework for single-cell perturbation data that estimates a condition-level response vector, where a condition may be a drug treatment, a CRISPR perturbation, a combination of either, or any user-defined experimental group. PING first estimates condition means and response uncertainty under a pooled Gaussian model. It then predicts unmeasured conditions with the same two components for drugs and genes alike. First, each perturbation’s own single effect is measured and shrunk toward zero by its sampling noise or, for a perturbation never profiled on its own, extrapolated from chemically or functionally similar ones. Second, a pair model is inferred, in which a combination keeps a fraction of the summed single effects that is shared by all pairs, and each perturbation adds a correction of its own that is the same in every pair it enters. We evaluate this architecture on three tasks of increasing extrapolation difficulty, each posed identically for drug and genetic perturbations: predicting combinations from single-perturbation profiles alone, predicting combinations when some combinations are also observed in training, and predicting an entirely new perturbation, alone or in combination.

**Fig. 1.**
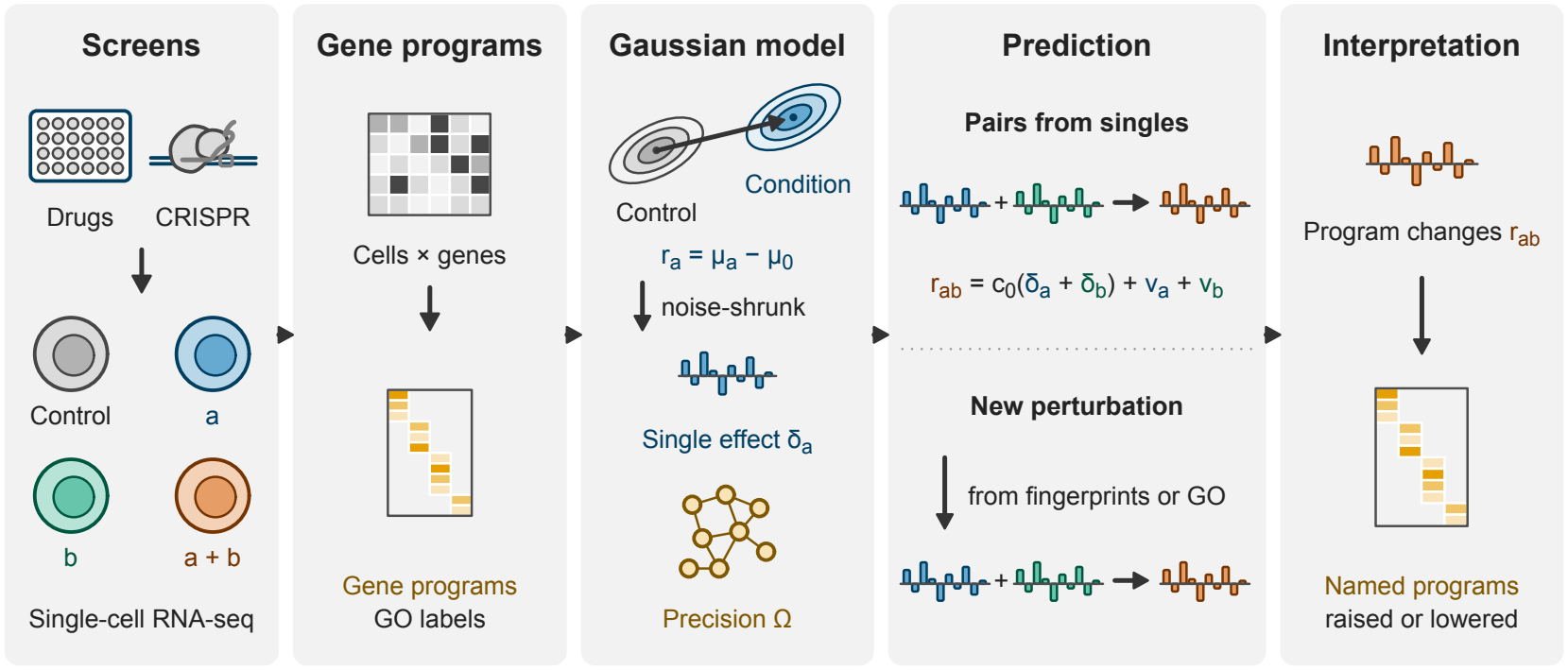
Overview of PING. PING predicts responses to drug and genetic perturbations with one statistical pipeline whose every quantity is read in gene programs. From left to right: single-cell RNA-seq of control cells and of cells under single perturbations (*a, b*) and their combinations (*a* + *b*), from drug or CRISPR screens; expression summarized into disjoint, non-negative gene programs, each labelled by its strongest Hallmark or GO enrichment; a pooled Gaussian model in program space, in which a condition’s response is its mean minus that of its matched controls, shrunk toward zero by its sampling noise into the single effect 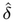 that the pair model combines, and all conditions share one precision matrix Ω, the inverse of the covariance among the programs; predictions of combinations from single effects by the pair model (a shared fraction *c*_0_ of the summed single effects plus a correction of each perturbation’s own), with the corrections fit on observed pairs when some are seen, and of perturbations never profiled, whose single effect is extrapolated by molecular-fingerprint or GO similarity and then enters the same pair model; and interpretation, where a response (here 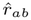) and each perturbation’s change in combination are read as changes of named programs.

Every quantity PING estimates is expressed in gene programs rather than in terms of effects on individual genes. By gene programs, we mean non-negative combinations of genes learned from the data and labelled by their strongest Hallmark or Gene Ontology enrichment. A predicted or measured response therefore says directly which programs a perturbation raises or lowers. While inference at the gene-program level comes at some cost in resolution, it reduces the number of parameters in the model, so that estimates are less noisy and small changes shared across many genes become detectable (**?**), an approach also taken by D-SPIN (18). The pair model’s parameters belong to individual perturbations, so they can be read the same way. Each perturbation’s correction gives how much of its own effect it loses in combination, and in which programs. The most strongly acting drugs and genes lose a further part of their own effect when combined, mostly along their own direction. These per-perturbation corrections predict how held-out pairs depart from additivity well above chance. Finally, the Gaussian model’s covariance among programs, estimated from cell-to-cell variation alone, matches how the programs co-vary across perturbation responses on both genetic screens: perturbations move cells mainly along directions in which cells already vary.

## Results

To benchmark PING, we made use of three datasets: one drug and two genetic perturbation studies. The drug study is a Peripheral Blood Mononuclear Cell (PBMC) dataset first published byJiang et al. (18) alongside their D-SPIN model (with subsets consisting of dosage, combination, and single drug panels). The two genetic perturbation studies are a K562 CRISPR activation screen (20) (CRISPRa) and a K562 CRISPR interference screen (21) (CRISPRi). Table 2 summarizes the three datasets. The PBMC drug panel and the K562 CRISPRa screen are the primary benchmarks reported in the main text. The K562 CRISPRi screen is analyzed identically but reported in the Supplement (*Supplementary dataset*) as a replication: each of its prediction tasks holds only 6 to 19 held-out conditions per seed, too few to rank methods reliably. Full per-method benchmark tables are given alongside each result in the Results section and in the Supplemental Tables. For all studies, the datasets were summarized into gene expression programs: disjoint, non-negative sets of co-varying genes, learned from the expression data alone by an orthogonal semi-nonnegative matrix factorization, a variant of the orthogonal NMF thatJiang et al. (18) use for program discovery. The number of programs is chosen per dataset from the data. Because the programs are disjoint gene sets, *k* programs explain at least as much of the variance of the weighted expression as the *k* highest variance genes explain alone, and exactly that much if genes vary independently; the excess over this reference measures the variation that genes share. We use the smallest number of programs whose excess is within the spread between random starts of the largest excess attained: 20 programs for the PBMC drug-pair panel, 11 for the PBMC dosage grids, 18 for the full PBMC panel, and 9 for each K562 screen (Supplemental Figure S1). No fixed number of genes is selected: every detected gene is weighted by how far its variance exceeds that of a typical gene at its expression level, and a gene enters the programs only if that excess is larger than the scatter among typical genes explains (Methods, *Datasets and Gene Programs*). For all combination studies, a standard additive baseline is included, where the effect of a combination of perturbations is assumed to simply be the sum of the two individual effects; this generally leads to correct prediction of the direction of effect, but overestimation of the size of the effect. Cosine similarity and RRMSE (relative root mean squared error) between a predicted response vector and the ground truth are the primary metrics throughout (Section M10): together they separate the direction of a predicted effect from its magnitude, and both are invariant to a common rescaling of the responses and so remain comparable across methods and response-space normalizations in a way raw MSE is not. Global *R*^2^ is additionally reported for the PBMC dosage and new-drug benchmarks. RRMSE = 1 corresponds exactly to the trivial zero-prediction baseline; values below 1 indicate better-than-trivial magnitude calibration and values above 1 worse. For cosine similarity, 1 represents perfect directional accuracy and 0 none. Beyond ranking methods, we also ask whether a prediction is accurate enough to act on, and call a prediction *viable* when it clears two thresholds together: mean cosine similarity *>* 0.75 and RRMSE *<* 0.5 (Discussion).

**Table 2.** Datasets. Cells and conditions after filtering. Genes are those in the baselines’ input (for the dosage grids, which no gene-space baseline uses, those in the release); PING’s programs weight 507 to 1,801 of them (Methods). The PBMC dosage and drug-pair subsets are disjoint cell populations, and the new-drug panel spans many additional single-drug conditions. The K562 CRISPRi screen is a supplementary dataset, reported in the Supplement.

| Dataset | Source | Cells | Genes | Conditions |
|---|---|---|---|---|
| PBMC drug-pair panel | Jiang et al. (18), CD3-stimulated | 17,686 | 17,220 | 12 drugs, 65 pairs; 200 cells per condition |
| PBMC dosage grids | same release | 173,412 | 32,738 | 90 conditions in two drug grids, 55 combinations |
| PBMC new-drug panel | same release | 973,465 | 21,145 | 495 fingerprinted drugs: 786 single-drug, 69 pair, 151 control conditions |
| K562 CRISPRa screen | Norman et al. (20), GSE133344 | 103,261 | 33,694 | 103 single, 130 double, 1 control |
| K562 CRISPRi screen | Replogle et al. (21), GSE146194 | 37,238 | 33,694 | 41 single, 37 double, 1 control |

PING’s native normalization is PFlog (shifted-CLR). Unlike log1p(CP10K), which corrects only the overall per-cell scale, PFlog additionally removes residual sequencing-depth structure that a fixed per-cell scale factor does not fully account for, while preserving each gene’s rank information and stabilizing technical (count-sampling) variance (22). Nonetheless, PING’s primary reported numbers used log1p(CP10K) (logcp10k) normalization, as this allowed the program loadings to be used to transfer the gene-level results of other methods into program space. This substitution cost PING some accuracy. An identical PFlog refit with the same gene weights (7 programs under PFlog, 9 under logcp10k, each chosen by the same rule) attained a better RRMSE than logcp10k in all four K562 CRISPRa strata and a better cosine in three (for unseen single genes, for example, cosine 0.722 vs. 0.652 and RRMSE 0.781 vs. 0.864). Where both genes of a pair were seen in training, the cosines were equal (0.970 for both, RRMSE 0.364 vs. 0.366) (Supplemental Table S14). Each normalization was scored against its own program-space ground truth, so this comparison measured PING’s accuracy under the two normalizations rather than placing both on one scale. PING’s reported logcp10k numbers are therefore conservative.

Results below are organized by prediction task rather than by dataset, with the drug and genetic regimes side by side within each task. The same PING model was used throughout. A pair *a, b* was predicted as 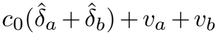, from the two single effects 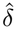, a retention factor *c*_0_ shared by all pairs, and per-perturbation corrections *v* (Methods, *Pair prediction*). The three tasks differed only in what was available to fit it. With no combinations in training, *c*_0_ and *v* could not be estimated from pairs, and PING reduced to the additive sum of the two single effects (PING (EB)) or, with *c*_0_ estimated from the single effects alone, to its moment-scaled form (PING (Moment)). With some combinations in training, *c*_0_ and *v* were fit to them. For a perturbation never profiled on its own, its single effect was extrapolated from similar perturbations (by molecular-fingerprint similarity for drugs and Gene Ontology similarity for genes), and it entered the same fitted pair model with no correction of its own. Since PING uses gene programs rather than raw gene expression, the outputs of other tools were converted to gene program space using the same gene loadings and scored against the same program-space ground truth (Section M9). The exception was a small set of methods whose trained-model output cannot be meaningfully re-expressed in gene program space, either because they train on a restricted gene panel that does not adequately cover the program loadings (AttentionPert, scFoundation-GEARS, SAMS-VAE) or because their native normalization does not match the loadings’ fit (CIPHER’s PFlog variant). These were instead compared in their own native response space, as noted wherever this applies.

## 1. Prediction from Singles Alone

In this task no combination was available for training, so every method had to predict a pair from the two perturbations’ single profiles alone. For PING the pair model then reduced to the sum of the two single effects, with no correction of either perturbation and no data from which to estimate how much a combination retains. PING (EB) reported the sum of the two empirical-Bayes shrunk single effects, and PING (Moment) rescaled it by the one retention factor that can be estimated from single profiles alone, namely the factor that makes a summed pair’s typical squared magnitude match twice a single perturbation’s.

### 1.1. Drug: Pairs from Only Singles

The PBMC drug-pair panel contained 17,686 cells, 12 single drugs, and 65 double-perturbation conditions used for prediction evaluation in a 20-dimensional program basis. While 12 drugs yield 66 unordered pairs, only 65 appeared in our panel because the Cerdulatinib–Vorinostat combination was never profiled in the source drug-response dataset of Jiang et al. (18). We therefore excluded that pair, and all pairwise benchmarks below (including the leave-one-combination-out setting, Section 2.1) operated on the 65 profiled combinations. In the all-pairs setting every method was given the 12 single-drug conditions and the matched controls for training and predicted all 65 pair conditions, and no pair condition was used in training. These drug-pair benchmarks were run with three independent seeds, and all reported values are means across the three seeds.

Without training pairs, PING predicted a drug combination with one of two additive forms of its pair model. PING (EB) shrank each single-drug response toward zero using that drug’s own sampling noise (Section M4) and summed the two denoised estimates. PING (Moment) summed the two single-drug responses and rescaled the sum by a single factor, fit once across the panel, so that a predicted pair’s typical squared magnitude matched twice a single drug’s, the value expected if the two effects combined without reinforcing one another (Methods, *Pair prediction*).

PING (EB) attained the best mean cosine (0.864), with PING (Moment) and the naive additive baseline just behind (both 0.857), followed by scGen and biolord (both 0.801) and CellOT (0.785). scVIDR (0.752), CPA (0.730) and PerturbNet (0.711) came next, and chemCPA (0.608) and CellFlow (0.519) trailed. On relative magnitude, PING (Moment) attained the best RRMSE (0.494), ahead of PING (EB) (0.507), with the additive baseline (0.551), scGen (0.558) and biolord (0.617) next. scVIDR (0.674), CellOT (0.676), CPA (0.703) and PerturbNet (0.713) followed, and chemCPA (0.826) and CellFlow (0.928) were furthest back. The additive baseline trailed PING (Moment) on magnitude despite matching its cosine exactly, as moment scaling by definition corrects the inflated norm of the naive sum without changing its direction (Figure 2; Supplemental Table S1). Results for all benchmarked methods are shown in Supplemental Figure S2.

**Fig. 2.**
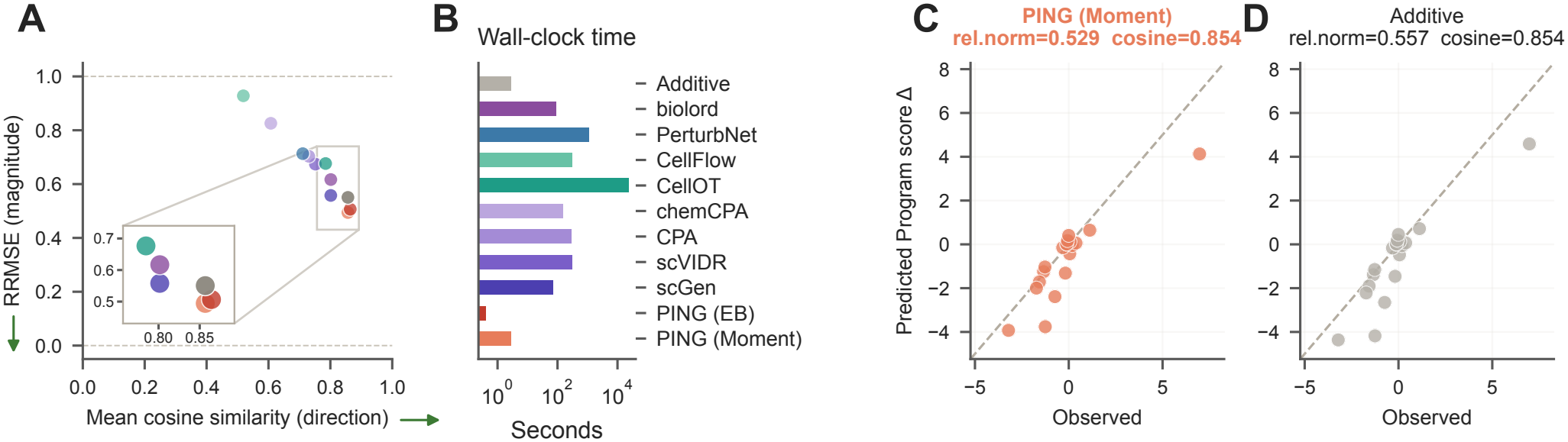
PBMC all-pairs drug-combination prediction benchmark. **(A)** Mean cosine similarity (direction accuracy, higher is better) versus RRMSE (magnitude accuracy, lower is better) for each method averaged across three seeds. **(B)** Wall-clock training time per seed (log scale). The bar colours identify the methods in **(A). (C)** PING (Moment) predicted vs. observed program-score responses for the case-study condition (Bortezomib–Dasatinib, CD3 cells), where each point is one of the 20 programs. **(D)** Additive baseline (sum of single-drug effects) for the same condition, annotated with its relative residual norm and cosine for direct comparison against the PING (Moment) panel **(C)**.

### 1.2. Genetic: Pairs from Only Singles

The genetic analog of the drug all-pairs setting above had zero double-gene conditions in training, every available single-gene effect disclosed, and the task of predicting double-perturbation effects (Methods, *All-pairs setting*). The K562 CRISPRa screen comprised 234 conditions (one control, 103 single-gene, and 130 double-gene conditions, with 103,261 cells). In this setting all 103 of its single-gene conditions were available for training and none of its double-gene conditions were. The test set was each seed’s held-out double-gene pool from the standard split, comprising 73, 82, and 74 conditions across the three seeds.

On the K562 CRISPRa screen, the additive baseline and both PING variants were the strongest methods (cosine 0.962–0.963 for all three), with scGen second (cosine 0.862, RRMSE 0.570). The additive baseline and PING (Moment) agreed exactly on direction. This is unsurprising, since both predict the same quantity, the sum of the pair’s two constituent single-gene effects, and differ only in how that sum’s magnitude is corrected. PING (EB), which shrinks each single-gene effect before summing, matched them to within 0.001. On magnitude, PING (Moment) attained the best RRMSE (0.408), ahead of PING (EB) (0.436) and the additive baseline (0.439). GEARS, retrained with no double-gene conditions, attained cosine 0.669 (RRMSE 0.826). CIPHER’s PFlog variant attained cosine 0.634 (RRMSE 0.724), and its logcp10k variant, projected the same way as GEARS and scGen (Methods), attained 0.451 (RRMSE 0.875) (Figure 3). The complete comparison is given in Supplemental Table S8, per-seed detail in Supplemental Table S9, and every method’s own case study in Supplemental Figure S6. On the supplementary K562 CRISPRi screen, PING (Moment) attained the best RRMSE (0.752) and shared the best cosine with the additive baseline (0.862, with an additive RRMSE of 0.805). PING (EB) was just behind (cosine 0.860, RRMSE 0.784), and all three were far ahead of every trained baseline (Supplemental Figure S11).

**Fig. 3.**
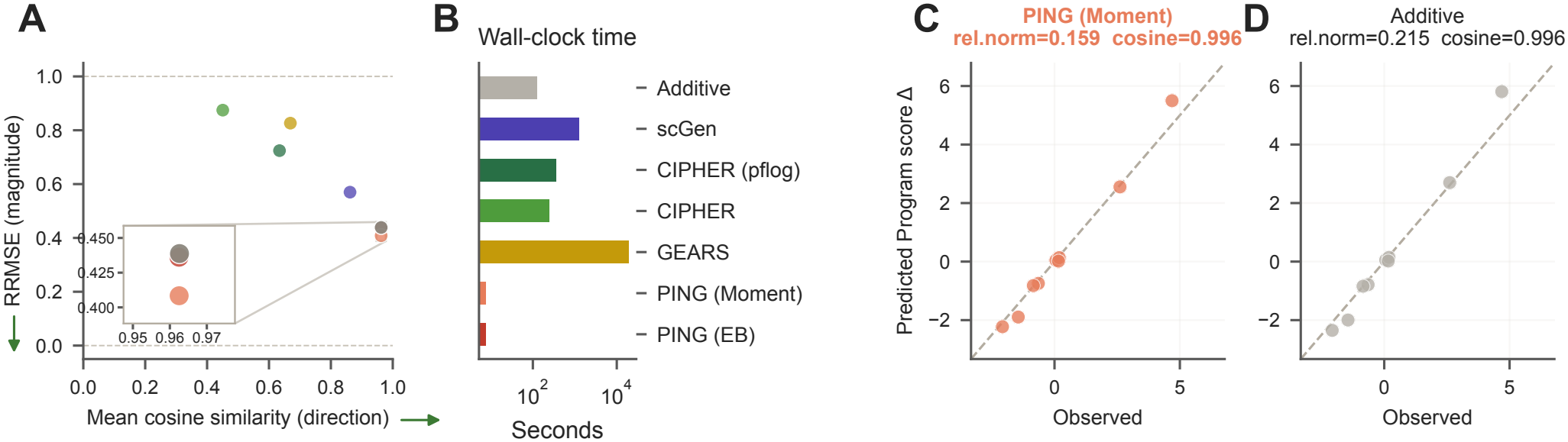
Genetic all-pairs setting on the K562 CRISPRa screen: predicting double-perturbation effects from disclosed single-perturbation effects alone. Every method is given every available gene’s single-perturbation effect and predicts double-perturbation effects with zero double-gene conditions in training, and evaluation is fixed at each seed’s full held-out double-gene pool of the standard split. **(A)** Mean cosine similarity versus RRMSE, 3-seed means (Supplemental Table S8). **(B)** Wall-clock training time per seed (log scale). The bar colours identify the methods in **(A). (C)** PING (Moment) predicted vs. observed program-score responses for a representative held-out pair. **(D)** Additive baseline for the same pair, annotated with its relative residual norm and cosine. Once every constituent single effect is available, the additive baseline and PING’s naive-sum variants recover the joint effect most tightly. GEARS trained on single genes alone (cosine 0.669) improves on its standard-split result over the same pool (0.591) but remains well behind them.

## 2. Prediction from Singles and Some Pairs

This task asked what a method gains from observing some combinations in training. For PING, this is where the pair model was fit. The shared retention factor and the per-perturbation corrections were estimated from the training combinations, so a held-out pair was predicted from its two single effects together with what other pairs had shown about each of its members. How the held-out pairs were chosen differed by dataset, driven by scale rather than by a difference in the underlying question. PBMC’s drug-pair panel is small (65 combinations across 12 drugs). A single fixed train/test split would either have starved training of pair data or left too few held-out pairs for a representative estimate, so leave-one-combination-out (LOCO) cross-validation was the fairest use of this panel. PBMC’s two dosage grids were evaluated the same way, one combination-dose condition at a time. The K562 CRISPRa screen did not need this. GEARS’s standard train/test split already held out enough double-perturbation conditions (73–82 per seed) for one split to be representative, and repeating the fit per held-out pair would have been impractical for the deep-learning baselines given the much larger space of gene pairs. The genetic analog below therefore consisted of held-out doubles whose two constituent genes were each individually profiled in training, the same condition LOCO enforces for drugs. We scored every method only on the pairs for which both genes had a single-gene condition in the training split itself, so that all methods were compared on identical pairs (Methods). Under that split the K562 CRISPRa screen’s training set held 69 single-gene and 36–39 double-gene conditions per seed, its validation set 8 single-gene and 9–21 double-gene conditions, and its test set 26 single-gene and 73–82 double-gene conditions, of which 15, 16, and 9 were the pairs scored here. The same pair model was also fit, with the same protocol, over every profiled double of each K562 screen for the interpretation analyses (Section 2.4).

### 2.1. Drug: Pairs from Known Singles, Some Doubles, and Dosage

#### Drug-pair panel

The PBMC drug-pair panel is described in Section 1.1 (12 drugs, 65 profiled pairs). In the leave-one-combination-out (LOCO) setting, all values for the held-out unordered drug pair were excluded from training, but the 12 single-drug conditions and the remaining 64 pairs were retained, so each of the 65 folds trained on 76 perturbed conditions and tested on one. PING was evaluated here with its pair model (Methods, *Pair prediction*), 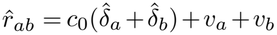, fit in each fold on the 64 retained pairs, with a retention factor shared by all pairs and one correction per drug. The plain additive sum of the two single-drug effects was scored on the same folds and did not use the retained pairs. The retained pairs should in principle also have benefited the neural-network methods, which can learn drug-drug interaction structure from them directly.

PING attained the highest mean cosine and the lowest RRMSE of any method in the LOCO setting (cosine 0.927, RRMSE 0.311), ahead of biolord (0.913, 0.446), PerturbNet (0.872, 0.512) and the additive sum (0.857, 0.551). CellFlow trailed on both metrics (0.643, 0.758). The retained pairs lowered PING’s error below the additive sum’s on 52 of the 65 pairs and raised its cosine on 55. PerturbNet improved substantially relative to the all-pairs setting (0.872 vs. 0.711 cosine), confirming that it exploited the other seen-pair conditions during training. PING was also far faster. Fitting all 65 LOCO folds, including the choice of its hyperparameters within each, took 26 seconds, against CellFlow’s ~2.1 hours, biolord’s ~3.2 hours and PerturbNet’s ~8.0 hours, each on a GPU (Figure 4B; Supplemental Table S2).

**Fig. 4.**
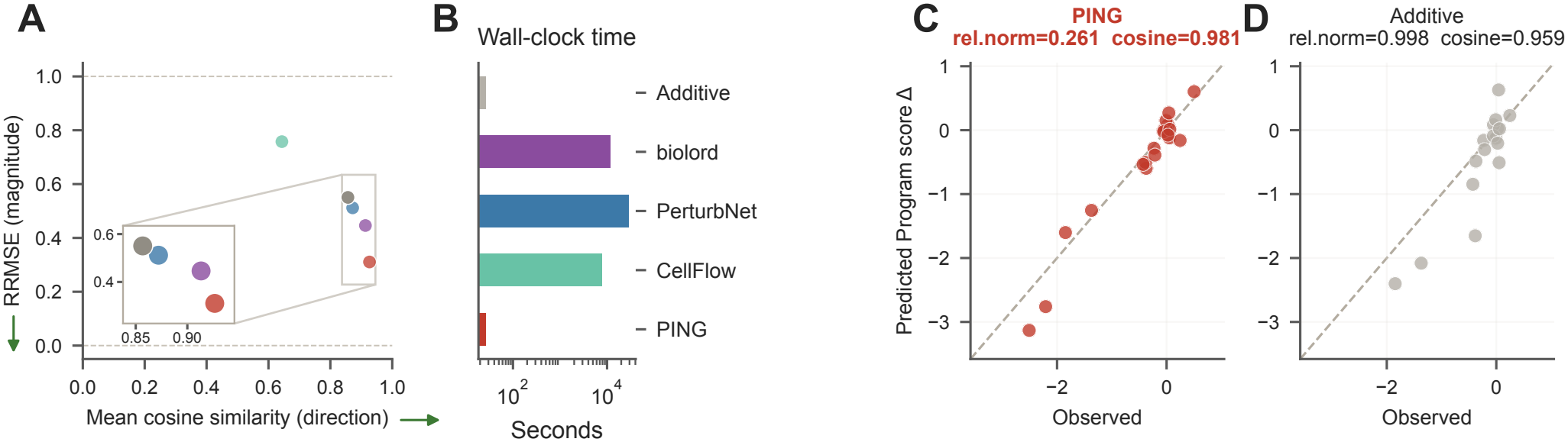
PBMC leave-one-combination-out (LOCO) prediction benchmark. **(A)** Mean cosine similarity versus RRMSE for each LOCO-capable method averaged across three seeds. **(B)** Wall-clock training time per seed (log scale). The bar colours identify the methods in **(A). (C)** PING predicted vs. observed program-score responses for the case-study condition. **(D)** Additive baseline for the same condition, annotated with its relative residual norm and cosine. Only LOCO-capable methods are included, and each is retrained independently for every held-out pair.

Results for all LOCO-capable methods are shown in Supplemental Figure S3.

The retained pairs helped on pairs of strongly and weakly acting drugs alike. On the 35 pairs that did not involve the three weakest drugs (Forsythin, Naproxen sodium and Motolimod), PING’s mean cosine was 0.970 against the additive sum’s 0.933, and its mean relative residual norm was 0.268 against 0.558. On the 30 pairs that did, PING still improved on the additive sum in both direction (0.876 vs. 0.767) and relative error (0.519 vs. 0.611), but less of these pairs’ departure from additivity was predicted. These pairs carried combination-specific effects that a per-drug correction represents only in part (Section 2.2).

##### Dosage grids

The PBMC dataset published by Jiang et al. (18) provided a useful benchmark for dosage combinations. The dosage subset contained 173,412 cells across 90 conditions for two two-drug dosage grids, Dasatinib–Halcinonide (42 conditions, comprising 30 combination-dose and 12 single-drug or vehicle conditions) and Motolimod–Tacrolimus (36 conditions, comprising 25 combination-dose and 11 single-drug or vehicle conditions), plus 12 control conditions. Each of the 55 combination-dose conditions was held out once, and the model for that fold was fit on the same grid’s single-drug conditions and its remaining 29 or 24 combinations. Because each grid is a dense factorial panel of single- and combination-dose conditions, the departure from additivity could be learned from a grid’s other combinations and evaluated by leave-one-combination-out (LOCO) cross-validation (Methods, *Dosage*). We compared three models. The first was a purely additive baseline (the sum of the two constituent single-dose responses, with no interaction term of any kind). The second was the D-SPIN dose-response model of Jiang et al. (18), which fits each program’s two sigmoid dose-response curves and an interaction term simultaneously by nonlinear least squares against the training data. The third was PING’s pair model with each drug at each dose treated as one perturbation. The PING model’s one addition was that a drug’s corrections at neighbouring doses were expected to be similar, so a dose seen in few training combinations borrowed from the drug’s other doses.

The purely additive model has no mechanism for the non-linear norm changes along a dose-response curve. Mean cosine confirmed directional agreement with the observations, but global *R*^2^ was negative in both grids (−0.827 and −1.298, and 0.070 overall), meaning the raw additive sum performed worse than predicting each grid’s mean at held-out combination doses. With the rest of the grid available for training, PING’s pair model and D-SPIN were both far ahead of the additive sum on nearly every held-out combination. D-SPIN was ahead on Dasatinib–Halcinonide (cosine 0.977 against PING’s 0.956, RRMSE 0.209 against 0.275 and global *R*^2^ 0.885 against 0.802), and PING was ahead on Motolimod–Tacrolimus (cosine 0.938 and 0.952, RRMSE 0.330 and 0.299, global *R*^2^ 0.711 and 0.763). The typical retention was 0.61 on Dasatinib–Halcinonide and 0.57 on Motolimod–Tacrolimus, so these combinations kept about the same fraction of their summed single-dose effects as the drug pairs above before each dose’s own correction. The selected dose-kernel length scale spanned two decades of dose on Dasatinib–Halcinonide and half a decade on Motolimod–Tacrolimus. The kernel changed accuracy little on either grid (without it, cosine 0.953 and RRMSE 0.271 on Dasatinib–Halcinonide, and 0.954 and 0.294 on Motolimod–Tacrolimus; Supplemental Table S5). Because D-SPIN’s joint fit must redo its full nonlinear optimization independently per program on every held-out fold, while PING’s pair model is a linear Gaussian model with four hyperparameters, D-SPIN took about 90 times longer to run this same comparison (1,217 s against 13 s; Figure 5B). Every model in Table 3 beat chance matching by permutation test (*p <* 0.0001) on mean cosine (Figure 5). A model comparison and a sensitivity analysis of accuracy versus the number of combination conditions used for training (mirroring the ablation of Jiang et al. (18), extended to PING and to a wider size range) are reported in Supplemental Tables S5 and S6 and Supplemental Figures S19 and S20. The two models separated when few combinations were known. PING had the lowest RRMSE of the three models at every training-set size from one to ten combinations on Dasatinib–Halcinonide and at every size on Motolimod–Tacrolimus, and the highest mean cosine up to three combinations on Dasatinib–Halcinonide and at every size on Motolimod–Tacrolimus. D-SPIN’s per-program fits, by contrast, remained unstable on magnitude (pooled RRMSE above 2) through ten training combinations on both grids. From 15 combinations onward D-SPIN was ahead on Dasatinib–Halcinonide (cosine 0.974 against 0.945 and RRMSE 0.239 against 0.304 at 15, and 0.977 against 0.956 and 0.213 against 0.277 at 20), whereas on Motolimod–Tacrolimus PING remained ahead at 20 (cosine 0.944 against 0.931, RRMSE 0.325 against 0.357). With the single training combination at saturating doses chosen by Jiang et al. (18), PING was ahead on Dasatinib–Halcinonide (cosine 0.811 against 0.775, RRMSE 0.609 against 0.769) and D-SPIN on Motolimod–Tacrolimus (cosine 0.905 against 0.790, RRMSE 0.435 against 0.702).

**Fig. 5.**
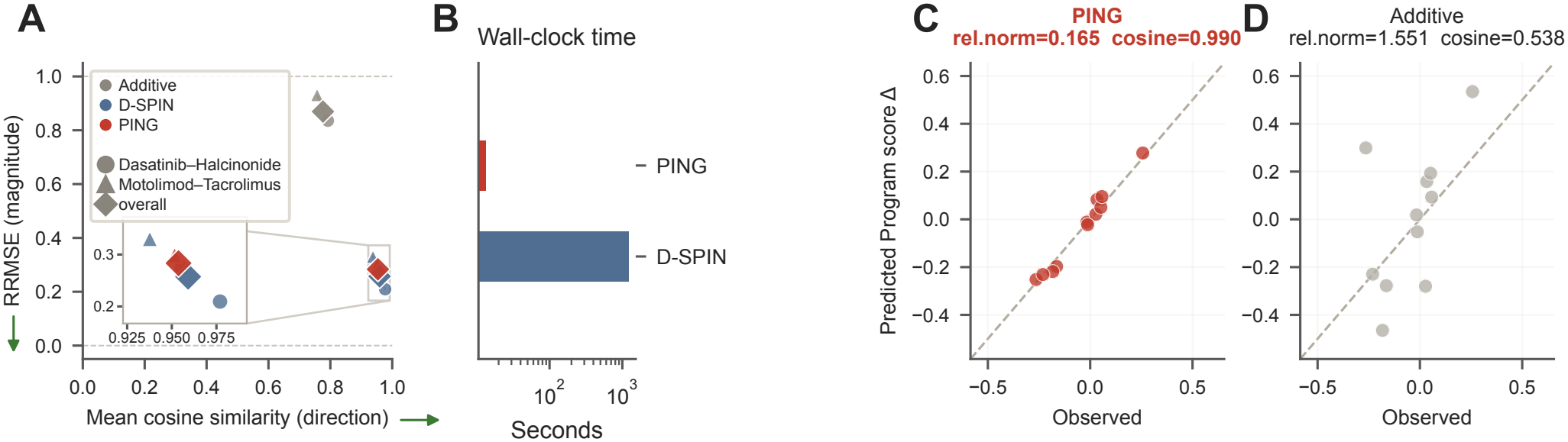
PBMC drug-dosage combination prediction benchmark. **(A)** Mean cosine similarity versus RRMSE under leave-one-combination-out cross-validation, for the additive baseline, D-SPIN’s dose-response model (reimplemented; Methods), and PING’s pair model, for each dose grid and overall (marker shape). The inset enlarges the region containing D-SPIN and PING. **(B)** Measured wall-clock fitting time (log scale, summed across both grids, with the additive baseline omitted since its cost is trivial arithmetic). D-SPIN needs a full nonlinear refit per program on every held-out fold, while PING’s pair model is a linear Gaussian model (Methods). **(C–D)** Predicted vs. observed program-score responses on a representative held-out combination-dose condition, for PING **(C)** and the additive baseline **(D)**, annotated with relative residual norm and cosine.

**Table 3.** PBMC dosage held-out prediction (leave-one-combination-out), three models. Permutation *p <* 0.0001 for mean cosine and for global *R*^2^ in every row (10,000 permutations). “D-SPIN” uses the beta-scaled reading of their interaction term (Methods), and the unscaled reading is in Supplemental Table S5. The median relative residual norm over the 55 combinations is 0.273 for D-SPIN and 0.287 for PING, and the largest 0.94 and 0.80. Wall-clock is measured fitting time (Additive’s closed-form computation is sub-0.1s, shown as 0.0s).

| Grid | Model | Cond. | Mean cosine | RRMSE | Global *R*<sup>2</sup> | Wall-clock |
|---|---|---|---|---|---|---|
| Dasatinib–Halcinonide | Additive | 30 | 0.792 | 0.835 | −0.827 | 0.0s |
|  | D-SPIN | 30 | **0.977** | **0.209** | **0.885** | 3.3m |
|  | PING | 30 | 0.956 | 0.275 | 0.802 | 7.9s |
| Motolimod–Tacrolimus | Additive | 25 | 0.757 | 0.931 | −1.298 | 0.0s |
|  | D-SPIN | 25 | 0.938 | 0.330 | 0.711 | 17.0m |
|  | PING | 25 | **0.952** | **0.299** | **0.763** | 5.3s |
| Overall | Additive | 55 | 0.776 | 0.869 | 0.070 | 0.0s |
|  | D-SPIN | 55 | **0.959** | **0.257** | **0.919** | 20.3m |
|  | PING | 55 | 0.954 | 0.283 | 0.901 | 13.3s |

### 2.2. Drug: Drugs That Converge on T-Cell Activation Saturate One Another

Because PING’s pair model gives every drug one change that it carries into all of its combinations, and expresses that change in annotated gene programs (Methods), a fit can be read as a statement of what each drug does differently when it is not acting alone. On the PBMC drug-pair panel that statement was consistent across drug classes. A combination kept on average 62% of its summed single effects, and what was lost was lost in the programs the drugs share.

Nine of the twelve drugs acted strongly on their own, and they reach the T cell by different routes. The kinase inhibitors Dasatinib, Bosutinib and Cerdulatinib block signalling downstream of the T-cell receptor and cytokine receptors, Tacrolimus blocks calcineurin, Halcinonide is a glucocorticoid, Temsirolimus inhibits mTOR, Belinostat and Vorinostat inhibit histone deacetylases, and Bortezomib inhibits the proteasome. Despite these different targets, all nine lowered the same programs when given alone, namely the interferon-gamma response, IL2–STAT5 signalling, cell killing and the response to inorganic substances, with coagulation and protein folding lowered by eight and complement by four. In combination each drug gave part of this back. The change fit by PING raised the interferon-gamma response, the inorganic-substance response and protein folding for all nine drugs and IL2–STAT5 signalling for eight (coagulation for six, complement for three, and cell killing for two; Figure 6B). The picture was one of convergence. Drugs with different targets suppressed the same T-cell activation and interferon programs, a program already suppressed by one drug had less left to lose, and so the second drug added less than it did alone.

**Fig. 6.**
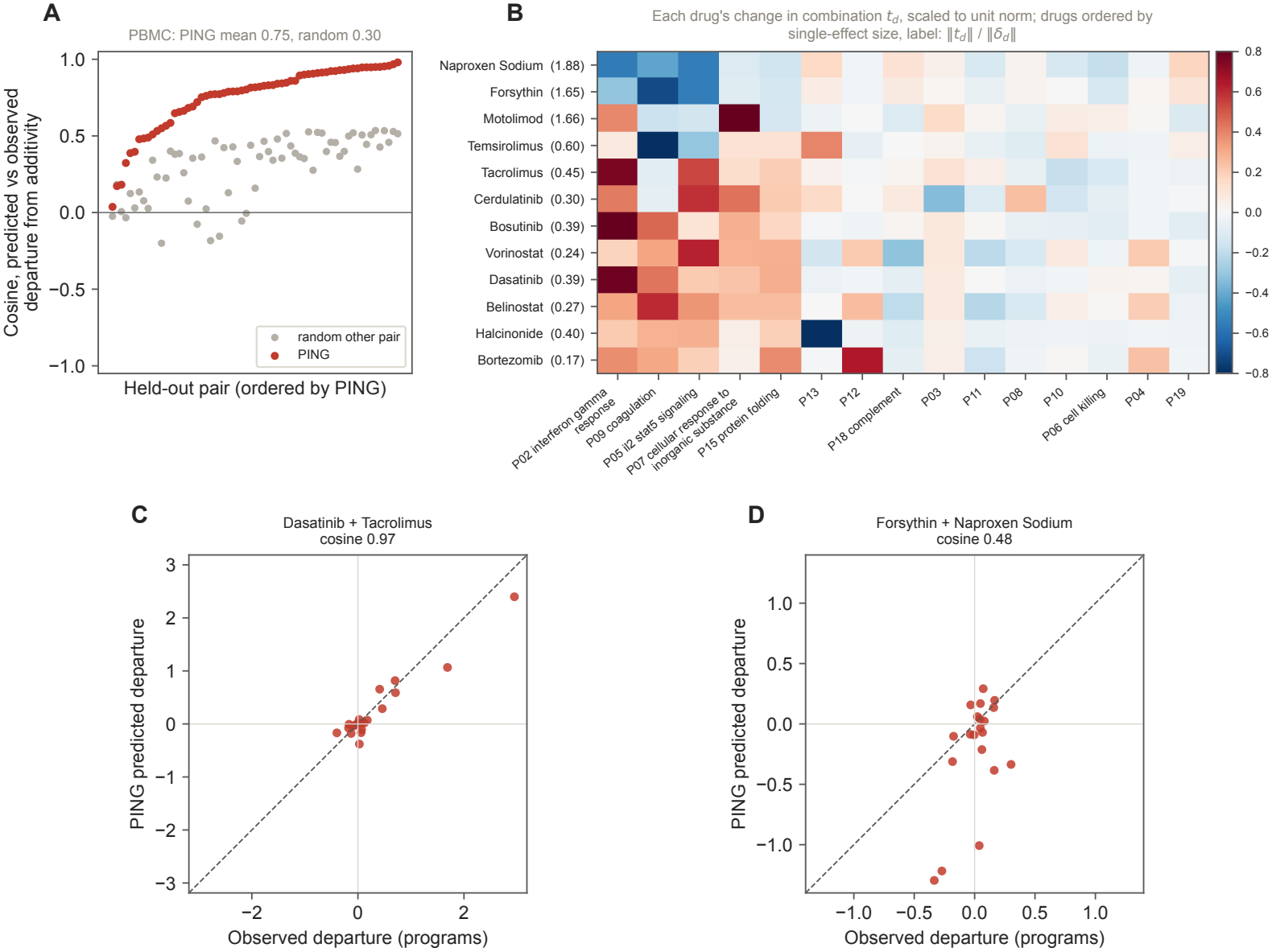
Interpretation of PING’s drug-pair model. **(A)** For each held-out pair, cosine between the predicted departure from additivity and the observed departure (observed minus additive), against the mean of the same statistic over every other pair’s prediction (the chance level). The same panel for every dataset is in Supplemental Figure S4. **(B)** Each drug’s change in combination, 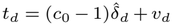, over the 15 programs with the largest changes (Hallmark/GO labels), each row scaled to unit norm to show where it points. Drugs are ordered by single-effect size and labelled with 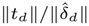. **(C, D)** Predicted versus observed departure for a saturating pair (Dasatinib–Tacrolimus) and a weak-drug pair (Forsythin–Naproxen sodium).

How completely a drug saturated followed how directly it acts on those programs. For Dasatinib, Bosutinib, Tacrolimus and Halcinonide the loss was almost exactly a scaled-down copy of the drug’s own effect (cosine −0.91 to −0.94 between the change and the single effect), and nearly so for Cerdulatinib (−0.78). These drugs did in combination what they did alone, only less of it. For the HDAC inhibitors and Temsirolimus the loss was oblique to the drug’s own effect (cosine −0.21 to −0.33). The part of their response that runs through the shared activation programs was given back, while the rest of what they did, which the other drugs did not touch, was kept. Across the eight drugs the loss amounted to 24– 60% of the single effect.

Bortezomib showed what a non-converging mechanism looks like. Its largest effect was a rise of the protein-folding (heat-shock) program, the expected response to proteasome inhibition, which no other drug on the panel produced. That program did not saturate, and in combination it was not reduced but raised by a further 11%. Bortezomib’s change in combination was small (17% of its effect) and pointed partly along its own effect (cosine 0.44). Only its secondary lowering of IL2–STAT5 signalling, the one thing it shared with the other drugs, was partly given back (14%).

The three weakly acting drugs, Forsythin, Naproxen sodium and Motolimod, had little effect of their own to lose. The model instead assigned them a change larger than their single effect (165–188% of it), so that in combination their contribution was largely set by what happened alongside the partner drug and not by what they did alone. These were also the pairs the model described least well, as the held-out test below shows.

These readings are predictions, and they held on pairs the model had not seen. With each pair held out in turn, the predicted departure from the additive sum agreed in direction with the observed one (mean cosine 0.75, median 0.82, against 0.30 when each observed departure was matched to other pairs’ predictions, permutation *p <* 0.0001; Figure 6A) and accounted for 62% of it. A single retention factor shared by all drugs accounted for 17%, and even the best rescaling of the additive sum fitted to each held-out pair itself accounted for 38%. Knowing which drugs are in a pair therefore says more about how it departs from additivity than knowing how large the departure is. The per-drug changes were also stable, barely moving when any one of a drug’s pairs was removed from the fit (median cosine 0.997). The limit of the saturation picture was the weak drugs. Across the 30 pairs that included one of them the held-out agreement was 0.66, against 0.84 for the other 35, and Forsythin–Naproxen sodium, which departed from additivity by more than its own observed size, was predicted only in part (cosine 0.48; Figure 6D).

### 2.3. Genetic Perturbation: Pairs from Known Singles and Some Doubles

This setting was the genetic analog of drug LOCO prediction (Section 2.1). Both constituent genes’ single-perturbation effects were already disclosed in training, along with some real double-gene conditions (36 of them for a representative seed), and only the specific held-out pairing’s outcome was withheld. CIPHER and scGen were included here alongside every other method. Unlike PING and GEARS, their per-gene calibration always draws on every available single-gene profile unconditionally, so this was the one stratum where their training regime matched everyone else’s.

Because both genes’ individual effects were known, PING used the same pair model as for drug pairs (Methods, *Pair prediction*), with a retention factor shared by all pairs and one correction per gene, fit on the 36–39 training doubles of each seed. On the K562 CRISPRa screen, direction was largely captured by addition alone. PING and the additive baseline attained mean cosine similarity 0.970 and 0.972, with Scouter close behind (0.949) and every other method well behind, the closest being scGen (0.855). The methods separated on magnitude, where PING attained the best RRMSE of any method (0.366), against 0.390 for Scouter and 0.533 for the additive baseline, which it beat in every seed. The typical retention was 0.95–0.98 across seeds. On this screen a double therefore kept on average nearly all of its two genes’ summed effects, and PING’s gain came from the per-gene corrections. GEARS attained cosine 0.633 (RRMSE 1.096). Its gene-space predictions were dominated by a largely condition-invariant component that falls on genes the program basis weights heavily, so this shift was carried into every program-space prediction and inflated its magnitude. scGen’s RRMSE was 0.696, and AttentionPert attained cosine 0.724 (RRMSE 0.717). CIPHER (PFlog) and CIPHER (logcp10k) attained cosine 0.618 and 0.541, respectively, SAMS-VAE 0.418, and scFoundation-GEARS 0.303. PING was also dramatically faster to fit than any of the deep-learning baselines here, taking about five seconds against Scouter’s ~45 minutes, AttentionPert’s ~2.7 hours, GEARS’s ~5 hours, and scFoundation-GEARS’s ~140 hours, each on a GPU (Figure 7B; Supplemental Figure S5; Supplemental Tables S4 and S7).

**Fig. 7.**
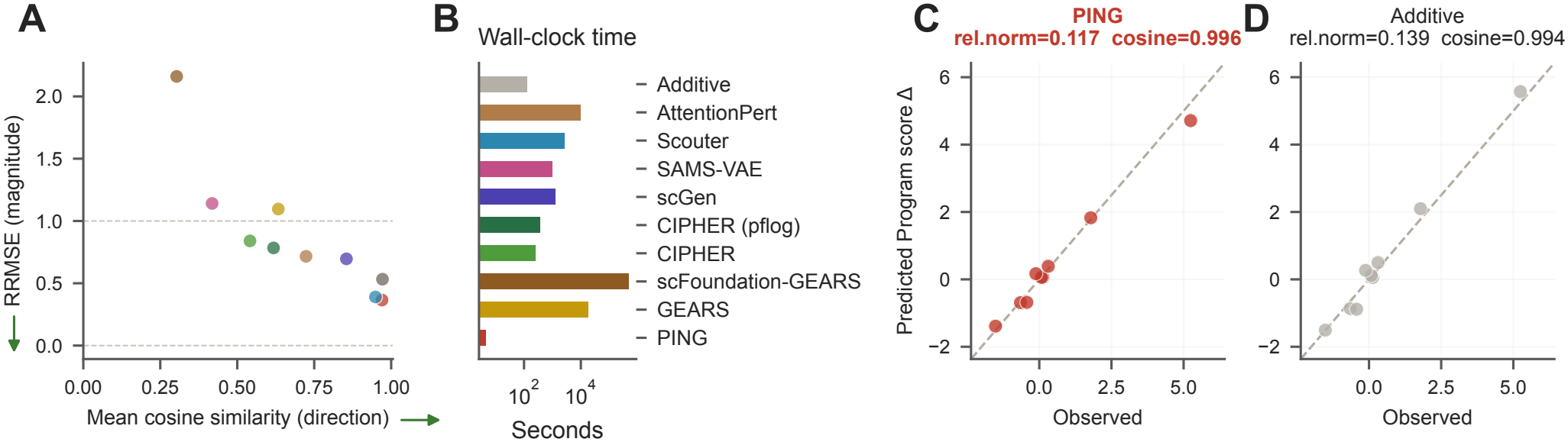
K562 CRISPRa screen, pairs of individually profiled genes, with both constituent genes’ single-gene effects seen in training and only the specific pairing held out. **(A)** Mean cosine similarity versus RRMSE across three seeds, per method, every method scored on the identical pairs (both genes have a training-split single-gene condition; Methods). **(B)** Wall-clock training time (log scale). The bar colours identify the methods in **(A). (C–D)** Predicted vs. observed program-score responses on a representative held-out pair, for PING and the additive baseline.

On the supplementary K562 CRISPRi screen (6–7 held-out pairs per seed), PING again attained the best RRMSE of any method (0.496, against 0.832 for the additive baseline), while the additive baseline kept the highest cosine (0.865, against 0.787 for PING). Scouter was the closest trained baseline on magnitude (cosine 0.729, RRMSE 0.592), GEARS had a similar cosine (0.743) but an RRMSE of 2.036, and the others were far behind on both metrics (Supplemental Figure S12).

### 2.4. Genetic: Activators of the Same Lineage Program Damp One Another

The same model, read the same way, told a related story for gene pairs. On the K562 CRISPRa screen (all 130 doubles whose two genes were each profiled alone), most pairs were close to additive, with a typical retention of 0.98. The departures were concentrated in a few strong activators. CEBPA, CEBPE, CEBPB and SPI1, transcription factors of the myeloid lineage, and IKZF3 each lost 9–39% of their own effect in combination, CEBPE the most, and lost it along the direction of that effect (cosine −0.71 to −1.00). Activating a second factor on top of one of these thus yielded less than the two activations separately, as expected when the factors drive overlapping targets. IRF1, seen in a single pair, was the one strong activator that kept slightly more than its own effect (by 13%).

Held out, these per-gene changes predicted the direction in which a pair departed from additivity (mean cosine 0.54, median 0.75, against 0.07 for other pairs’ predictions, permutation *p <* 0.0001) and accounted for 44% of the departure, against 21% for a single shared retention. Here the best per-pair rescaling accounted for 82%, so, unlike on the drug panel, much of what distinguished one gene pair from another was how strongly it was damped and not only which genes it contained. The per-gene changes were stable (median cosine 0.98 when one of a gene’s pairs was left out). On the K562 CRISPRi screen, whose doubles mostly share one gene (FDPS), a combination kept 73% of its summed single effects, and held-out departures were predicted modestly above chance (mean cosine 0.71 against 0.55, *p <* 0.0001, with 64% of the departure accounted for).

One further observation explains why a single shared covariance serves these screens. PING estimates the covariance among programs only from differences between cells within a condition. Yet on both genetic screens the programs that rose and fell together between cells were the ones that moved together across perturbations (correlation between the two structures 0.85 over the 36 program pairs for the 103 single-gene responses of the K562 CRISPRa screen, and 0.82 for the 41 of the K562 CRISPRi screen, permutation *p <* 0.0001 for both; Supplemental Table S16; Section M6). The agreement was not driven by one dominant axis. It remained with each structure’s leading direction removed (0.69 and 0.66, with *p <* 0.0001 and *p* = 0.001) and was no longer detected once two were removed (0.13 and 0.27), the two directions holding 46% and 45% of the cell-to-cell structure and 68% and 78% of the between-perturbation structure. Genetic perturbations therefore pushed K562 cells mainly along a few directions in which unperturbed cells already differ from one another. On the PBMC panel, whose 12 single drugs cannot determine the co-variation of 20 programs, no agreement was detected (0.03, *p* = 0.66).

## 3. New Perturbation Prediction

New-perturbation prediction was evaluated in three scenarios of increasing difficulty. Scenario A predicted a held-out perturbation’s single response, Scenario B predicted a pair in which one constituent was held out and its partner was known, and Scenario C predicted a pair in which both constituents were held out. Each scenario is presented first for drugs and then for genes. For PING the scenarios differed only in how many of a pair’s single effects had to be extrapolated. A held-out perturbation’s single effect was predicted by kernel ridge regression on the training perturbations’ effects, over molecular fingerprint similarity for drugs and Gene Ontology similarity for genes (Scenario A). A pair was then predicted by the same pair model fit for Section 2, on the training pairs whose two members were both profiled. A known partner contributed its measured single effect and its own correction, and a held-out perturbation contributed its extrapolated single effect and, never having appeared in a training pair, no correction (Scenarios B and C). In Scenario B one side of the prediction was therefore measured, and in Scenario C neither was.

### 3.1. Drug: New-Drug Prediction (Single Response)

PING used drug descriptors to predict responses for held-out drugs. Unlike the drug-pair benchmarks above, which combined two drugs whose individual responses PING had already estimated from data, new-drug prediction extrapolated a held-out drug’s response purely from its molecular structure. A kernel ridge regression was fit over Morgan fingerprint similarity between training drugs and their PING responses, then evaluated by predicting a chemically unseen drug’s response from its fingerprint similarity to the training set (Methods, *New-drug prediction*). This is the drug-side counterpart of PING’s genetic unseen-gene model (Section 3.2), with Morgan fingerprint similarity in place of the Gene Ontology kernel. No cells from the held-out drug informed the fit, making this a genuine structure-based extrapolation task, in contrast to the interpolation-style combination tasks above. On the full mixed PBMC drug-profiling panel, the leave-one-drug-out descriptor kernel ridge was evaluated on 633 held-out response targets, comprising 495 single-drug and 138 drug-pair targets. Each of the panel’s 69 drug-pair conditions was a target once for each of its two drugs, and the 69 conditions covered the 65 distinct pairs of the drug-pair panel, four of which were profiled as two conditions. The panel spanned 973,465 cells in 786 single-drug, 69 drug-pair, and 151 control conditions, and each fold withheld every condition involving one drug and trained on the other 494 drugs.

To compare PING against methods that cannot be retrained per drug, we also ran a fixed holdout of 56 drugs per seed, consisting of 50 drawn at random from the drugs profiled only alone plus 6 of the 12 pair-panel drugs (so that the pair scenarios below had held-out drugs to test). PING (descriptor kernel ridge), chemCPA, ARC/STATE, and biolord (Table 1) were all trained on the remaining 439 single drugs and evaluated on the same 56 held-out single drugs (Table 5; Figure 9). New-drug prediction on this panel was intrinsically hard and very sensitive to which drugs were held out, and single-seed mean cosine varied greatly across the three random holdouts. Averaged over seeds, PING attained the highest mean cosine (0.167), with biolord behind (0.135), ARC/STATE third (0.079), and chemCPA last (0.039), although every method’s cosine was small. PING attained the best RRMSE (0.875) by a wide margin and was the only method below 1.

**Table 4.** PING descriptor new-drug prediction on the full mixed PBMC panel (leave-one-drug-out). Permutation *p <* 0.0001 for both mean cosine and global *R*^2^ in every row (10,000 permutations).

| Group | Conditions | Mean cosine | RRMSE | Global *R*<sup>2</sup> |
|---|---|---|---|---|
| Overall | 633 | 0.304 | 0.711 | 0.416 |
| Singles | 495 | 0.168 | 0.877 | 0.196 |
| Pairs | 138 | 0.796 | 0.654 | 0.068 |

**Table 5.** PBMC new-drug fixed-holdout comparison (means across three random holdout seeds). All methods train on 439 single drugs and predict the same 56 held-out single drugs. Bold indicates the best value per column. Wall-clock is measured training time per seed.

| Method | Mean cosine | RRMSE | Wall-clock |
|---|---|---|---|
| PING | **0.167** | **0.875** | 22.7s |
| chemCPA | 0.039 | 2.339 | 13.5m |
| ARC/STATE | 0.079 | 2.240 | 11.7m |
| biolord | 0.135 | 1.972 | 2.0h |

Stratifying the held-out drugs by observed effect magnitude explained this aggregate pattern (Figure 8). PING attained the best cosine on strong-effect drugs (i.e. those with a large transcriptomic response, 0.231), ahead of biolord (0.176), ARC/STATE (0.119), and chemCPA (0.078), and the best RRMSE there (0.846, against 1.722–1.974 for the others). On weak- or near-null-effect drugs all methods degraded, over-extrapolating a response for drugs that barely perturb the transcriptome. Every method’s mean cosine stayed below 0.11 (PING 0.104, biolord 0.095, ARC/STATE 0.040, chemCPA 0.000), and RRMSE rose well above 1 for all of them (2.01 for PING and 8.5–12.6 for the others). PING’s lead in Table 5 therefore came from the strong-effect half, and on the weak-effect half no method was better than predicting zero.

**Fig. 8.**
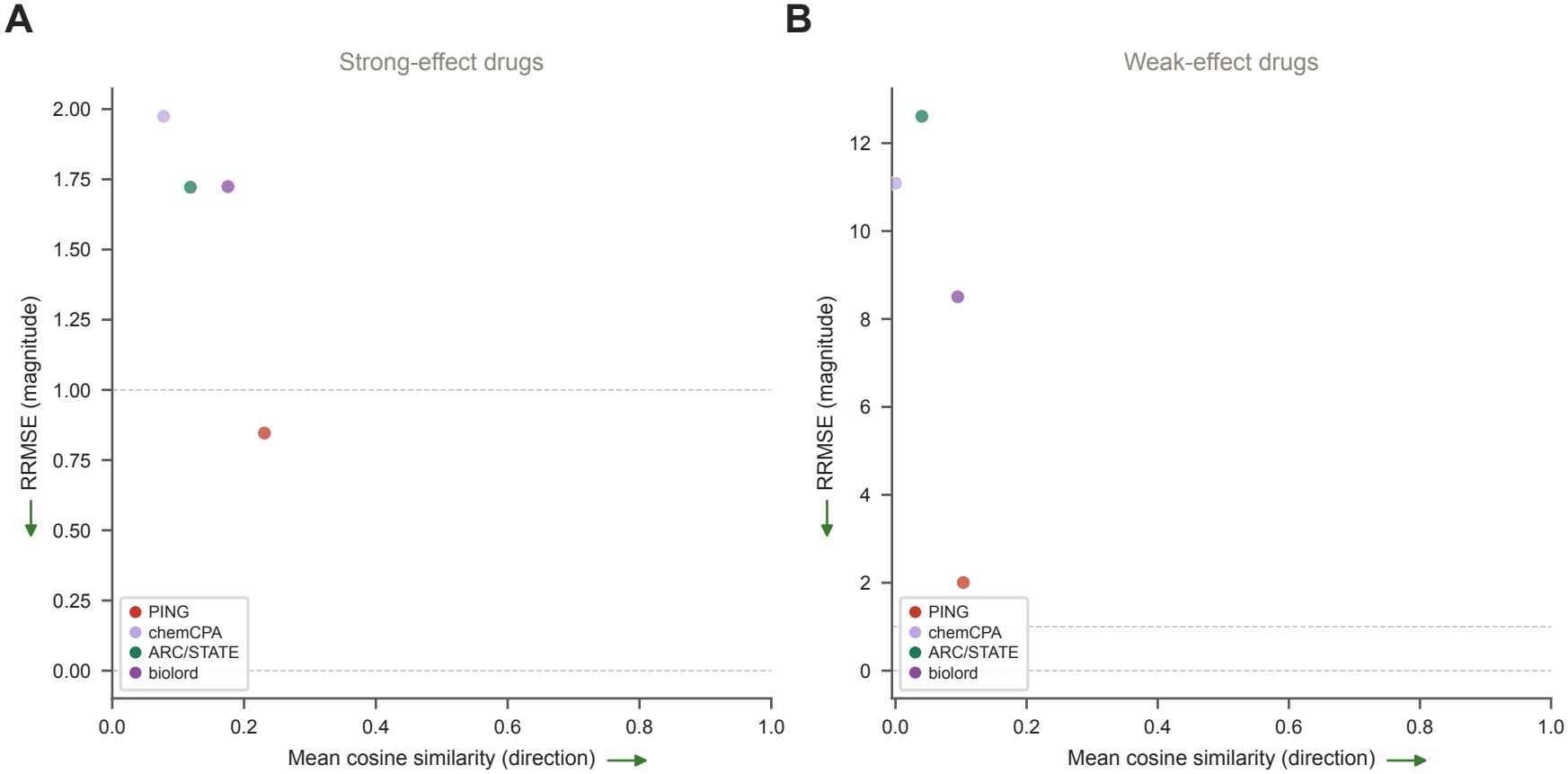
New-drug fixed holdout stratified by observed effect magnitude. Each method’s 56 held-out drugs are split at the median observed response norm into strong- and weak-effect halves (mean cosine similarity vs. RRMSE, three-seed means). **(A)** Strong-effect drugs. **(B)** Weak-effect drugs. PING leads on strong-effect drugs on both metrics, with biolord behind it and ARC/STATE and chemCPA weakest there. On weak-effect drugs every method’s mean cosine is near zero and every RRMSE is above 1 (2.0 for PING, 8.5–12.6 for the others). Individual strong- and weak-effect case studies are shown in Supplemental Figure S9.

**Fig. 9.**
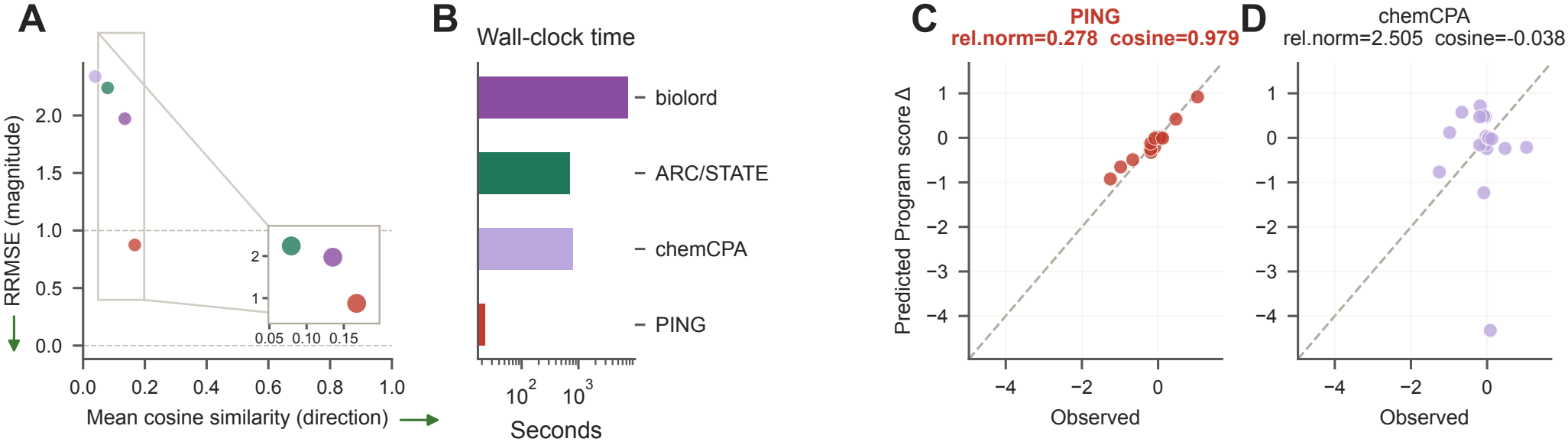
PBMC new-drug prediction benchmark (fingerprint kernel). Fixed 56-drug single-drug holdout on the full PBMC drug panel. All methods train on the remaining 439 single drugs and predict the same 56 held-out drugs. **(A)** Mean cosine similarity (direction accuracy, higher is better) versus RRMSE (magnitude accuracy, lower is better) for PING, chemCPA, ARC/STATE, and biolord, averaged over three random holdout seeds. **(B)** Wall-clock training time per seed (log scale). The bar colours identify the methods in **(A). (C–D)** Predicted vs. observed program-score responses on a representative held-out drug for PING **(C)** and chemCPA **(D)**. PING attains the highest aggregate cosine (0.167; Table 5) and by far the best RRMSE (0.875) at a fraction of the runtime. The strong-/weak-effect split (Figure 8) shows every method’s cosine is higher on drugs with a real transcriptomic effect than on weak ones, where no method is better than predicting zero. All benchmarked methods are shown in Supplemental Figure S8.

### 3.2. Genetic: Unseen-Gene Prediction (Single Response)

This setting was the genetic analog of new-drug prediction (Section 3.1, immediately above), predicting a single held-out gene’s perturbation effect with no perturbation data for that gene at all. A fraction of genes were held out of training entirely (26 of the K562 CRISPRa screen’s 103 perturbed genes in every seed, against 69 in training and 8 in validation), so that each such gene’s single-gene perturbation effect never appeared in training either. PING’s GO-similarity kernel (Methods, *Genetic perturbation prediction*) needs no perturbation data for a gene to predict its effect, only its GO neighbors, so it could be scored on these conditions directly, as the direct analog of the descriptor kernel used for new-drug prediction on the drug side. GEARS, scFoundation-GEARS, Scouter, and AttentionPert were scored on the same conditions under their own architectures. scFoundation-GEARS adds pretrained foundation-model gene embeddings to GEARS, Scouter replaces GO similarity with a large-language-model gene embedding, and AttentionPert replaces it with a learned attention mechanism over the same gene-gene graph GEARS uses. Because CIPHER, scGen, and SAMS-VAE must be calibrated from every available single-gene profile regardless of split, they hold true single-gene information and were thus excluded from this new gene perturbation testing.

Every method was scored on the identical held-out conditions in each seed (*n* = 25, 26, and 26 of the 26 held-out genes across the three seeds, as one gene in the first seed lacked an embedding in one of the methods). Across three seeds, PING attained the best mean cosine similarity (0.652) and the best RRMSE (0.864) of any method here, ahead of GEARS (cosine 0.486, RRMSE 1.475), Scouter (cosine 0.470, RRMSE 0.960) and AttentionPert (cosine 0.418, RRMSE 0.960). PING carries no (EB)/(Moment) qualifier in this section, because that distinction only concerns how a summed double-gene prediction’s magnitude is corrected (Methods) and does not arise for a single gene. scFoundation-GEARS attained the weakest cosine of the five (0.231, RRMSE 2.575). We then split the held-out genes once, at the median observed-response norm, into strong- and weak-effect halves shared by every method (Figure 11). Every method was more accurate on strong-effect genes than on weak-effect ones by cosine similarity (PING 0.709 vs. 0.594; GEARS 0.572 vs. 0.398; AttentionPert 0.501 vs. 0.333; Scouter 0.546 vs. 0.393; scFoundation-GEARS 0.312 vs. 0.147), and every other method was also more accurate on strong-effect genes by RRMSE (AttentionPert 0.875 vs. 1.238; Scouter 0.863 vs. 1.504; scFoundation-GEARS 1.981 vs. 4.167; GEARS 1.196 vs. 2.832). PING’s RRMSE was nearly the same in both halves (0.855 and 0.893). PING degraded least, and it was the only method whose weak-effect RRMSE stayed below 1. Every method’s own case study is shown in Supplemental Figure S7. On the supplementary K562 CRISPRi screen (11 held-out genes per seed), Scouter was the most accurate method on both metrics (cosine 0.543, RRMSE 0.822), ahead of PING on magnitude (RRMSE 0.928, cosine 0.308) and of GEARS on direction (cosine 0.430, RRMSE 1.056). No method was viable (Supplemental Figure S13).

**Fig. 10.**
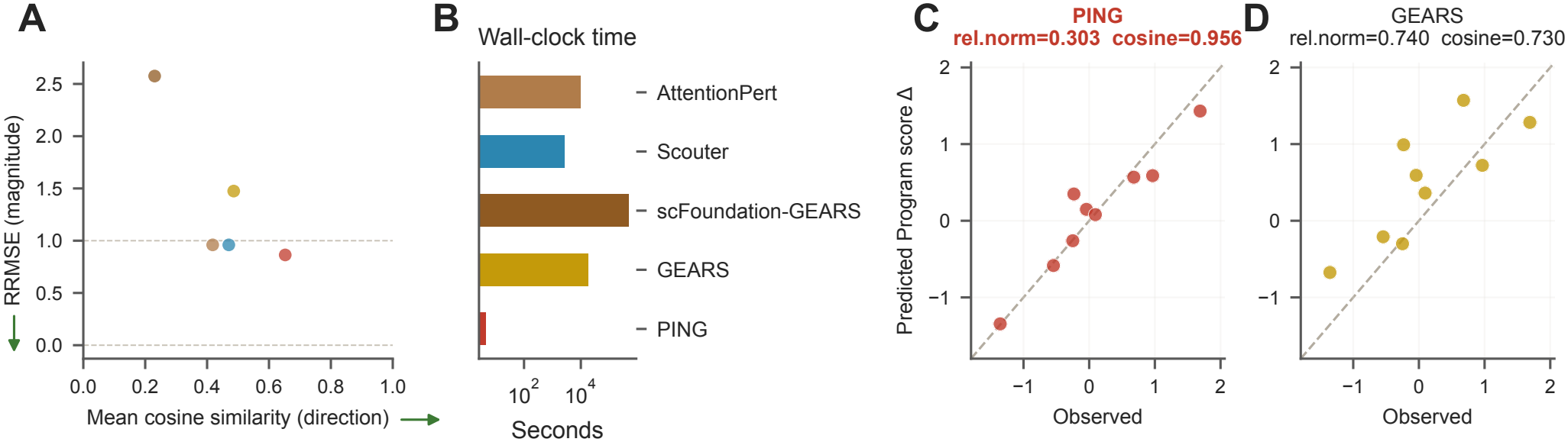
K562 CRISPRa screen unseen-gene prediction, the genetic analog of new-drug prediction. **(A)** Mean cosine similarity versus RRMSE across three seeds, per method. **(B)** Wall-clock training time (log scale). The bar colours identify the methods in **(A). (C–D)** Predicted vs. observed program-score responses on a held-out gene never seen in any perturbation during training, for PING and GEARS, annotated with relative residual norm and cosine. Every method’s case study is shown in Supplemental Figure S7.

**Fig. 11.**
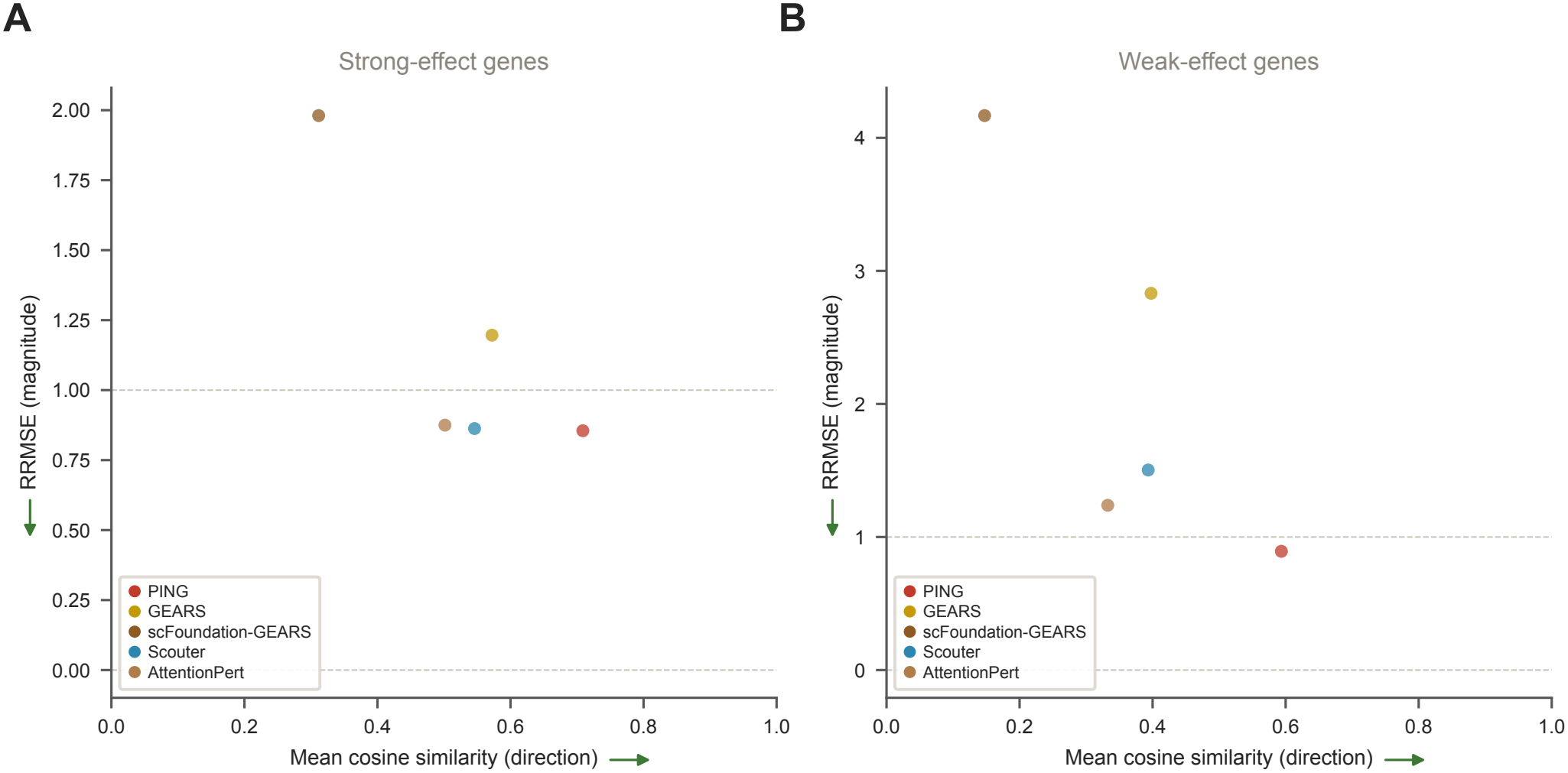
K562 CRISPRa screen unseen-gene prediction, stratified by held-out gene effect size. Mean cosine similarity vs. RRMSE (three-seed means) for PING, GEARS, scFoundation-GEARS, Scouter, and AttentionPert, splitting the held-out genes at the median observed-response norm into **(A)** a strong-effect half and **(B)** a weak-effect half.

### 3.3. Drug: New-Drug Combination (Single Unknown)

The new-drug task above (Section 3.1) predicted a held-out drug’s own effect in isolation. Here the held-out drug was instead combined with a known partner, extending the fixed holdout to the pair panel. Six of the twelve panel drugs were themselves held out, so any pair containing one of them and one of the six panel drugs left in training fell into this case (38, 38, and 37 pair conditions across the three seeds, as a few pairs were profiled as two conditions). PING fit its pair model on the 15–16 pair conditions whose two drugs were both in training (Methods) and predicted each held-out pair from the partner’s measured response and correction and the held-out drug’s descriptor-kernel-extrapolated response. chemCPA, ARC/STATE, and biolord were retrained under the same held-out drug set and scored on the same pairs. Across three seeds, PING attained both the highest mean cosine (0.832) and the lowest RRMSE (0.479), ahead of biolord (0.706, RRMSE 0.679), chemCPA (0.570, 0.760), and ARC/STATE (0.555, 1.016) (Figure 12), and it was the only method to clear both viability thresholds. Anchoring one side of the pair on a real, non-extrapolated response made this case much easier than the single-response task above, and every method’s mean cosine rose well above its Table 5 value. For PING the anchor also brought in the partner’s correction, learned from that drug’s own training pairs, and the shared retention (typical retention 0.68–0.90 across seeds).

**Fig. 12.**
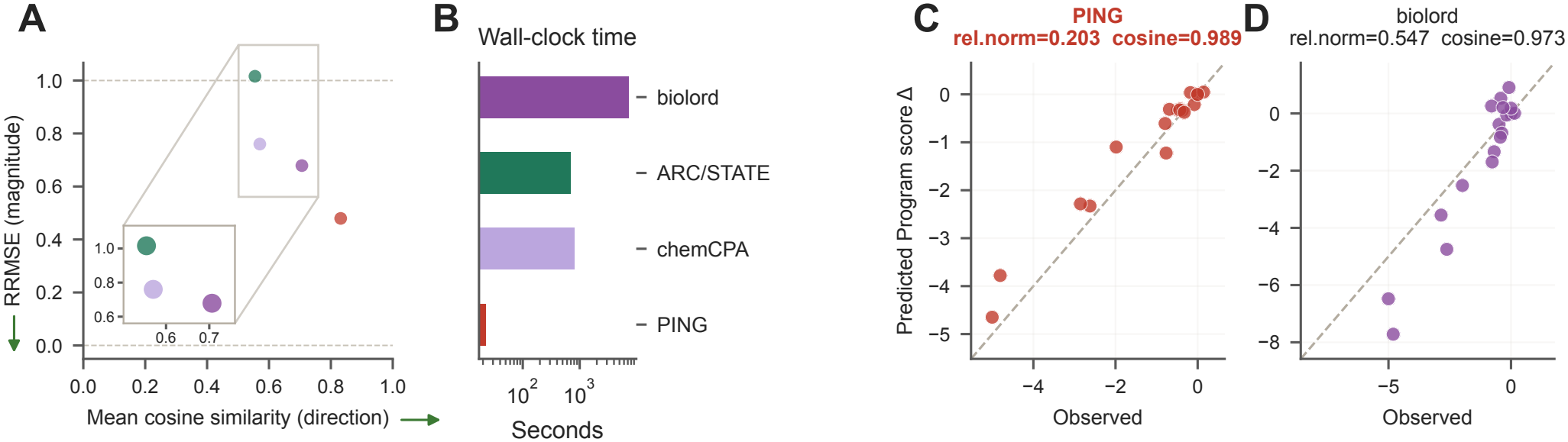
PBMC new-drug pair prediction, held-out drug with a known partner (Scenario B). **(A)** Mean cosine similarity versus RRMSE for PING, chemCPA, ARC/STATE, and biolord (three seeds each). **(B)** Wall-clock training time (log scale). The bar colours identify the methods in **(A). (C–D)** Predicted vs. observed program-score responses on a representative held-out pair, for PING and biolord.

### 3.4. Genetic: Unseen-Gene Combination (Single Unknown)

This setting was the genetic analog of new-drug combination prediction with one known partner (Section 3.3). It paired a gene that had been paired with some other gene during training with a gene held out of pairing entirely, thus combining a truly novel gene (scored the same way as in Section 3.2) with a known one. PING predicted these pairs with the pair model fit on the training doubles, from the known gene’s measured single effect and correction and the novel gene’s GO-extrapolated single effect (Methods). Because the held-out gene’s single-gene information was missing from training, CIPHER, scGen, and SAMS-VAE were again structurally incompatible with this task and were excluded from this comparison too, leaving PING, scFoundation-GEARS, GEARS, Scouter, and AttentionPert.

Every method was scored on the identical held-out pairs in each seed (*n* = 44, 52, and 49 across the three seeds). PING attained the best mean cosine similarity (0.825) and RRMSE (0.635) of the five methods and reached the direction threshold, though not the magnitude one. Scouter attained mean cosine 0.740 (RRMSE 0.747), AttentionPert 0.618 (RRMSE 0.821), and GEARS 0.575 (RRMSE 1.270), while scFoundation-GEARS attained the weakest cosine of the five (0.315, RRMSE 1.959) (Figure 13). On the supplementary K562 CRISPRi screen, GEARS attained the highest cosine (0.692, against PING’s 0.659, with an RRMSE of 2.624) and Scouter the best RRMSE (0.924, against PING’s 0.993), both barely better than the zero baseline on magnitude (Supplemental Figure S15).

**Fig. 13.**
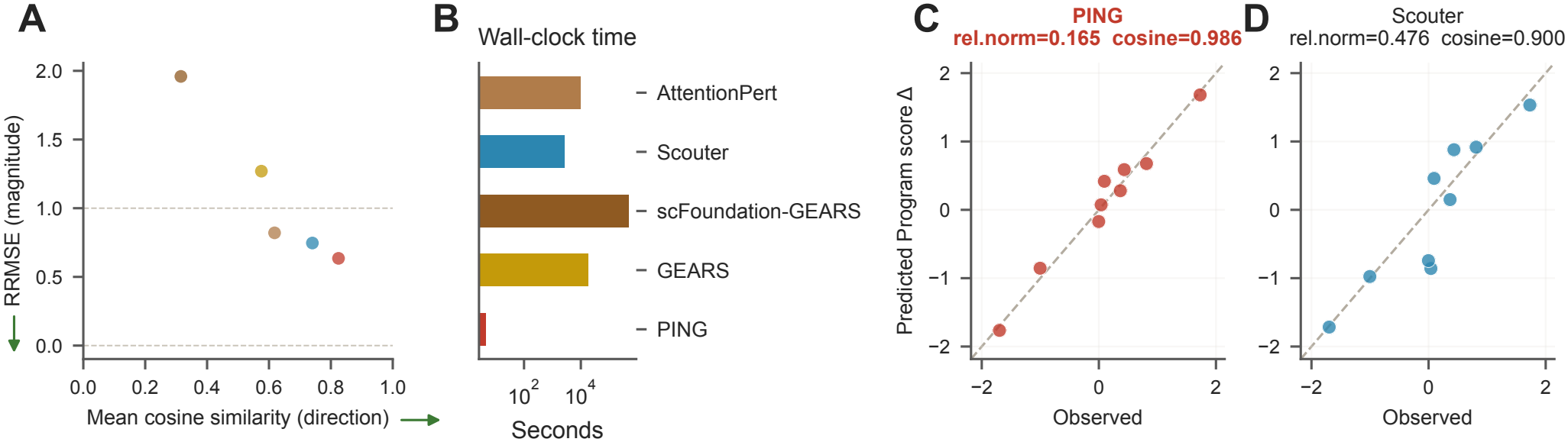
K562 CRISPRa screen double-perturbation prediction, held-out gene with a known partner (Scenario B). **(A)** Mean cosine similarity versus RRMSE across three seeds, per method. **(B)** Wall-clock training time (log scale). The bar colours identify the methods in **(A). (C–D)** Predicted vs. observed program-score responses on a representative held-out pair, for PING and Scouter. CIPHER, scGen, and SAMS-VAE are excluded, as none of the three’s single-gene calibration respects the held-out-gene split (Methods).

### 3.5. Drug: New-Drug Combination (Both Unknown)

This was the hardest of the three new-drug settings, in which both drugs in the pair were among the six held-out panel drugs (15, 16, and 16 pair conditions across the three seeds). PING’s prediction was then the shared retention factor times the sum of two independently descriptor-extrapolated single-drug responses. Neither side was anchored by a real response, and neither drug had a correction of its own.

Here PING attained the highest mean cosine (0.509), ahead of chemCPA (0.468), ARC/STATE (0.431), and biolord (0.402), and, narrowly, the best RRMSE (0.868), ahead of biolord (0.871) and chemCPA (0.876), with ARC/STATE at 0.992 (Figure 14). No method was viable. Compounding two independently extrapolated single-drug errors, rather than anchoring one side on a real response as in Section 3.3, removed the information that made the single-unknown case tractable. What remained for PING was the direction of the two extrapolated effects and the retention factor learned from the training pairs.

**Fig. 14.**
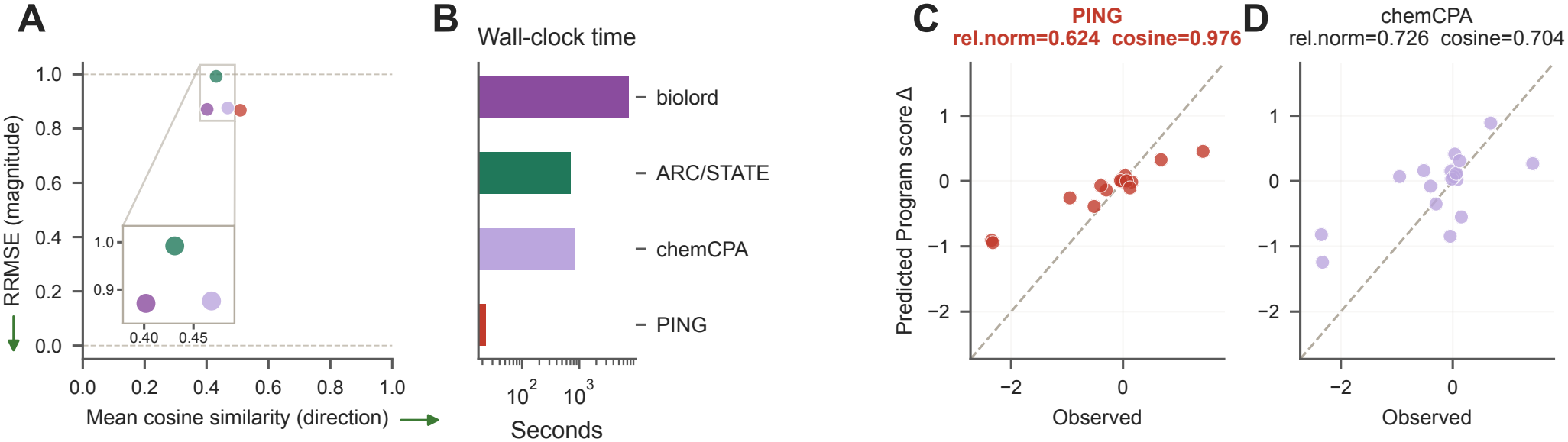
PBMC new-drug pair prediction, both drugs held out (Scenario C). **(A)** Mean cosine similarity versus RRMSE for PING, chemCPA, ARC/STATE, and biolord (three seeds each). **(B)** Wall-clock training time (log scale). The bar colours identify the methods in **(A). (C–D)** Predicted vs. observed program-score responses on a representative held-out pair, for PING and chemCPA.

### 3.5. Genetic: Unseen-Gene Combination (Both Unknown)

This setting was the genetic analog of new-drug combination prediction with both drugs unknown (Section 3.5), and the hardest of the three scenarios. It paired two genes that were each held entirely out of training, so neither constituent gene’s perturbation effect nor any pairing information was available. PING’s prediction rested on the two genes’ GO-extrapolated single effects and the retention factor learned from the training doubles. As in Section 3.4, CIPHER, scGen, and SAMS-VAE were excluded from this comparison, leaving PING, GEARS, scFoundation-GEARS, Scouter, and AttentionPert.

Every method was scored on the identical held-out pairs in each seed (*n* = 8, 12, and 6 across the three seeds). PING attained the best mean cosine similarity (0.692) and RRMSE (0.796). Scouter attained mean cosine 0.621 (RRMSE 0.904), AttentionPert 0.571 (RRMSE 0.844), and GEARS 0.569 (RRMSE 1.294), while scFoundation-GEARS attained the weakest cosine of the five (0.281, RRMSE 1.868) (Figure 15).

**Fig. 15.**
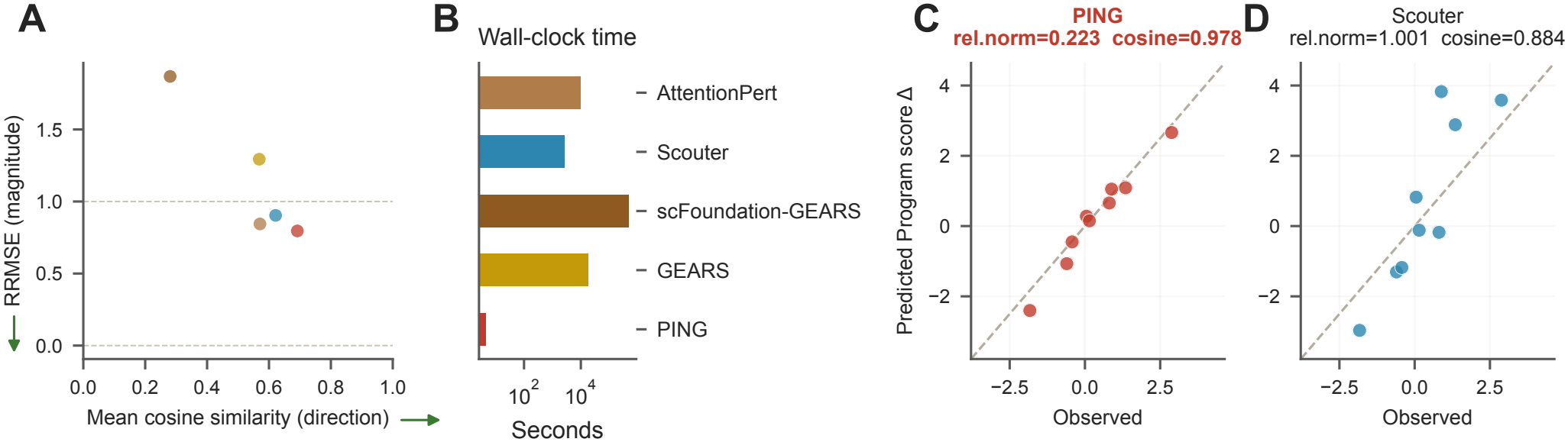
K562 CRISPRa screen double-perturbation prediction, both genes held out (Scenario C). **(A)** Mean cosine similarity versus RRMSE across three seeds, per method. **(B)** Wall-clock training time (log scale). The bar colours identify the methods in **(A). (C–D)** Predicted vs. observed program-score responses on a representative held-out pair, for PING and Scouter. CIPHER, scGen, and SAMS-VAE are excluded, as none of the three’s single-gene calibration respects the held-out-gene split (Methods).

The supplementary K562 CRISPRi screen had no held-out pairs of this kind at the seeds used (Methods), so this case arose only in the K562 CRISPRa screen.

## Discussion

### Conclusions

PING is a pooled Gaussian framework for single-cell perturbation data that predicts unmeasured conditions from two components shared by drugs and genes: each perturbation’s single effect, measured or extrapolated from similar perturbations, and one pair model, in which a combination keeps a fraction of its summed single effects and each perturbation adds its own correction. We evaluated it on three tasks in both regimes: predicting combinations from single profiles alone, from single profiles and some combinations, and for perturbations never profiled on their own.

Beyond asking which method wins a given comparison, we also ask a more practical question: is the winning prediction actually good enough to act on, or merely the least-wrong guess among weak options? As defined in Results, we treat a prediction as *viable* when it clears two thresholds together: mean cosine similarity *>* 0.75 (the predicted response points genuinely toward the true one, not just weakly correlated with it) and RRMSE *<* 0.5 (the predicted magnitude is within roughly half the true response’s norm). Both metrics are scale-invariant and comparable across representations (Methods).

#### Prediction from singles alone

A purely additive prediction of summing two perturbations’ individually-measured effects is the floor every method here is expected to beat. In the full drug-pair prediction benchmark (65 held-out double-perturbation conditions), PING (EB) has the best mean cosine (0.864, with PING’s moment-scaled variant and the additive baseline at 0.857), and the moment-scaled variant has the best RRMSE (0.494, ahead of PING (EB)’s 0.507) and is the only method to clear both thresholds, narrowly. PING (EB), the additive baseline, scGen, biolord, CellOT, and scVIDR also clear the cosine threshold but not the magnitude one: on this panel a pair’s observed response departs from the sum of its single effects by 53% of its own size on average, and a correction learned from the singles alone recovers only part of that departure. CPA, PerturbNet, chemCPA, and CellFlow clear neither (cosine 0.519–0.730, RRMSE 0.703– 0.928). On the K562 CRISPRa screen all-pairs setting, additivity is nearly the whole story: both PING variants and the additive floor share a cosine of ≈0.96, and all three are viable, with moment scaling giving the best magnitude (RRMSE 0.408, against 0.436 for PING (EB) and 0.439 for the additive baseline). The real contrast is with the trained models: GEARS (cosine 0.669, RRMSE 0.826), scGen (cosine 0.862, RRMSE 0.570), and both CIPHER variants fall short of this parameter-free floor. The supplementary K562 CRISPRi screen agrees: the two PING variants and the additive baseline are the most accurate methods (cosine 0.860– 0.862, RRMSE 0.752–0.805) although no method is viable there.

#### Prediction from singles and some pairs

On the PBMC drug panel, PING attains the best cosine and the best RRMSE (0.927, 0.311), and PING and biolord (0.913, 0.446) are viable; PerturbNet (0.872, 0.512) and the additive sum (0.857, 0.551) miss magnitude, and CellFlow misses both (0.643, 0.758). On the PBMC dosage grids the additive floor is not viable (mean cosine 0.776, RRMSE 0.869, across 55 combination-dosage conditions); PING’s pair model clears both thresholds (cosine 0.954, RRMSE 0.283), and D-SPIN’s per-program interaction model is slightly more accurate when nearly the whole grid is available for training (cosine 0.959, RRMSE 0.257), but costs about 90 times as much to fit and is less accurate than PING when few combinations are known. On the K562 CRISPRa screen direction is solved by addition alone (cosine 0.972 for the additive baseline, 0.970 for PING), and PING and Scouter are the only methods to clear both thresholds (RRMSE 0.366 and 0.390, against 0.533 for the additive baseline). No other trained baseline is viable here (cosine 0.30–0.86, RRMSE 0.70–2.16), GEARS included (cosine 0.633, RRMSE 1.096). Once every constituent perturbation’s effect is disclosed, one pair model is the most accurate predictor of the joint effect’s magnitude on the pair benchmarks of all three datasets (PBMC: RRMSE 0.311; K562 CRISPRa: 0.366; K562 CRISPRi: 0.496), with the best direction on the PBMC panel; on the PBMC dosage grids D-SPIN is slightly ahead overall. On the K562 CRISPRi screen (6–7 held-out pairs per seed) PING clears the magnitude threshold only narrowly.

#### New perturbation prediction

On the harder, genuinely novel-gene double-perturbation and unseen-single-gene conditions (Sections 3.2–3.6), PING is the most accurate method on both metrics in all three strata of the K562 CRISPRa screen, but is viable in none: it reaches the direction threshold only on the known-partner stratum (cosine 0.825; 0.692 both-unknown, 0.652 unseen-single) and misses magnitude throughout (RRMSE 0.635, 0.796, 0.864). Scouter has the next-best RRMSE with a known partner (0.747), AttentionPert with both genes unknown (0.844), and the two tie on unseen single genes (0.960); neither they nor GEARS (cosine 0.575, 0.569, 0.486) and scFoundation-GEARS clear either threshold in any stratum. The smaller K562 CRISPRi screen orders the methods differently: on unseen single genes Scouter is the most accurate (cosine 0.543, RRMSE 0.822, against PING’s 0.308 and 0.928), and with a known partner GEARS has the best cosine (0.692, against PING’s 0.659) and Scouter the best RRMSE (0.924). PING also runs substantially faster than every deep model. On the drug side, the fixed 56-drug PBMC holdout is the most comprehensively non-viable result in the paper: aggregate cosine is close and noisy across all four tested methods, and every one fails both thresholds (PING’s cosine 0.167 and RRMSE 0.875 are the best of the four on both metrics, still far from viable; RRMSE ranges up to chemCPA’s 2.339): extrapolating an isolated drug’s effect from chemical structure alone is beyond every method tested. A real, non-extrapolated partner anchoring one side of the prediction (Sections 3.3–3.5) raises every method’s accuracy on the PBMC panel and makes PING, alone, viable (cosine 0.832, RRMSE 0.479), ahead of biolord (cosine 0.706, RRMSE 0.679) and chemCPA (cosine 0.570, RRMSE 0.760). With no examples of either perturbation at all, no method is viable in any setting tested here: on the K562 CRISPRa screen’s both-unknown stratum PING comes closest (cosine 0.692, RRMSE 0.796), and on the PBMC panel PING has the best cosine (0.509) and, narrowly, the best RRMSE (0.868, against biolord’s 0.871). Across all of these settings the pair model is the same one fit for the known-perturbation tasks; a held-out perturbation differs only in entering it with an extrapolated single effect and no correction of its own.

Taken together, PING is consistently among the best-performing methods on every task of the two primary datasets while also being dramatically cheaper to run than any deep-learning method it is compared against. On the K562 CRISPRa screen, prediction from already-disclosed single-perturbation effects is viable, with PING among the methods that achieve it; on the PBMC panel, whose drug pairs depart strongly from additivity, only PING’s moment-scaled variant achieves it. Once some pairs are also observed, or one member of a pair is known, PING’s pair model, the same for drugs and genes, is the most accurate method in magnitude on both primary datasets’ pair benchmarks, and close to D-SPIN on the PBMC dosage grids, ahead on one and behind on the other. Prediction of a genuinely novel, uncalibrated perturbation is markedly harder for every method tested, PING included: no method’s mean prediction clears both thresholds on a single new perturbation or on a pair of two, and only with a profiled partner anchoring the pair does any method become viable. PING is the most accurate method on every unseen-gene stratum of the K562 CRISPRa screen and on the PBMC single-drug holdout, though not on the supplementary K562 CRISPRi screen’s unseen single genes, where Scouter leads. Throughout the harder settings, the most common pattern is that current methods can usefully say *which way* an unseen perturbation’s effect points, but not yet *how large* it will be.

#### Interpretation

Because PING’s parameters belong to individual perturbations and are expressed in annotated gene programs, its fits can be read as well as scored. The per-perturbation changes describe how each drug or gene behaves in combination: eight of the nine strongly acting PBMC drugs lose 24–60% of their own effect, restoring part of the interferon-gamma response, IL2–STAT5 signalling and other programs that all nine lower, while the proteasome inhibitor Bortezomib’s heat-shock response is not reduced in combination; on the K562 CRISPRa screen the strongest activators with several pairs (CEBPA, CEBPE, CEBPB, SPI1 and IKZF3) are damped along their own effect by 9–39%. These readings are testable rather than only descriptive. The corrections barely change when any one of a perturbation’s pairs is left out, and they predict the direction in which held-out pairs depart from additivity well above chance. They also remove more of each departure than the shared retention factor alone, and on the PBMC panel more than even an oracle rescaling fitted to each held-out pair (62% of the squared departure from additivity against 38%). The precision matrix is the metric in which the pair model is fit, and its structure is supported independently of that role: on both genetic screens the covariance among programs estimated from cell-to-cell variation matches the co-variation of the programs across perturbation responses (correlation 0.85 and 0.82), an agreement carried by two shared directions, so perturbations move cells mainly along directions in which they already vary. This interpretation comes from the same fit that produces the predictions, at no additional cost and without a separate attribution step.

#### Computational cost

Beyond accuracy, PING is also substantially cheaper to run than every deep-learning baseline benchmarked here, by factors from about 25 to over 100,000 in wall-clock training time (panel B of each benchmark figure). On the K562 CRISPRa screen’s known-singles pairs, a full PING fit takes about 5 seconds, against Scouter’s ~45 minutes, AttentionPert’s ~2.7 hours, GEARS’s ~5 hours, and scFoundation-GEARS’s ~140 hours, each on a GPU (Figure 7). On the PBMC drug panel’s full 65-fold LOCO sweep, PING completes in about 26 seconds, against CellFlow’s ~2.1 hours, biolord’s ~3.2 hours, and PerturbNet’s ~8.0 hours, each on a GPU (Figure 4). This follows directly from the underlying architecture: PING is a closed-form or lightly tuned linear-Gaussian fit (ridge regression, graphical lasso, a pair model with four hyperparameters chosen by exact leave-one-out error), not an iteratively-trained neural network, so its cost scales with a handful of matrix operations rather than epochs of gradient descent; a real practical advantage on top of PING’s accuracy standing on any given task. These times cover the prediction step only; PING’s one-off preprocessing steps, run once per dataset, add between 2 and 14 minutes, depending on the dataset (Methods, *Wall-clock time*) and do not change either comparison above.

### Limitations and Next Steps

Several of the hardest strata in this benchmark are small. The both-unknown unseen-gene stratum has very few held-out pairs per seed in the K562 CRISPRa screen (6–12), so even PING’s clear lead there (cosine 0.692 against Scouter’s 0.621) rests on few pairs; and the supplementary K562 CRISPRi screen, whose prediction tasks hold 6 to 19 held-out conditions per seed, is too small to rank methods reliably, which is why it is reported in the Supplement. A dataset with more genuinely novel perturbations, single and double, would let these comparisons be made with confidence, and would also be large enough to extend them to methods like CIPHER and scGen under a matched-information protocol (e.g. recalibrating them only on the training split rather than every available single-perturbation profile).

PING’s pair model represents a pair’s departure from additivity through one retention factor and one correction per perturbation, so it describes saturation along programs the two perturbations share but has no term for an effect specific to one combination. Such effects occur on the PBMC panel for pairs of weakly acting drugs, whose departures from additivity PING predicts less well than those of strongly acting drugs (held-out departure cosine 0.66 against 0.84), and for genetic pairs much of the departure is a pair-specific change of magnitude that the per-gene terms explain only in part. A per-drug term also cannot represent saturation between two drugs that share a target without spreading it over both drugs’ other pairs. How strongly a weak pair’s departure counts in the fit is set by *ρ*, which is estimated with the other hyperparameters in each fit (Methods). For a pair of two perturbations never profiled on their own, the model has no corrections to apply and rests on the two extrapolated single effects.

PING has also been evaluated only on single and pairwise perturbations, because none of the three datasets profiles combinations of three or more agents. Nothing in the model is specific to pairs: a triple would be predicted as a retained fraction of its three summed single effects plus the three perturbations’ own corrections. What cannot be assessed without such data is whether a retention factor and corrections learned from pairs carry over to higher-order combinations, or whether saturation compounds as more perturbations are combined, so that both would have to be re-estimated at each order. Higher-order combinatorial screens would let this be tested directly.

A further limitation concerns cellular context. Every dataset analyzed here profiles either a single cell line or, for the PBMC drug panel, one fixed mixture of cell types, and cell type enters PING at most as a covariate for matching control cells, never as an axis along which responses are predicted. PING’s predictions are therefore made within one cellular context, and it cannot transfer a perturbation’s response from a cell line, cell type or activation state in which it was measured to one in which it was not, a problem increasingly posed by screens that profile many perturbations across many contexts. A natural extension is a context-aware term that learns how a change of context alters perturbation responses, so that the model could account for cellular context as part of prediction.

PING’s dosage model (Section 2.1) has two open limitations. First, its corrections are additive in the two drugs: a dose’s correction is the same whichever dose of the partner drug it is combined with, so an interaction confined to particular dose pairs is not represented. On these two grids the per-dose corrections are ahead of D-SPIN’s per-program interaction term on one grid and behind it on the other when nearly every combination is available for training, and are more accurate in magnitude at every training-set size from one to ten combinations. Second, the dose kernel assumes that a drug’s corrections vary smoothly in log dose, with one length scale per grid chosen by cross-validation; whether this holds beyond the two dose grids tested here remains to be established.

PING also models each condition as a static snapshot of total mRNA abundance, so it carries no information about how a response unfolds over time. Separating spliced from unspliced transcripts, as RNA-velocity methods do, would add exactly that: the unspliced fraction indicates which programs are still being induced or repressed at the time of measurement. Fitting the same pooled Gaussian model to spliced and unspliced program scores jointly could help distinguish a perturbation’s primary effects from slower secondary ones, and would aid interpretation of responses that the current model can only report as a single endpoint.

## Methods

### M1. Inputs and Outputs

PING takes a cell-by-feature expression matrix, per-cell condition labels, the control conditions, and optional covariates (batch, cell type, dose); drug descriptors and a gene-similarity graph are needed only for predicting unseen perturbations. Gene programs are discovered internally or supplied as precomputed scores. Its outputs are per-condition means, control-relative responses with their empirical-Bayes shrinkage weights and posterior uncertainties, the precision matrix among the programs, and, for prediction, predicted responses with the metrics of Section M10. PING is distributed as a Python package (command-line tools `ping-fit`, `ping-predict` and `ping-annotate`); every result in this paper, PING’s and every baseline’s, is a step of the package’s reproduction workflow (`scripts/reproduce_results.py`), which records each step’s command, environment and timing.

### M2. Pooled Gaussian Condition Model

Let *x*_*l*_ ∈ ℝ^*p*^ be the program scores of cell *l, c*(*l*) its condition and *b*(*l*) its batch. PING models

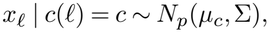

condition-specific means with one shared within-condition covariance, so a perturbation changes the cell population only through its mean. With *I*_*c*_ the *n*_*c*_ cells of condition *c, N* cells and *C* conditions in total, the estimates are

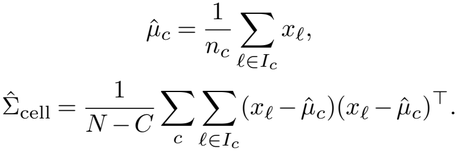

Program scores are used unstandardized, except where an analysis starts from a pooled Gaussian fit of a whole panel, which works in globally standardized coordinates (each program scaled to unit variance over the panel’s cells): the dosage benchmark and the PBMC leave-one-drug-out descriptor analysis.

### M3. Control-Relative Responses

Each non-control condition is compared with the control cells of its batch (the batch holding most of its cells), or with all controls when there are no batches or its batch holds no control cells:

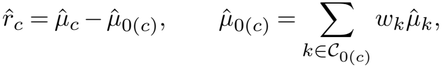

where 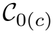 are the control conditions with cells in that batch, 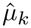 is the mean of control condition *k* over its *n*_*k*_ cells there, and the *w*_*k*_ are equal weights. This is the response `ping-fit` reports and the one used for the dosage grids; the drug-pair, new-drug and genetic benchmarks use the expected matched response of Section M9, both as ground truth and as PING’s input.

### M4. Sampling Variance and Empirical-Bayes Shrinkage

With 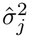 the *j*-th diagonal entry of 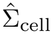 (pooled over the perturbed conditions only in the drug benchmarks), a response’s sampling variance is

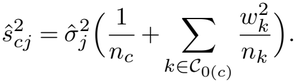

PING shrinks each response with a normal–normal model, 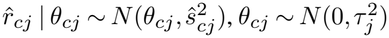, whose prior variance is estimated per feature by moments, 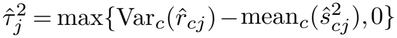, 0} over non-control conditions. In the prediction benchmarks the conditions are the single perturbations available for training (the single drugs of a panel; the train-split single-gene conditions of a genetic screen), whose effects are the ones shrunk. The posterior mean and variance are

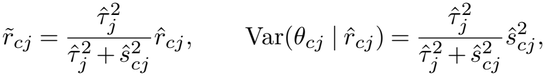

and the shrinkage weights are reported per condition and feature. Where a response is taken against matched control cells rather than control conditions (Section M9), the control term of 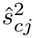 is the variance of that reference instead: with *n*_*s*_ of the condition’s cells in batch-by-cell-type stratum *s* and *m*_*s*_ controls matched to it, ∑ _*s*_(*n*_*s*_*/n*_*c*_)^2^*/m*_*s*_.

### M5. Gaussian Precision

PING estimates the precision Ω, a regularized inverse of 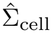, by graphical lasso (23) with cross-validated penalty on the within-condition cell residuals 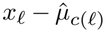, falling back to a ridge-regularized Ledoit–Wolf estimate when cross-validation cannot run or fails. Ω defines the metric in which the pair model is fit (below). Its partial correlations 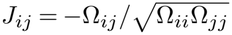 measure the coupling between pairs of programs. Predictions use Ω only as the metric of the pair model; the comparison with the co-variation of responses (Section M6) uses it for interpretation. The sensitivity of Ω to the numbers of conditions and of cells per condition is shown in Supplemental Figure S10.

### M6. Co-variation Between Cells and Across Perturbations

Whether perturbations move cells along the directions in which cells already vary is tested by comparing two correlation matrices among the programs. The cell-to-cell matrix is Ω^−1^ scaled to unit diagonal. The between-perturbation matrix is the second moment of the single-perturbation responses (expected matched, unshrunk) across conditions, 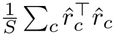 over the *S* single perturbations, minus the part expected from sampling noise alone, Ω^−1^ times the mean over conditions of the sampling-variance factor 1*/n*_*c*_ + ∑_*s*_(*n*_*s*_*/n*_*c*_)^2^*/m*_*s*_ (Section M4), and scaled to unit diagonal; on the PBMC panel this correction would make a diagonal entry non-positive and is not applied. Their similarity is the Pearson correlation over all pairs of programs, with a two-sided *p*-value from 10,000 permutations of the program labels of one matrix. To ask whether the agreement rests on a dominant direction, each matrix’s own *k* leading eigen-directions are subtracted from it (*k* = 1, 2, 3) before the comparison.

### M7. Prediction

#### Pair prediction

PING predicts every pair of perturbations *a, b* from their single effects 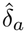, 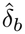 with one pair model,

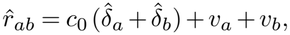

in which *c*_0_ is a retention factor shared by every pair and *v*_*e*_ is a correction for perturbation *e*, the same in every pair that *e* enters. A single effect 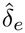 is the perturbation’s measured response, empirical-Bayes-shrunk with *e*’s own cell count in its sampling variance (a drug’s single-drug cells are pooled first); the dosage grids, the new-drug tasks and PING (Moment) use the unshrunk response instead. For a perturbation never profiled on its own it is extrapolated from similar perturbations (*New-drug prediction, Genetic perturbation prediction*, below).

Every norm, projection and error of the model is taken in the precision metric 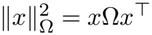, with Ω estimated from the cell residuals of the same cells (Section M5); equivalently the model is fit by least squares to the whitened responses 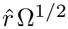 and mapped back exactly.

The pair model is a Gaussian linear model of the training pairs’ departures from additivity, fit in this metric. With *y*_*i*_ the observed response of training pair *i* = (*a, b*),

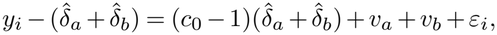

with prior *c*_0_ − 1 ~ *N* (0, 1) and, for each perturbation, 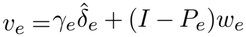, where *P*_*e*_ projects onto 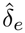. The component along the perturbation’s own effect is a fractional change, *γ*_*e*_ ~ *N* (0, *λ*_∥_), so that *e* keeps *c*_0_ + *γ*_*e*_ of its own effect in combination; their mean over the perturbations in training pairs, the typical retention, summarizes how much of the summed single effects a combination keeps (*c*_0_ and the *γ*_*e*_ trade off against each other, so only their sum is identified). The orthogonal component, 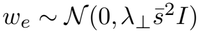 with 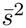 the mean squared single effect per program, is sized relative to a typical single effect rather than to *e*’s own, so that a perturbation with little effect alone can still act in combination. The noise of a pair is its measurement error plus a departure the model does not describe,

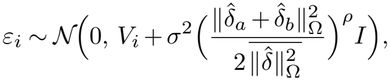

where *V*_*i*_ is known: the per-program sampling variances of *y*_*i*_ (Section M4) plus the posterior variances of the two shrunk single effects (their sampling variances where single effects enter unshrunk, on the dose grids and in the new-drug tasks), taken as independent across programs and carried into the precision metric, the singles’ term taken at *c*_0_ = 1 so the model stays linear. The four hyperparameters *λ*_∥_, *λ*_⊥_, *σ*^2^ and *ρ* ∈ [0, 1] minimize the exact leave-one-pair-out squared error of the training pairs in the precision metric, computed in closed form, with its exact gradient, for every setting and minimized over the logarithms of the three variances and over *ρ* from several starting points, without a grid. When the measurement variance is small the error depends on the variances only through their ratios, which are what the hyperparameters are reported as. Given them, *c*_0_ and the corrections are their posterior means. Only pairs whose two members both have a measured single effect are used for training, and a perturbation in no training pair has *v*_*e*_ = 0. The corrections of different perturbations are independent a priori, except across the doses of one drug (*Dosage*, below). Under leave-one-combination-out every fold refits the model, hyperparameters included; in the genetic and new-perturbation tasks it is fit once per seed on the training pairs. With very few training pairs in the K562 CRISPRi splits the corrections, and the hyperparameters chosen for them, are poorly determined. The fit is computed in the coordinates of *c*_0_ and the corrections, eliminating the perturbations outside a small set that touches every training pair one at a time, so its cost grows with that set rather than with the number of pairs.

With no training pairs, *c*_0_ and *v* cannot be estimated, and the model reduces to the additive sum 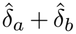 of shrunk single effects (PING (EB)) or, with *c*_0_ estimated from the singles alone, to PING (Moment), scale 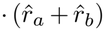 of the unshrunk single responses, with

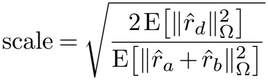

over all single responses and all their pairwise sums, so that a predicted pair’s typical squared magnitude is twice a single perturbation’s.

#### Reading the pair model

For the interpretation analyses (Sections 2.2 and 2.4), a perturbation’s change in combination is 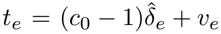 from the model fit on all pairs, its cosine with and size relative to 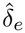 measured in the precision metric. A held-out pair’s predicted departure from additivity is its leave-one-combination-out prediction minus 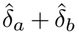, and its observed departure the observed response minus the same sum. Agreement is the per-pair cosine across programs. Its chance level is the mean cosine of each observed departure with every other pair’s predicted departure, and its *p*-value comes from reassigning the predicted departures among pairs (the permutation test of Section M11). The single effects 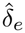 are shrunk as in the benchmarks, with the prior variance estimated over all of the dataset’s single perturbations. The share of departure removed, 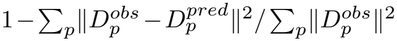, is compared with the model restricted to *c*_0_ (*v* = 0, same folds) and with the best per-pair rescaling of the additive sum fitted to each pair’s own observed response. Stability is the cosine between *t*_*e*_ fit on all pairs and fit without each of *e*’s pairs. The genetic analyses use every double whose two single-gene conditions are profiled, rather than GEARS’s split. Programs are labelled by the Hallmark/GO term with the strongest loading enrichment.

#### Dosage

A dose grid is predicted by the same pair model, with each drug at each dose one perturbation: combination (*d*_1_, *d*_2_) takes its single effects from the grid’s single-axis conditions (*d*_1_, 0) and (0, *d*_2_), the additive baseline is 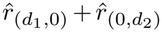, and PING predicts

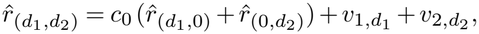

fit per grid in the cell-residual metric of the same fit. The one change from drug pairs is the prior on the corrections: the components of 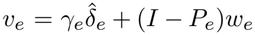 are correlated across the doses of one drug, 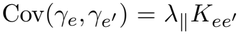 and 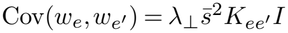, with 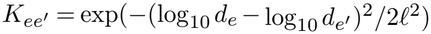 for two doses of one drug and 0 across drugs, so a dose with few training combinations borrows its correction from the drug’s neighbouring doses. The length scale *l* is chosen from {2, 1, 0.5, 0} log_10_ units (*l* = 0: independent corrections, as for drug pairs) by the same leave-one-pair-out error, minimized over the other hyperparameters at each *l*, ties keeping the larger *l*. D-SPIN’s dose-response model is reimplemented as its authors fit it, jointly per program, under both readings of its interaction term that their paper supports; its fitting details and the training-size sweep are in Supplementary Methods.

#### New-drug prediction

An unseen drug’s single effect is predicted by kernel ridge regression over radius-2 Morgan fingerprints with a Tanimoto kernel, trained on the training drugs’ unshrunk per-drug responses, with the ridge penalty chosen per program by generalized cross-validation from a grid of 21 penalties, 1 and 3 times each power of ten from 10^−6^ to 10^4^ (the same grid in every kernel ridge fit of the paper). The fit has an intercept, the value a prediction falls back to for a drug dissimilar to every training drug, chosen per fit between the training mean and zero by leave-one-out error over the training drugs. A held-out drug pair is predicted by the pair model fit on the training pairs, the held-out drug entering through its predicted single effect.

#### Genetic perturbation prediction

Genetic pairs are predicted by the same single effects and pair model; the strata differ only in which single effects are measured and which are extrapolated. Each gene is represented by its row of Jaccard similarities between GO annotation sets, from the gene-similarity list GEARS’s data loader supplies (pairs above 0.1; the gene’s own entry 1), and the gene kernel Γ is the Gram matrix of these unit-normalized rows, the cosine similarity of two genes’ GO neighborhoods. A gene with no train-split single is extrapolated by kernel ridge regression over Γ from the shrunk train-split singles (no intercept; penalty per program by generalized cross-validation); an unseen single is predicted by this alone, and a pair by the pair model fit on the train-split doubles whose two genes both have a train-split single, each gene entering with its observed single effect if it has one and its extrapolation otherwise. Within each stratum every method is scored on one shared set of conditions (Supplementary Methods). The shrinkage prior variance is estimated from the train-split singles (from all singles in the all-pairs setting, where every single is disclosed). The estimate is positive for every program in every split of both K562 screens (27 and 69 train-split singles), so no program’s single effects are shrunk to zero. The precision is estimated once per screen from all of its cells, held-out conditions included.

#### All-pairs setting

With every single-gene effect disclosed and no double in training, the regime of the additive baseline of Ahlmann-Eltze et al. (10), a pair is predicted from its two single-gene effects, drawn from every single-gene condition, as PING (EB) or PING (Moment), with the moment scale fit from the full panel of singles. GEARS is retrained under a matching split of every single-gene condition.

### M8. Datasets and Gene Programs

Every dataset is log1p(CP10K)-normalized to construct the baseline (Table 2). Furthermore, each baseline is given the dataset’s full gene set and applies its own preprocessing to it, which for three methods restricts the genes modelled (Section M9). PING’s programs are fit on every gene detected in at least as many cells as the median group sharing a condition and cell type holds, each weighted by the share of its variance that exceeds the variance of a typical gene at its expression level.

#### Genes considered

Cells are grouped by condition and cell type. A gene enters program discovery only if it is detected in at least as many cells as the median group holds. A gene seen in fewer cells than a typical condition holds only varies between cells but not between conditions, and thus is ignored. The minimum is 330 cells for the K562 CRISPRa screen, 255 for the K562 CRISPRi screen, and 25, 313 and 114 for the PBMC drug-pair, dosage and new-drug panels.

#### Gene weights

For each gene *g* that is considered, with associated mean *m*_*g*_ and variance *v*_*g*_ of its CP10K-normalized counts over all cells, let 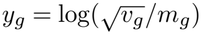 be its log coefficient of variation. Count noise makes *y*_*g*_ decrease as mean expression decreases, so a gene is compared with the genes expressed at its level, through two fits that assume a shape and nothing else: no trend formula, expression bins or smoothing bandwidth. The first is the typical value 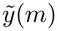, the non-increasing function of expression closest to the *y*_*g*_ in summed absolute deviation (an isotonic median regression); a gene’s excess is 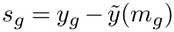. A gene with no variance beyond typical still has *s*_*g*_ *>* 0 half the time, and the size of this scatter depends on the expression level. The second fit is therefore the scatter *τ* (*m*) of the genes below the typical value: *τ* ^2^(*m*) is the least-squares fit to their 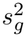 among functions that fall with expression up to a turning point and do not fall after it, the turning point itself chosen by least squares, which allows the wider scatter of the most highly expressed genes. For a gene above the typical value, *τ* ^2^ is linearly interpolated in expression rank between neighboring genes below it. With *d*_*g*_ = *s*_*g*_*/τ* (*m*_*g*_), scatter carries a gene as far below the typical value as above it, so the genes with *d*_*g*_ *≤ −t* estimate how many genes exceed *t* by scatter alone; the genes kept are those with *d*_*g*_ ≥ *t*^*^, where *t*^*^ is the smallest threshold at which

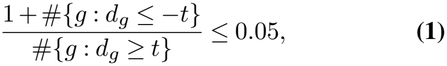

a false-discovery rate of 5%. The number of genes kept is thus set by the data: 1,801 for the K562 CRISPRa screen, 1,610 for the K562 CRISPRi screen, and 670, 507 and 842 for the PBMC drug-pair, dosage and new-drug panels. Since 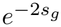 is the share of the variance of a gene that a typical gene at its expression level would have, a kept gene receives the weight

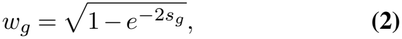

and every other gene gets assigned weight zero. Condition labels enter only through the detection minimum.

#### Cell weights

Programs are fit on every cell. So that conditions and cell types with many cells do not dominate, each cell is weighted by 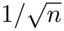, where *n* is the number of cells in its group; the weights, scaled to mean one, enter the gene means, the gene standard deviations and the squared error of the fit below.

#### Programs

Let *x*_*cg*_ be the log1p(CP10K) expression of gene *g* in cell *c*, and 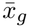 and *σ*_*g*_ its cell-weighted mean and standard deviation over all cells (*σ*_*g*_ floored at the 5th percentile over the genes scored). Programs are fit to the centered, weighted expression 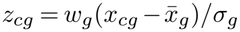, in which each gene’s variance is the share of its variance in excess of a typical gene’s. The *K* programs are the rows of the loading matrix *H* ∈ ℝ^*K×G*^ that minimizes

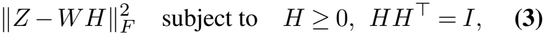

with unconstrained cell scores *W*. This is an orthogonal semi-nonnegative matrix factorization (24): the orthogonal NMF thatJiang et al. (18) use for program discovery, with non-negativity kept on the gene loadings and dropped on the cell scores, which the centered expression requires. A non-negative matrix with orthonormal rows has at most one non-zero entry per column, so the programs are disjoint gene sets with non-negative loadings. The objective is minimized by alternating two exact steps: given *W*, each gene joins the program whose scores it follows best with a non-negative coefficient, and given *H, W* = *ZH*^⊤^. The explained variance cannot decrease, and the fit stops when no gene changes program. Each fit starts from the profiles of *K* genes drawn in proportion to the variance the genes already drawn leave unexplained, and the best of 100 starts by explained variance is kept. Both steps depend on the cells only through the gene-by-gene matrix *Z*^⊤^*Z*, on which the iteration is carried out, so a start costs the same whatever the number of cells. Every cell is then scored on the programs, *p*_*c*_ = *Hz*_*c*_; scores are signed and linear in expression, so a gene-space response *δ* maps to program space as *H* diag(*w*_*g*_*/σ*_*g*_) *δ* (Section M9).

#### Number of programs

The number of programs is chosen for each basis from the fits themselves. Let *E*(*K*) be the share of the total variance 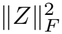 explained by the best fit with at most *K* programs. Programs are disjoint gene sets, so placing each of the *K* weighted genes of highest variance in a program of its own is one admissible fit, and *E*(*K*) is at least *E*_0_(*K*), the summed variance shares of those *K* genes; if genes varied independently, no grouping of genes would explain more, and *E*(*K*) would equal *E*_0_(*K*). The excess *E*(*K*) − *E*_0_(*K*) therefore measures the variation that genes share. It rises while further programs capture shared variation and falls once they do little more than set single genes apart. Programs are fit at every rank from 2 to 60, with 100 random starts at each. The number of programs is the smallest rank whose excess is within a tolerance of the largest excess, the tolerance being the standard deviation of the explained variance over the 100 starts at the rank of largest excess. This gives 20 programs for the PBMC drug-pair panel (largest excess at rank 30), 11 for the PBMC dosage grids (15), 18 for the full PBMC panel (20), 9 for the K562 CRISPRa screen (16) and 9 for the K562 CRISPRi screen (21); the PFlog basis of the K562 CRISPRa screen (Supplemental Table S14) has 7 (11). The explained variance, the reference, the excess and the agreement between starts at every rank are shown in Supplemental Figure S1. Programs hold a median of 31, 47 and 30.5 genes on the PBMC drug-pair, dosage and full panels, 148 on the K562 CRISPRa screen and 130 on the K562 CRISPRi screen.

The K562 screens are split by GEARS’s simulation split, passed to every method as GEARS’s own split files; their GO kernels are built per screen. The K562 CRISPRi screen’s doubles pair genes from two classes, and GEARS’s unstratified split leaves this small design with no training doubles at some seeds; seeds 7, 10 and 15 are used, under which every split has training and test doubles and no held-out double has both genes unseen.

The K562 CRISPRa screen keeps the cells with a confident guide assignment (104,507 of 111,446). Three conditions involving genes absent from GEARS’s GO graph (IER5L, KIAA1804 and IER5L+LYL1; 1,246 cells) are not part of any benchmark or interpretation analysis, leaving 103,261 cells in 234 conditions. The PBMC new-drug panel keeps the drugs whose SMILES string resolves to a structure (973,465 of the release’s 1,097,341 cells). Program discovery and the precision use every cell of each dataset before these exclusions (104,507 and 1,097,341 cells).

### M9. Baseline Methods and Cross-Method Scoring

#### Training

Every gene-level baseline in Table 1 is trained in gene space on log1p(CP10K) expression (scFoundation-GEARS on raw counts, its foundation model’s convention), not on PING’s program scores. Each uses the full gene set unless its own preprocessing restricts it. Namely, AttentionPert is trained with its 5,025-gene panel, scFoundation-GEARS with its foundation model’s 19,264-gene vocabulary, and SAMS-VAE with approximately 2,000 highly variable genes. D-SPIN is fit on the program scores (Supplementary Methods). CIPHER (15) predicts single targets only, so a double is the sum of its two single-gene predictions. It is run under log1p(CP10K) and under its own PFlog transform. CIPHER, scGen and SAMS-VAE estimate each gene’s effect from its own single-gene condition regardless of split, so they are compared only where every method has that information (the known-singles stratum and the all-pairs setting). Within a dataset, task and seed every method receives the identical split, passed as an explicit list of conditions.

#### Projection into program space

A baseline’s predicted response *δ* ∈ ℝ^*G*^ (predicted mean minus control mean) is projected onto the programs as

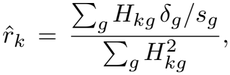

with *H* the gene–program loadings and *s*_*g*_ = *σ*_*g*_*/w*_*g*_ the per-gene scale applied before the program fit. This is the least-squares coefficient of the scaled response on each program’s loading vector, which is used as a fixed linear map applied after training. Basis genes absent from a baseline’s output (at most 1% are allowed) contribute zero. The map is not orthogonal, so a gene-space cosine is not comparable with a program-space one. Four variants are scored in their own space instead: AttentionPert (a 5,025-gene panel), scFoundation-GEARS (its 19,264-gene vocabulary) and SAMS-VAE (about 2,000 genes) omit 30.9%, 16.3% and 59.6% of the genes carrying PING’s loadings on the K562 CRISPRa screen (54.8% for SAMS-VAE on the CRISPRi screen), too many for a faithful projection, and CIPHER’s PFlog variant is normalized differently from the loadings. Only scale-invariant metrics are compared across these spaces.

#### Ground truth

Every method in a comparison is scored against one shared, unshrunk observed response. Empirical-Bayes shrinkage changes only what a model is trained on, and does not affect its testing. For the dosage grids it is the batch-matched control-relative response in the fit’s standardized coordinates. For the drug and genetic benchmarks it is the expected matched response. To calculate the response first each perturbed cell is matched to the mean of the control cells of its batch and cell type. The response is the difference between the perturbation’s cells and these matched means. These calculations are performed on the program space representation, and the resulting response is used to grade all predictions.

#### Wall-clock time

PING’s times cover fitting and scoring the reported model. Every other method’s timing covers its own training and prediction, per seed. Every CPU or GPU method was timed on the same server, and PING’s steps ran with between 4 and 12 CPU threads. PING’s exclude the two one-off steps shared by every task on a dataset. Choosing the number of programs (every rank from 2 to 60, 100 starts each, 12 CPU threads) takes 100 s (PBMC drug-pair panel), 113 s (PBMC dosage), 450 s (K562 CRISPRa), 655 s (K562 CRISPRi) and 711 s (full PBMC panel). Fitting the programs at the chosen rank and scoring every cell, including the gene weights, takes 10 s, 56 s, 54 s, 23 s and 134 s for the same five bases, at 8 or 12 threads. Charged in full to a single task, the two steps together (2 to 14 minutes) are comparable to the training time of the fastest baselines on each dataset (1 to 14 minutes: scGen and biolord on the PBMC drug-pair panel, chemCPA and ARC/STATE on the full PBMC panel, CIPHER on the K562 screens, Scouter and scGen on the K562 CRISPRi screen) and leave every comparison with a baseline that trains for 20 minutes or more unchanged. Within its thread budget, PING runs the independent pair-model fits (the leave-one-combination-out folds, and a fit’s starting points and dose kernels) in single-threaded worker processes, as many as the threads it is given.

### M10. Evaluation Metrics

With *r*_*c*_, 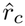 the observed and predicted program-space responses of held-out condition *c*, and *R*, 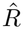 their stacked matrices over *n* conditions, direction is the mean cosine similarity 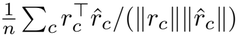 and magnitude the relative root mean squared error 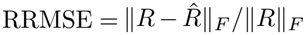, pooled so that a near-zero response contributes little; predicting zero gives RRMSE = 1. Where a method is run with several seeds, each metric is computed within a seed and then averaged over seeds. Case-study panels show the per-condition relative residual norm 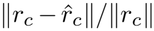. Global 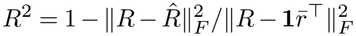, reported for dosage and new-drug prediction, takes the mean observed response as its reference and can be negative. Cosine and RRMSE are invariant to a common positive rescaling (not to per-feature rescaling or renormalization) and are the only metrics compared across response spaces; MSE is not.

### M11. Statistical Inference for Prediction Benchmarks

The drug benchmarks and the interpretation analyses report permutation *p*-values from reassigning predicted vectors to observed conditions (using 10,000 permutations). Numerical settings that are fixed throughout are listed in Supplemental Table S15. The genetic benchmarks report the mean over three train/test splits instead, with per-seed values in the Supplement.

## Code Availability

PING is available as a Python package at https://github.com/pachterlab/OP_2026, including the notebooks reproducing every figure and table.

## Notes

### Competing Interest Statement

The authors have declared no competing interest.

