## Supplemental File 1 for "Pooled Gaussian Models for Single-Cell Inference and Prediction"

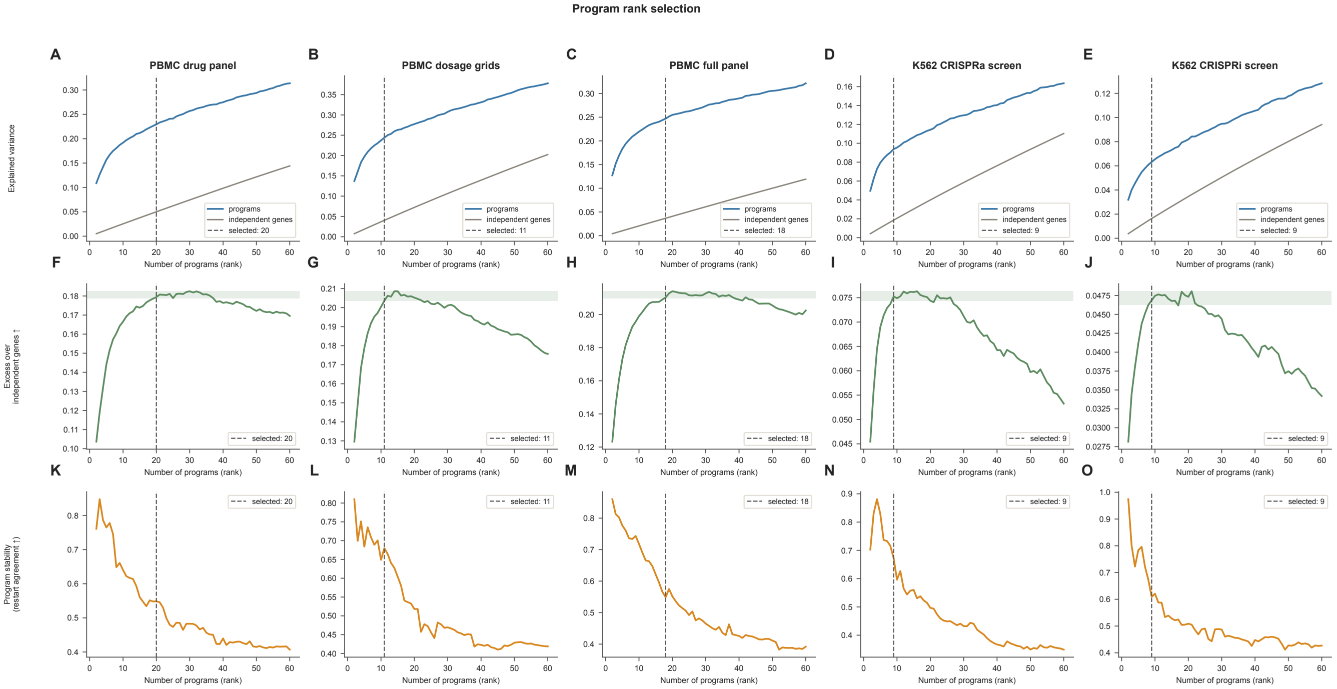



**Supplemental Figure S1. Choosing the number of gene programs.** Three quantities at every rank from 2 to 60 for the five program bases used in the benchmarks: the PBMC drug-pair panel **(A, F, K)**, the PBMC dosage grids **(B, G, L)**, the full PBMC panel used for new-drug prediction **(C, H, M)**, the K562 CRISPRa screen **(D, I, N)**, and the K562 CRISPRi screen **(E, J, O)**. **(A–E)** Share of the variance of the weighted expression explained by the programs (best of 100 random starts) and by the independent-genes reference, the same number of highest-variance genes taken alone. **(F–J)** Excess of the programs’ explained variance share over the reference, which measures the variation genes share; the band extends one standard deviation over starts below the largest excess. **(K–O)** Agreement between random starts (mean matched cosine between the programs of the best start and those of each other start). Every rank is fit with the basis’s own gene weights and cell weights (Methods). The dashed line marks the number of programs used, the smallest rank whose excess lies within the band: 20, 11, 18, 9 and 9, with the largest excess at ranks 30, 15, 20, 16 and 21. The excess rises steeply over the first ranks, is nearly flat around its maximum, and declines at higher ranks, where further programs explain little more than single genes do. Agreement between starts falls with rank on every basis and is 0.55–0.68 at the ranks used.

### Supplementary Methods

**D-SPIN’s dose-response model.** Jiang et al. (1) give two mutually inconsistent statements of their dose-response equation, unchanged between the bioRxiv preprint and the published version: a narrative equation that scales the interaction term by both single-drug sigmoids’ amplitudes, and the equation their STAR Methods states was the literal input to their nonlinear least-squares solver, with no such scaling. Their public code contains only the core network-inference package, not this dose-response analysis, so which reading was used cannot be determined; both are reimplemented, the main text reporting the beta-scaled (narrative-equation) reading as “D-SPIN”, the more accurate of the two (overall RRMSE 0.257 against 0.278), and Supplemental Table S5 reporting both. Both are fit jointly, as Jiang et al. (1) describe: one nonlinear least-squares call per program estimates both single-drug sigmoids together with the interaction term over the pooled single-axis and training combination data. Unlike the additive baseline and PING, the joint fit reconstructs its single-axis part from its sigmoids rather than reading off the observed single-axis responses, so under leave-one-combination-out every fold refits both sigmoids. Each fold’s optimizer is warm-started from a sigmoid fit to that program’s single-axis responses alone, which seeds the initial guess and does not constrain the joint fit. Warm-start fits are allowed up to $10^6$ function evaluations and all converged on this panel; the joint fit is allowed $2 \times 10^4$ evaluations per program and fold, and one that does not converge keeps its warm-start single-axis parameters with no interaction term, which happened for a small number of programs.

**Accuracy versus the number of training combinations.** Jiang et al. (1)’s headline dosage result is a sweep over how many combination-dose conditions are supplied in training, reporting that accuracy jumps from zero to one combination and improves only marginally thereafter. It is reproduced here for D-SPIN and PING over a wider range of sizes (Supplemental Table S6). For each training-set size $n \in \{0, 1, 3, 10, 15, 20\}$, each model is fit on the single-axis responses plus $n$ combinations and evaluated on every remaining combination. At $n = 0$ the interaction term is set to zero, following Jiang et al. (1)’s convention, so the joint fit reduces to the two single-axis sigmoids and PING’s pair model to the additive sum. At $n = 1$ every one of the grid’s 25–30

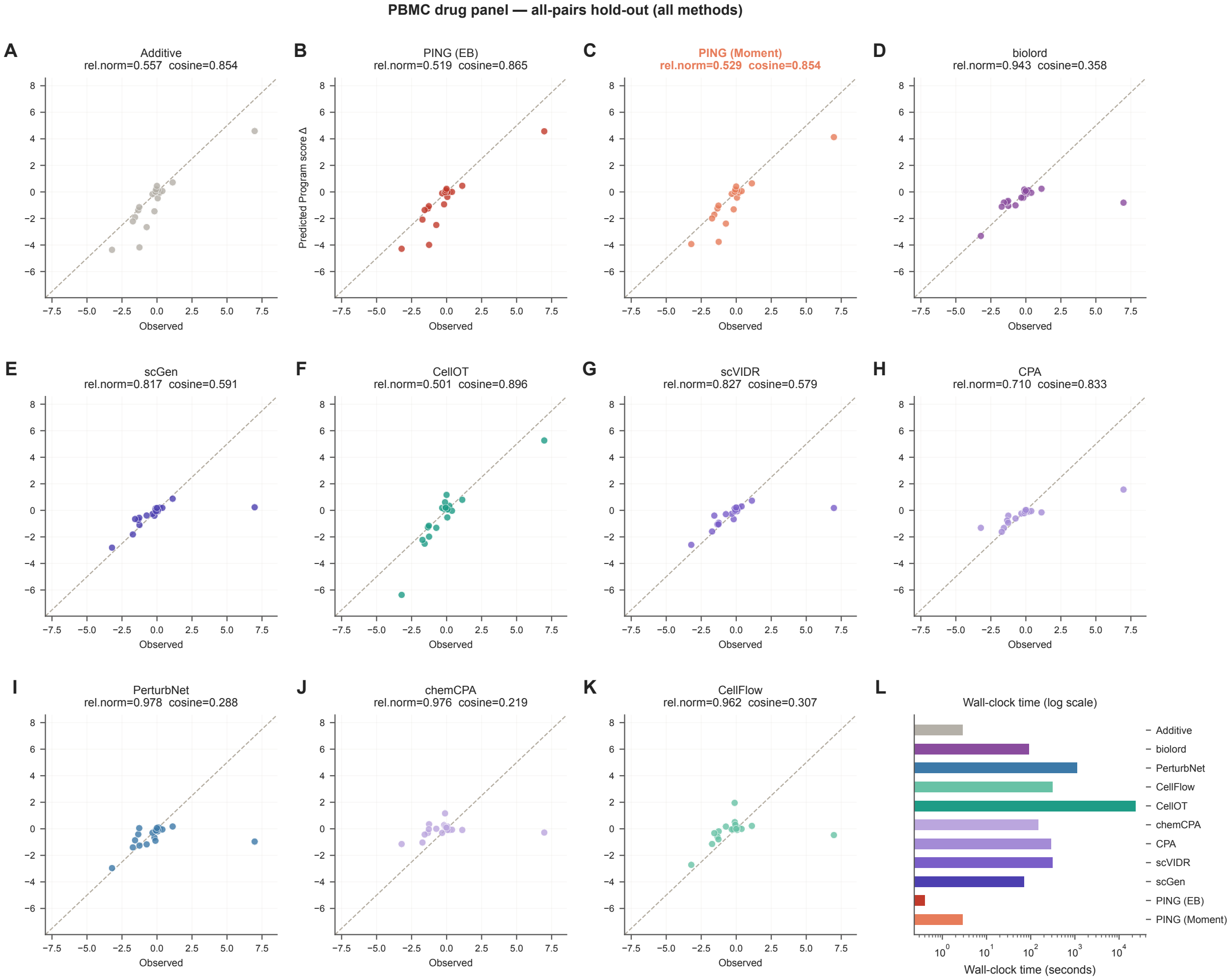


**Supplemental Figure S2. PBMC all-pairs benchmark — all methods.** The full-method companion to the main text all-pairs figure (Figure **??**): the same case-study pair (Bortezomib–Dasatinib), showing every benchmarked method's case-study panel rather than only PING (Moment) and the additive baseline. **(A–K)** Predicted vs. observed program-score responses for the additive baseline **(A)**, PING (EB) **(B)**, PING (Moment) **(C)**, biolord **(D)**, scGen **(E)**, CellOT **(F)**, scVIDR **(G)**, CPA **(H)**, PerturbNet **(I)**, chemCPA **(J)**, and CellFlow **(K)**, each annotated with its relative residual norm and cosine on this pair. **(L)** Wall-clock training time per seed (log scale), as in Figure **??**B.

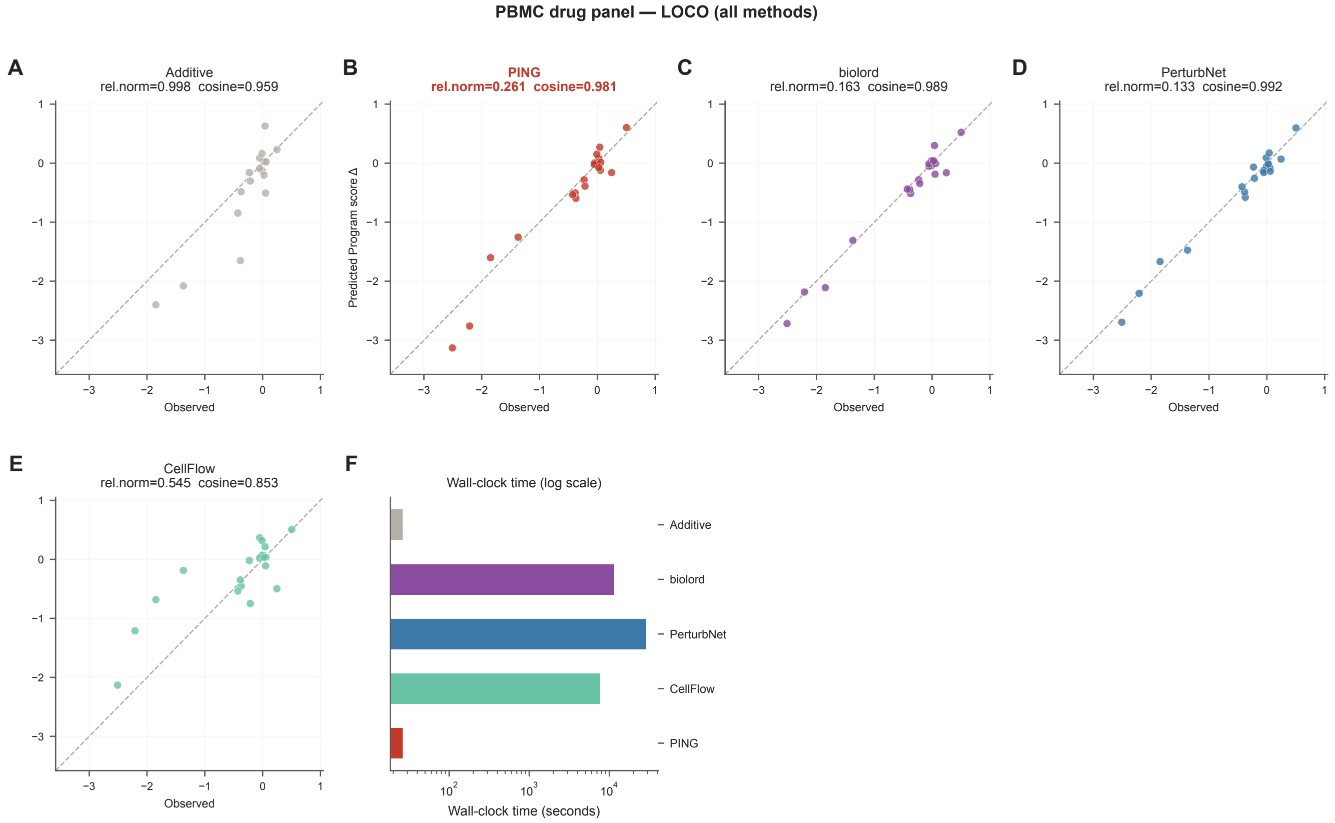


**Supplemental Figure S3. PBMC LOCO benchmark — all methods.** The full-method companion to the main text LOCO figure (Figure **??**): the same case-study pair, showing every LOCO-capable method's case-study panel rather than only PING and the additive baseline. **(A–E)** Predicted vs. observed program-score responses for the additive baseline **(A)**, PING **(B)**, biolord **(C)**, PerturbNet **(D)**, and CellFlow **(E)**, each annotated with its relative residual norm and cosine on this pair. **(F)** Wall-clock training time per seed (log scale), as in Figure **??**B.

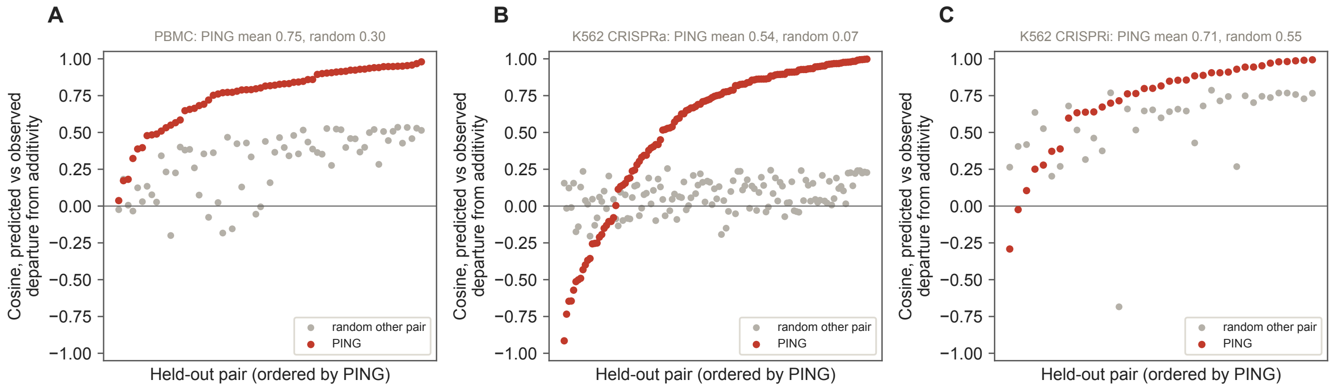


**Supplemental Figure S4. PING's predicted departures from additivity, every dataset (leave-one-combination-out).** As main-text Figure **??**A for the PBMC drug-pair panel **(A)**, the K562 CRISPRa screen **(B)** and the K562 CRISPRi screen **(C)**: per held-out pair, cosine between PING's predicted and the observed departure from additivity (red), and the mean cosine of the observed departure with every other pair's prediction (grey). The same pair model and protocol are used for drugs and genes; for the K562 screens every double whose two single-gene conditions are profiled is held out in turn (Methods).

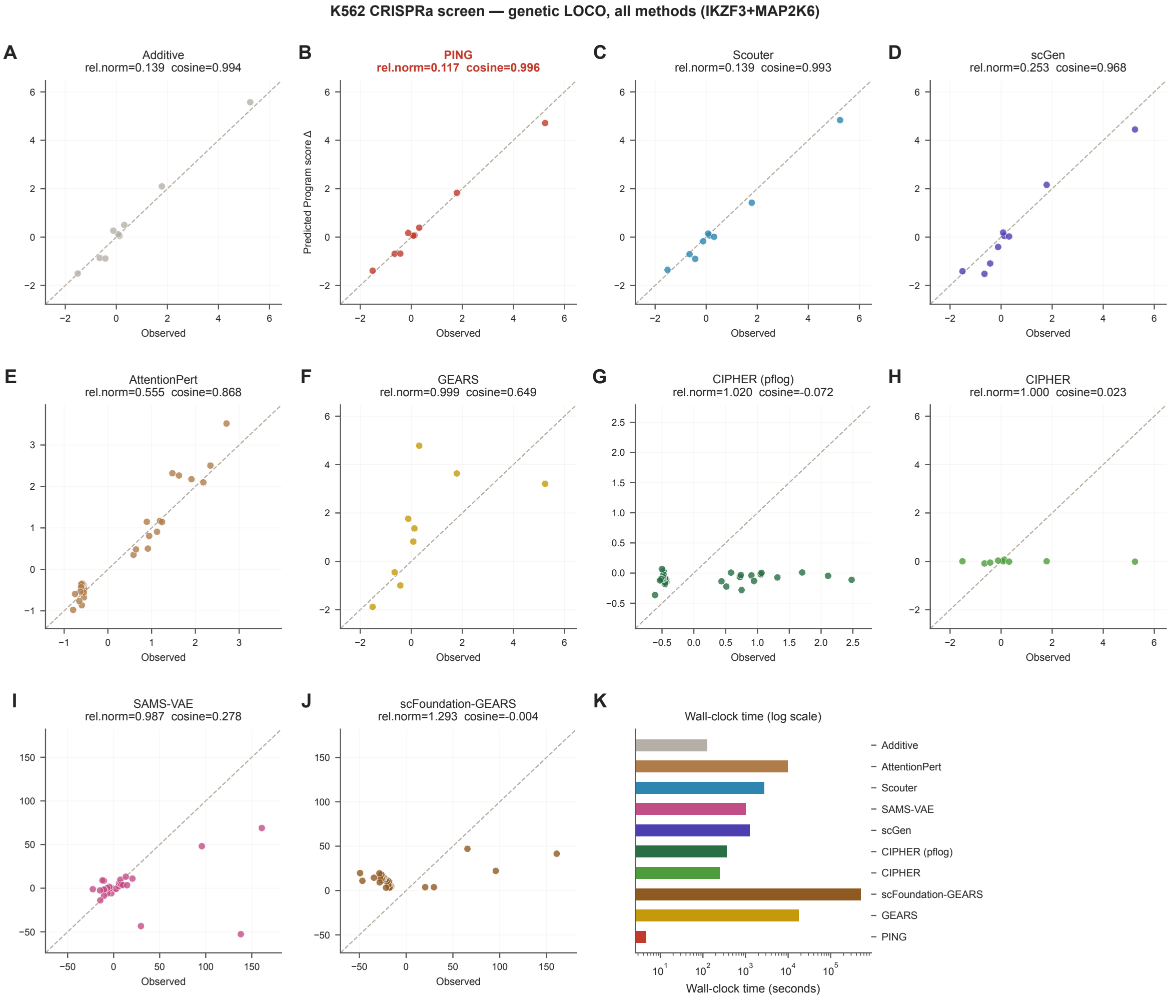


**Supplemental Figure S5. K562 CRISPRa screen, pairs of individually profiled genes: all ten methods.** Companion to Figure **??**, showing every method's case-study panel for the same held-out pair, each annotated with its relative residual norm and cosine. **(A–J)** Predicted vs. observed responses for Additive, PING, Scouter, scGen, AttentionPert, GEARS, CIPHER (PFlog), CIPHER (logcp10k), SAMS-VAE, and scFoundation-GEARS, each in the response space in which it is scored: program space for PING, Additive, GEARS, Scouter, CIPHER (logcp10k) and scGen; native gene space for CIPHER (PFlog), SAMS-VAE, scFoundation-GEARS and AttentionPert (Methods). Mean cosine versus RRMSE for all ten is shown in Figure **??**A. **(K)** Wall-clock training time per seed (log scale).

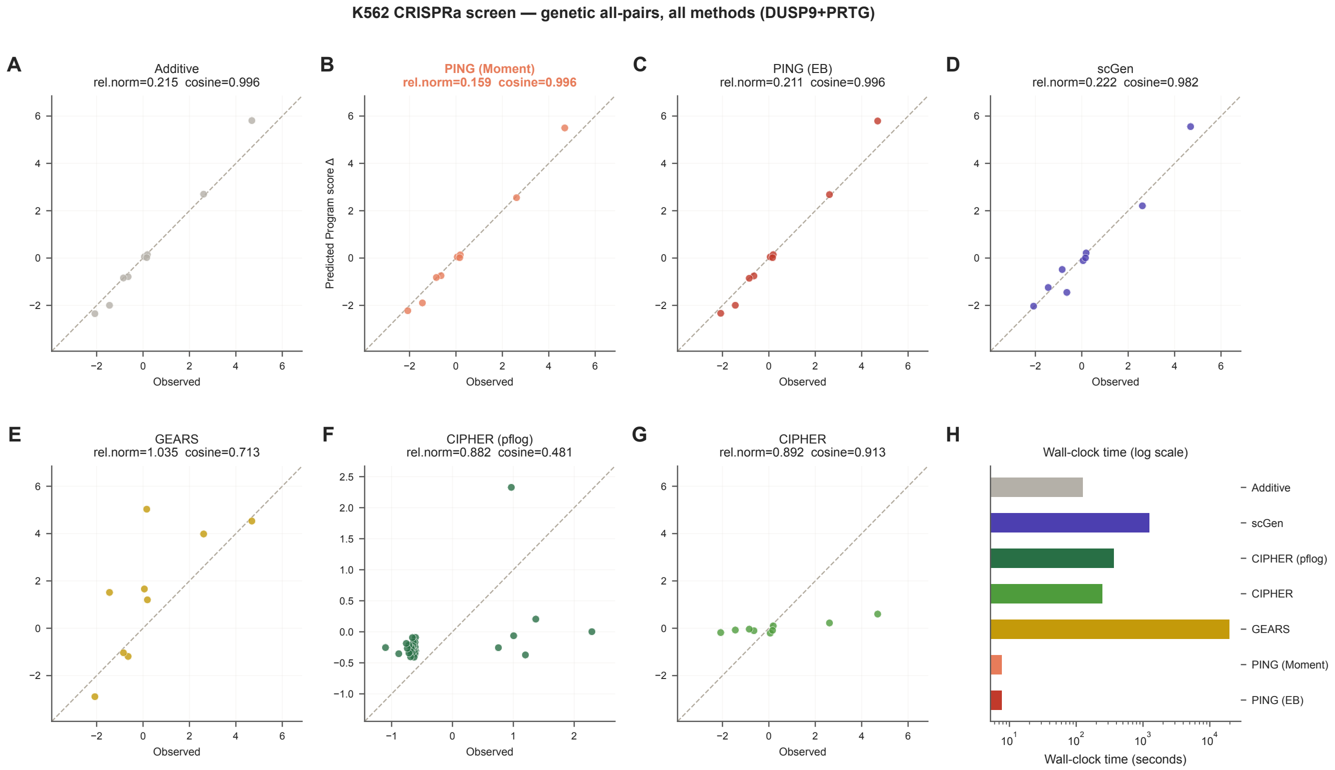


**Supplemental Figure S6. K562 CRISPRa screen, pairs from only singles: all seven methods.** Companion to main-text Figure **??**, showing every method's case-study panel for the same held-out pair, each annotated with its relative residual norm and cosine. **(A–G)** Predicted vs. observed responses for Additive, PING (Moment), PING (EB), scGen, GEARS, CIPHER (PFlog), and CIPHER (logcp10k), each in the response space in which it is scored (program space, except CIPHER (PFlog) in its native gene space; Methods). **(H)** Wall-clock training time per seed (log scale).

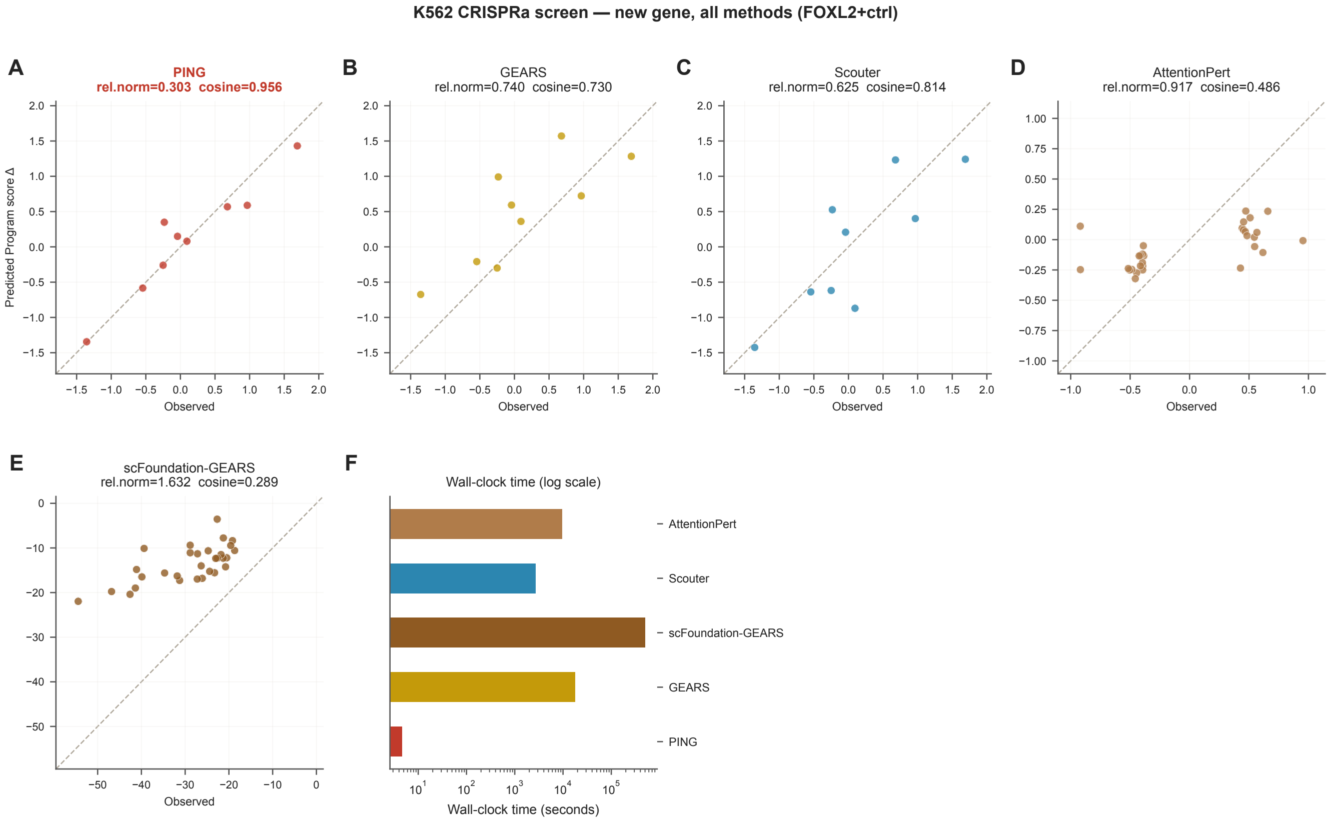


**Supplemental Figure S7. K562 CRISPRa screen unseen-gene prediction: all five methods.** Companion to main-text Figure **??**, showing every method's case-study panel for the same held-out gene, each annotated with its relative residual norm and cosine. **(A–E)** Predicted vs. observed responses for PING, GEARS, Scouter, AttentionPert, and scFoundation-GEARS, each in the response space in which it is scored (program space for PING, GEARS and Scouter; native gene space for AttentionPert and scFoundation-GEARS; Methods). **(F)** Wall-clock training time per seed (log scale).

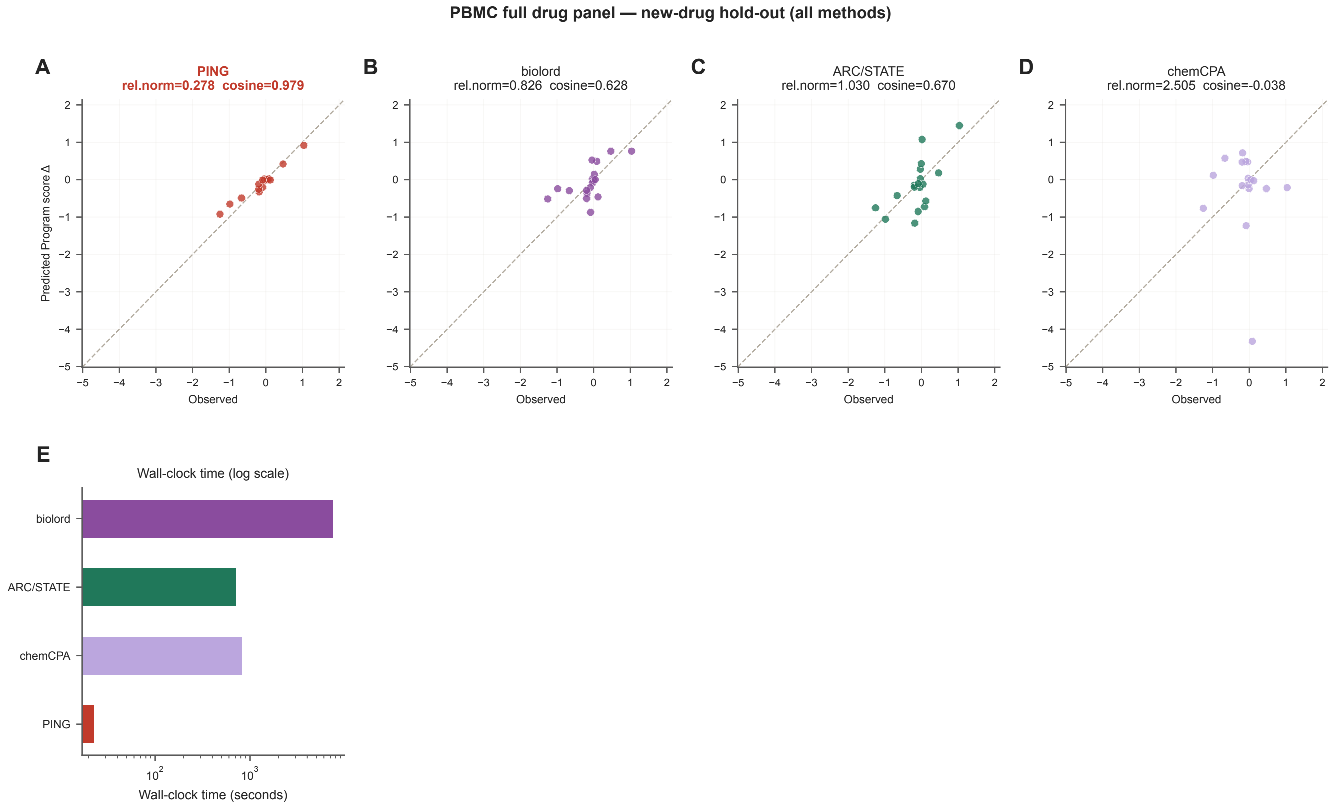


**Supplemental Figure S8. PBMC new-drug benchmark — all methods.** As the main text new-drug figure (Figure **??**) but showing the predicted vs. observed program-score panels for every benchmarked method. **(A–D)** Predicted vs. observed program-score responses on a representative held-out drug, ordered by decreasing aggregate mean cosine similarity: PING **(A)**, biolord **(B)**, ARC/STATE **(C)**, and chemCPA **(D)**. **(E)** Wall-clock training time (log scale).

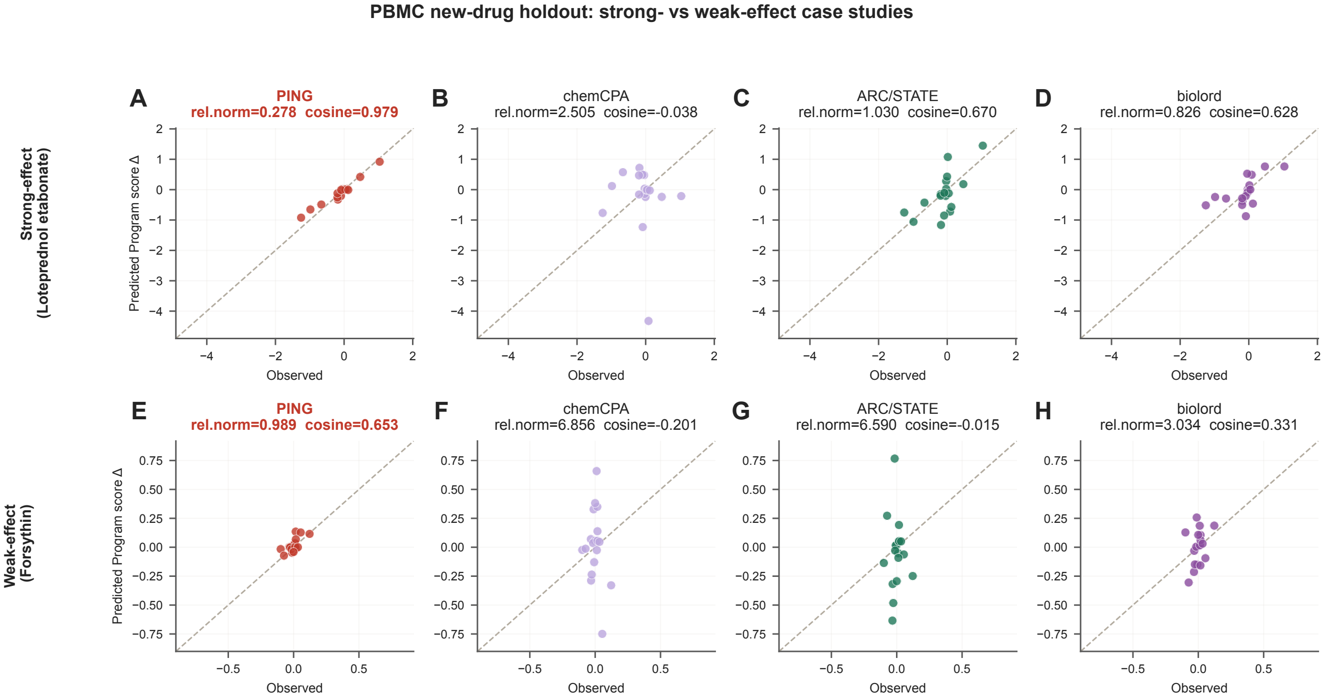


**Supplemental Figure S9. New-drug strong- vs weak-effect case studies.** Predicted vs. observed program-score responses (seed 0) for one drug PING scores as strong-effect (Loteprednol etabonate, top row) and one it scores as weak-effect (Forsythin, bottom row), across all four new-drug methods. All four methods are scored against the same observed response (Methods): PING predicts in its native fitted program space; chemCPA, ARC/STATE, and biolord are each trained and predicted in their native gene space, then projected into that program space via a fixed linear map. The two drugs' observed response norms are 2.1 and 0.20, so each panel reflects a strong- or weak-effect target for every method shown. Axes are shared across methods within each row (as in the other case-study figures) so that panel-to-panel differences in prediction magnitude are directly comparable. **(A–D)** Strong-effect drug (Loteprednol etabonate): PING **(A)** predictions track the true response closely along the diagonal (cosine $0.979$); ARC/STATE **(C)** and biolord **(D)** recover the direction more loosely (cosine $0.670$ and $0.628$); chemCPA's **(B)** predictions are unrelated to the true response here (cosine $-0.038$). **(E–H)** Weak-effect drug (Forsythin): PING's **(E)** predictions are partly aligned with the near-null true response (cosine $0.653$), with a relative residual norm ($0.989$) as large as the true response itself — the over-extrapolation described in the main text; biolord's **(H)** is weakly aligned with it (cosine $0.331$), ARC/STATE's **(G)** ($-0.015$) is unrelated to it and chemCPA's **(F)** ($-0.201$) points away from it, and chemCPA and ARC/STATE overshoot the magnitude about sevenfold (relative residual norms $6.856$ and $6.590$). No method recovers this near-null condition convincingly, consistent with the aggregate weak-effect cosines in Figure **??** all sitting close to zero. These two conditions illustrate the aggregate strong-/weak-effect pattern in Figure **??**, though not every individual strong-/weak-effect pairing needs to reproduce the aggregate ordering.

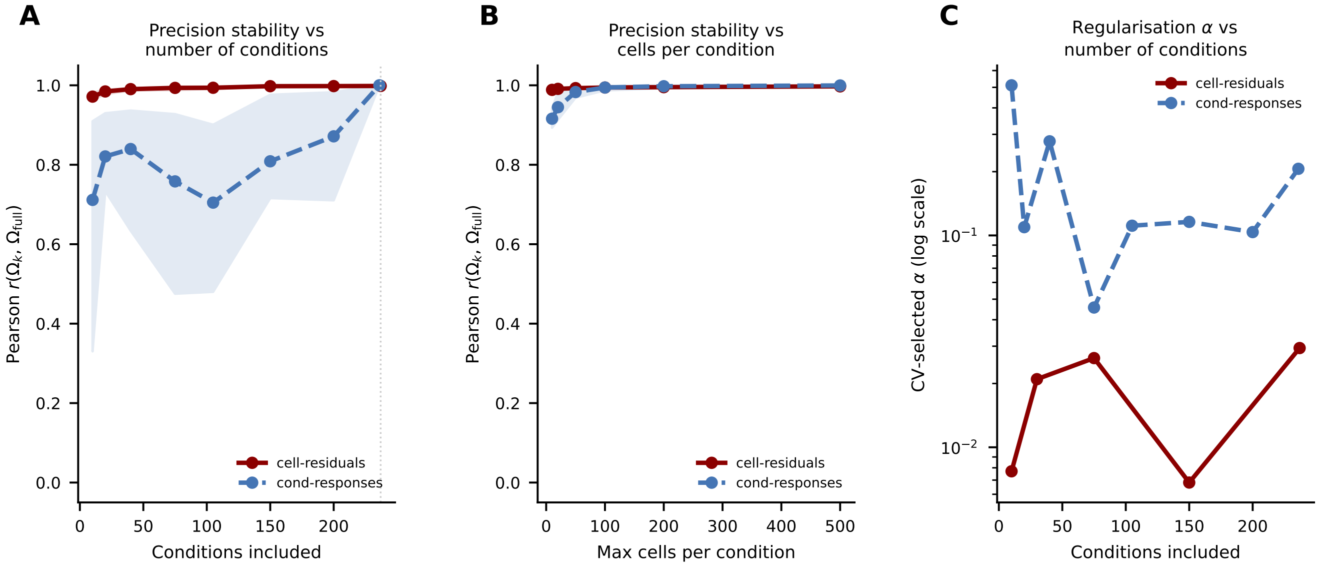


**Supplemental Figure S10. Sensitivity of the PING precision matrix to sample size.** Stability of the estimated precision matrix $\Omega$, measured as the Pearson correlation with the full-data estimate $\Omega_{\text{full}}$, as a function of the number of conditions included **(A)** and the cap on cells per condition **(B)**, together with the cross-validated regularisation $\alpha$ versus the number of conditions **(C)**. Both sample-matrix modes are evaluated on the same data, the K562 CRISPRa screen's 9 program scores: cell-residuals (PING's default, used by every benchmark) and condition-responses. In the stability panels the cell-residual regularisation is held at its full-data cross-validated value so the curves isolate sample-size effects, while the condition-response fits re-select it by cross-validation; shaded bands span repeated subsamples. The cell-residual estimate is stable from the smallest subsamples (mean correlation 0.97 with ten conditions and 0.99 or more from 40); the condition-response estimate is less stable and more variable across subsamples (0.70–0.87 below the full set of conditions).

single-combination training sets is evaluated once; for every other size 200 subsets are drawn at random (without replacement within a draw). Each draw is scored on its own held-out combinations (mean cosine, pooled RRMSE, global $R^2$); the value reported for a size is the mean of these per-draw scores, with a 95% percentile-bootstrap interval over draws (1,000 resamples), so the interval reflects which combinations were used for training rather than resampling of held-out points within one draw. At $n = 1$, Jiang et al. (1)'s own choice, both doses at their highest profiled value (“saturating dose”), is reported as a separate point.

**Shared condition sets for the genetic strata.** Within each genetic stratum every method is scored on one set of conditions. PING's pair model, like the additive baseline, is defined only for a pair whose two genes both have a single-gene condition in the training split. GEARS's label for pairs of seen genes (combo_seen2) also counts a gene whose single-gene condition was assigned to the validation split, so this stratum is restricted, for every method, to the pairs meeting the stricter condition: 15, 16 and 9 of the 20, 17 and 19 labelled pairs across the three K562 CRISPRa seeds, and 7, 6 and 7 of 8, 7 and 7 for the K562 CRISPRi screen. In the three unseen-gene strata, PING, GEARS, Scouter and AttentionPert are scored on the conditions all four cover (a gene with no embedding drops at most one condition per seed), and the strong- and weak-effect halves of the unseen-single stratum are defined once, from the observed response, and shared by every method. scFoundation-GEARS runs on its own split and gene panel; in every seed its held-out conditions include each common set in full, so it is scored on the same conditions.

### Supplementary dataset

The K562 CRISPRi screen (2) is analyzed with the same pipeline, tasks, and scoring as the two primary datasets in the main text (9 gene programs, chosen and fit by the same rule and gene weighting; Methods). Each of its prediction tasks holds only 6 to 19 held-out conditions per seed, too few to rank methods reliably, so it is reported here as a replication. Results follow the main text's task order.

**K562 CRISPRi screen.** The K562 CRISPRi screen comprises 79 usable conditions (one control, 41 single-gene, and 37 double-gene conditions; 37,238 cells), with seeds 7, 10, and 15 (Methods). Under GEARS's standard split each seed's training set holds 27 single-gene and 15–17 double-gene conditions, its validation set 3 and 3–6, and its test set 11 and 16–19.

**Pairs from only singles.** In the all-pairs setting (main-text Section **??**) all 41 single-gene conditions are available for training and the test set is each seed's held-out double-gene pool (16, 19, and 17 conditions). PING (Moment) and the additive baseline share a direction by construction and attain the best cosine (0.862); they differ only in magnitude (RRMSE 0.752, the best of any method, and 0.805). PING (EB) is just behind (cosine 0.860, RRMSE 0.784). Every other method is far behind: scGen attains cosine 0.486 (RRMSE 0.874), GEARS, retrained with zero double-gene training conditions as on the K562 CRISPRa screen, 0.661 (RRMSE 1.525), and CIPHER's logcp10k and PFlog variants 0.093 and 0.103 (RRMSE 0.992 and 1.010). For reference, GEARS trained on its standard split, which does include double-gene conditions, attains a higher cosine on the same held-out pool (0.706) and a worse RRMSE (2.375), so on this dataset withholding double-gene training data costs GEARS some direction and improves its magnitude calibration (Supplemental Figure S11; Supplemental Table S12; per-seed detail in Supplemental Table S13; every method's own case study in Supplemental Figure S18).

**Pairs from known singles, some doubles.** For pairs of individually profiled genes (main-text Section **??**), 7, 6, and 7 held-out pairs per seed have both genes' single-gene conditions in the training split, with 15–17 double-gene training pairs per seed. PING's pair model (the same as for the K562 CRISPRa screen and for drug pairs) attains the best RRMSE of any method (0.496) at a lower cosine (0.787), and the additive baseline the highest cosine (0.865, RRMSE 0.832). Scouter is the closest of the other methods on magnitude (cosine 0.729, RRMSE 0.592); the rest are far behind on magnitude or on both metrics: GEARS (0.743, 2.036), scGen (0.501, 0.890), SAMS-VAE (0.384, 1.918), and CIPHER's PFlog (0.085, 1.050) and logcp10k (0.038, 1.006) variants. PING is also far cheaper to fit than the deep-learning baselines here: about three seconds, against Scouter's $\sim$10 minutes and GEARS's $\sim$2.2 hours, both on a GPU. With only 6–7 held-out pairs per seed, this ranking is worth noting rather than treating as decisive (Supplemental Figures S12 and S16; Supplemental Tables S10 and S11).

**Unseen gene, single response.** Unseen-gene prediction (main-text Section **??**) holds out 11 of the 41 perturbed genes in every seed (against 27 in training and 3 in validation); PING, GEARS, and Scouter are scored on identical held-out genes. No method reaches viability: Scouter attains the highest mean cosine similarity and the best RRMSE (0.543, 0.822), ahead of GEARS on direction (0.430; RRMSE 1.056) and of PING on magnitude (0.928, cosine 0.308) (Supplemental Figure S13). Splitting by held-out gene effect size (Supplemental Figure S14; 6 strong-effect and 5 weak-effect genes per seed), all three methods are more accurate on strong-effect genes than weak-effect ones by cosine similarity (GEARS 0.568 vs. 0.264; Scouter 0.691 vs. 0.365; PING 0.352 vs. 0.275) and degrade sharply on weak-effect genes by RRMSE (GEARS: strong-effect RRMSE 0.946 vs. weak-effect 5.437; Scouter: 0.798 vs. 1.947; PING: 0.904 vs. 1.955) (every method's own case study: Supplemental Figure S17).

**Unseen gene with a known partner.** GEARS attains the highest mean cosine similarity (0.692; $n = 8$, 12, and 10 held-out pairs across the three seeds) at an RRMSE of 2.624, ahead of PING's cosine (0.659), and Scouter the best RRMSE (0.924, cosine 0.618), ahead of PING's (0.993); both are barely better than the zero baseline on magnitude on this stratum (Supplemental Figure S15). This screen's 41-gene, bipartite design leaves no held-out pairs with both genes unseen at the seeds used (Methods), so the both-unknown scenario arises only on the K562 CRISPRa screen.

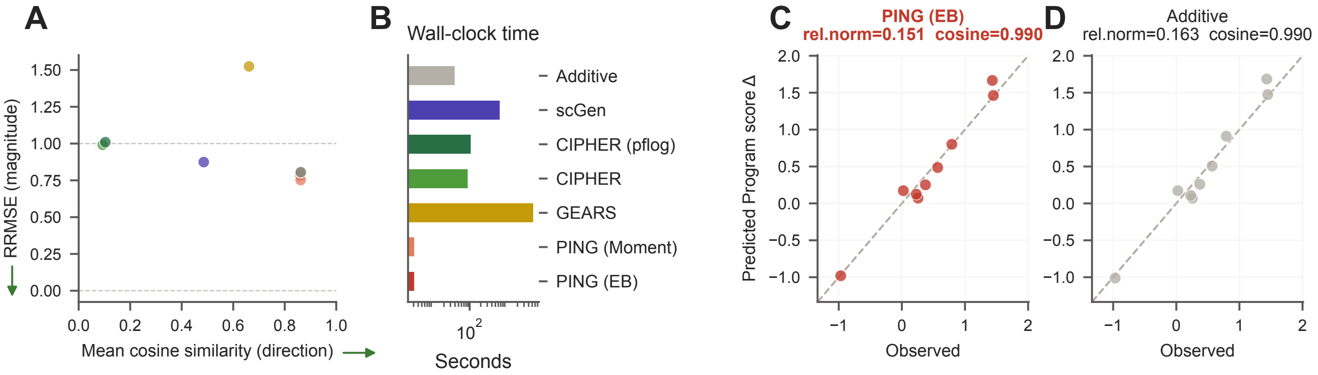


**Supplemental Figure S11. Genetic all-pairs setting on the K562 CRISPRi screen.** The K562 CRISPRi screen analogue of main-text Figure **??** (zero double-gene training conditions, every single-gene effect disclosed, scored on each seed's full held-out double-gene pool of the standard split). **(A)** Mean cosine similarity versus RRMSE, 3-seed means (Supplemental Table S12). **(B)** Wall-clock training time per seed (log scale); the bar colours identify the methods in **(A)**. **(C)** PING (EB) predicted vs. observed program-score responses for a representative held-out pair. **(D)** Additive baseline for the same pair, annotated with its relative residual norm and cosine.

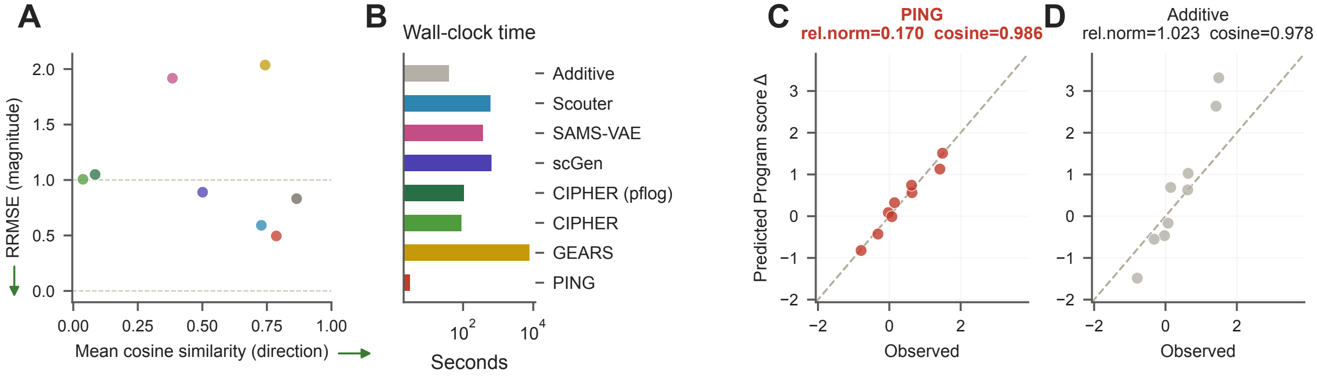


**Supplemental Figure S12. K562 CRISPRi screen: double-knockdown prediction, both constituent genes’ single-knockdown effects seen in training, only the specific pairing held out – the K562 CRISPRi screen analogue of main-text Figure ??. (A)** Mean cosine similarity versus RRMSE across three seeds (7, 10, 15), per method. **(B)** Wall-clock training time (log scale); the bar colours identify the methods in **(A)**. **(C–D)** Predicted vs. observed program-score responses on a representative held-out pair, for PING and the additive baseline. Every method here has real single-gene information for both constituent genes, so SAMS-VAE is included alongside CIPHER and scGen. Only 6–7 pairs are held out per seed on this stratum, worth keeping in mind when reading the ranking.

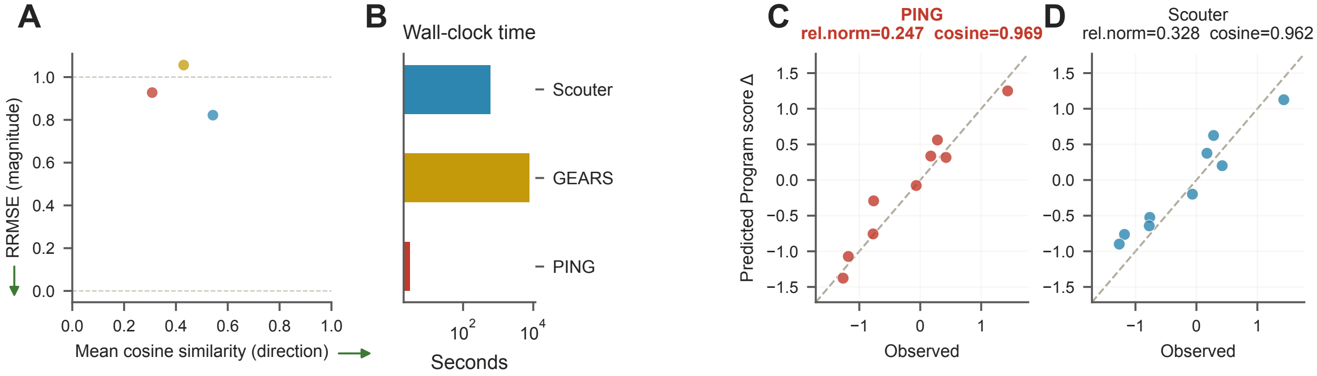


**Supplemental Figure S13. K562 CRISPRi screen unseen-gene prediction, the genetic analog of new-drug prediction. (A)** Mean cosine similarity versus RRMSE across three seeds (7, 10, 15), per method. **(B)** Wall-clock training time (log scale); the bar colours identify the methods in **(A)**. **(C–D)** Predicted vs. observed program-score responses on a held-out gene never seen in any perturbation during training, for PING and Scouter, annotated with relative residual norm and cosine. PING, GEARS, and Scouter only – CIPHER, scGen, and SAMS-VAE are excluded for the same reason as in main-text Figure **??**.

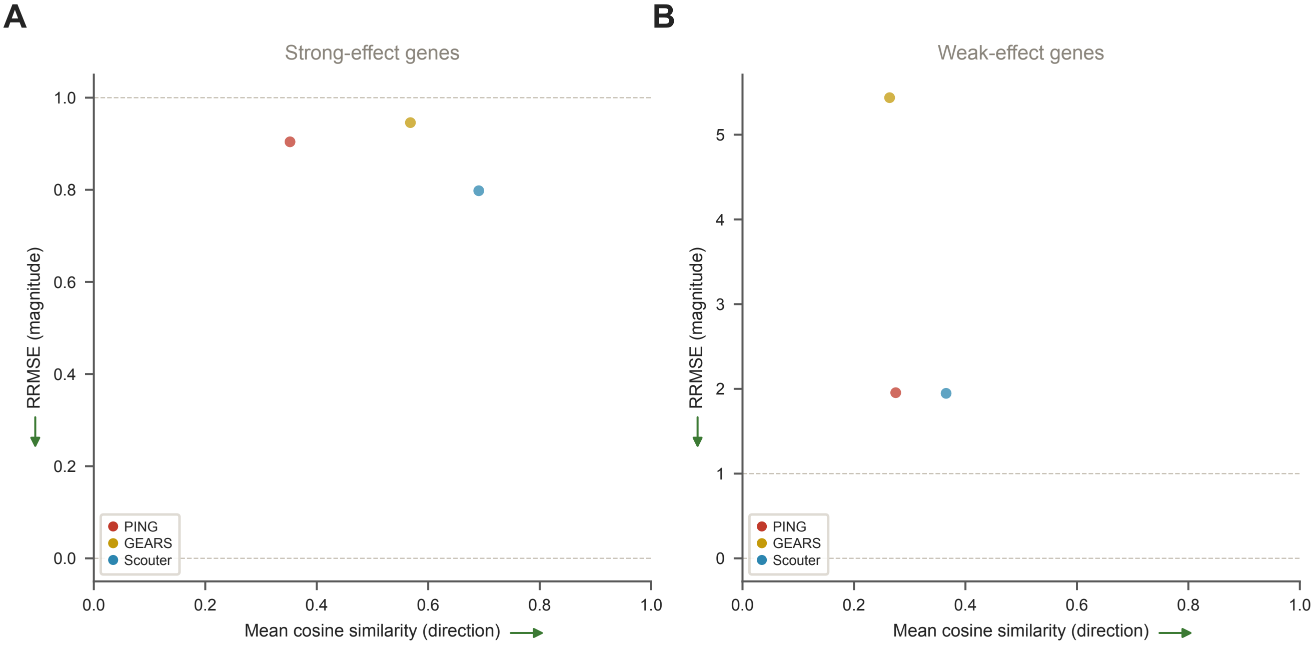


**Supplemental Figure S14. K562 CRISPRi screen unseen-gene prediction, stratified by held-out gene effect size – the K562 CRISPRi screen analogue of main-text Figure ??.** Mean cosine similarity vs. RRMSE (three-seed means) for PING, GEARS, and Scouter, splitting the held-out genes at the median observed-response norm into **(A)** a strong-effect half (6 genes per seed) and **(B)** a weak-effect half (5 genes per seed).

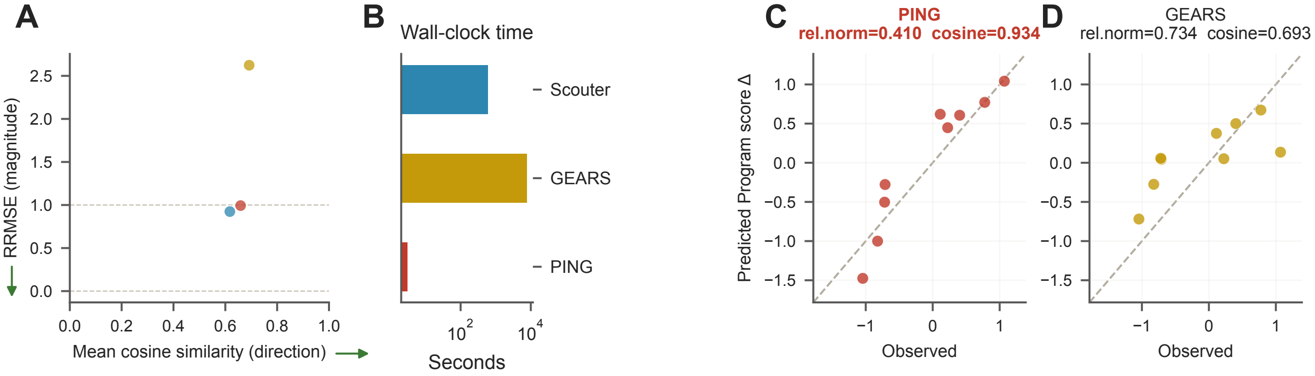


**Supplemental Figure S15. K562 CRISPRi screen double-knockdown prediction, held-out gene with a known partner (Scenario B).** **(A)** Mean cosine similarity versus RRMSE across three seeds (7, 10, 15), per method. **(B)** Wall-clock training time (log scale); the bar colours identify the methods in **(A)**. **(C–D)** Predicted vs. observed program-score responses on a representative held-out pair, for PING and GEARS. Only PING, GEARS, and Scouter are compared; CIPHER, scGen, and SAMS-VAE are excluded for the same reason as in main-text Figure **??**.

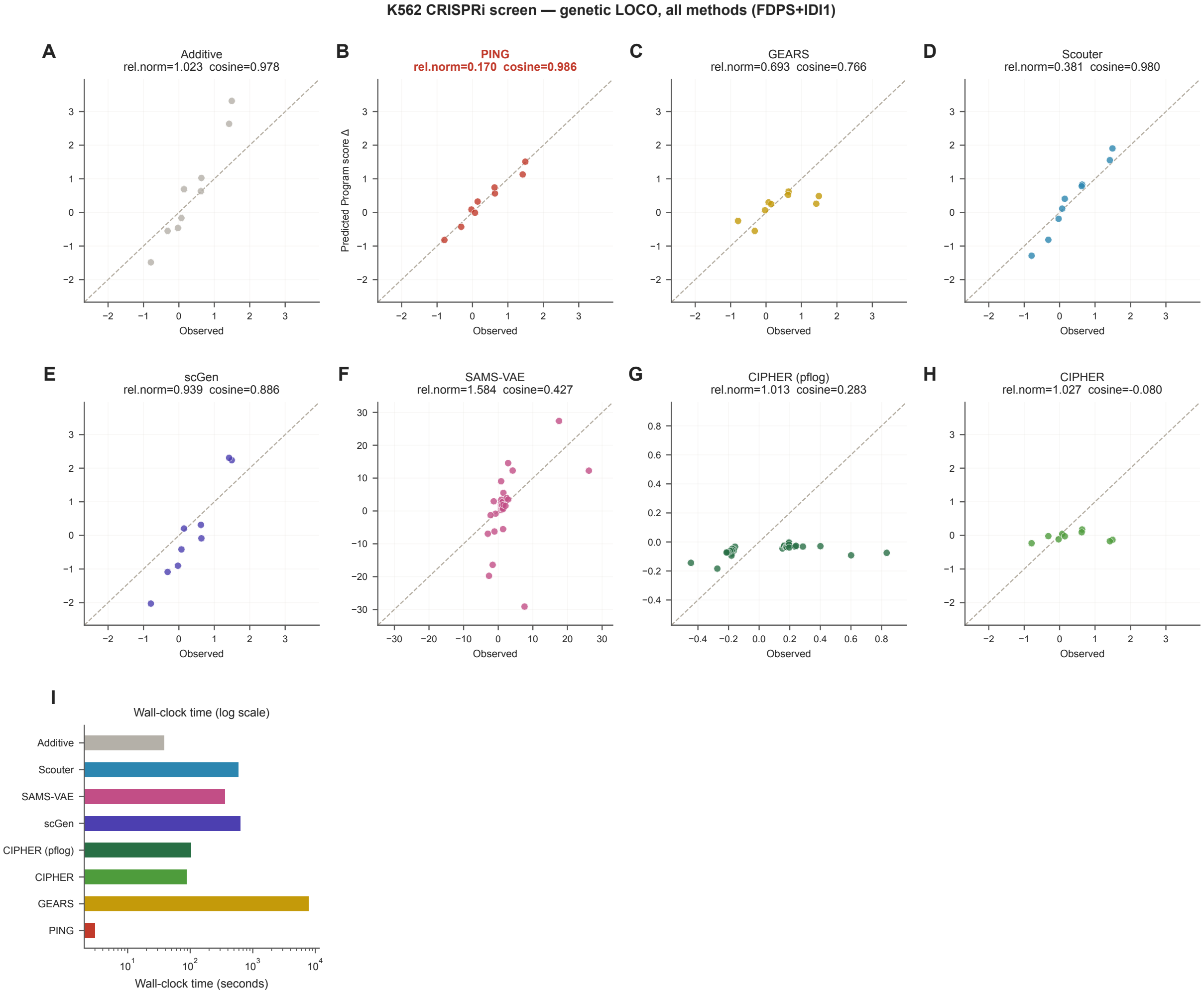


**Supplemental Figure S16. K562 CRISPRi screen, pairs of individually profiled genes: all eight methods.** Companion to Supplemental Figure S12, showing every method's case-study panel for the same held-out pair, each annotated with its relative residual norm and cosine. **(A–H)** Predicted vs. observed responses for Additive, PING, GEARS, Scouter, scGen, SAMS-VAE, CIPHER (PFlog), and CIPHER (logcp10k), each in the response space in which it is scored (program space, except CIPHER (PFlog) and SAMS-VAE in native gene space; Methods). **(I)** Wall-clock training time per seed (log scale).

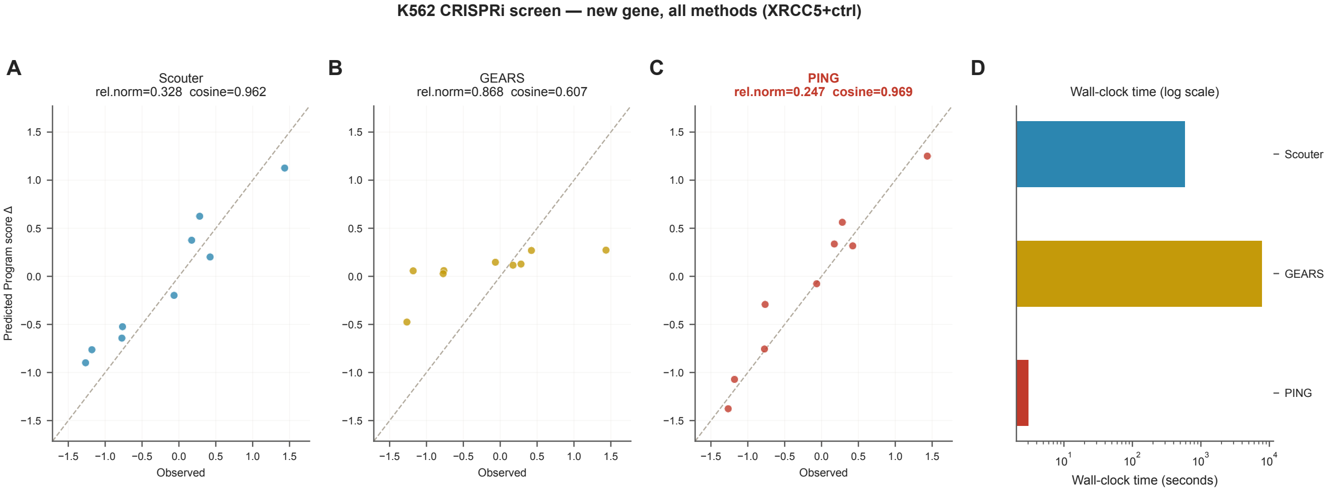


**Supplemental Figure S17. K562 CRISPRi screen unseen-gene prediction: all three methods.** Companion to Supplemental Figure S13, showing every method's case-study panel for the same held-out gene, each annotated with its relative residual norm and cosine. **(A–C)** Predicted vs. observed program-score responses for Scouter, GEARS, and PING. **(D)** Wall-clock training time per seed (log scale).

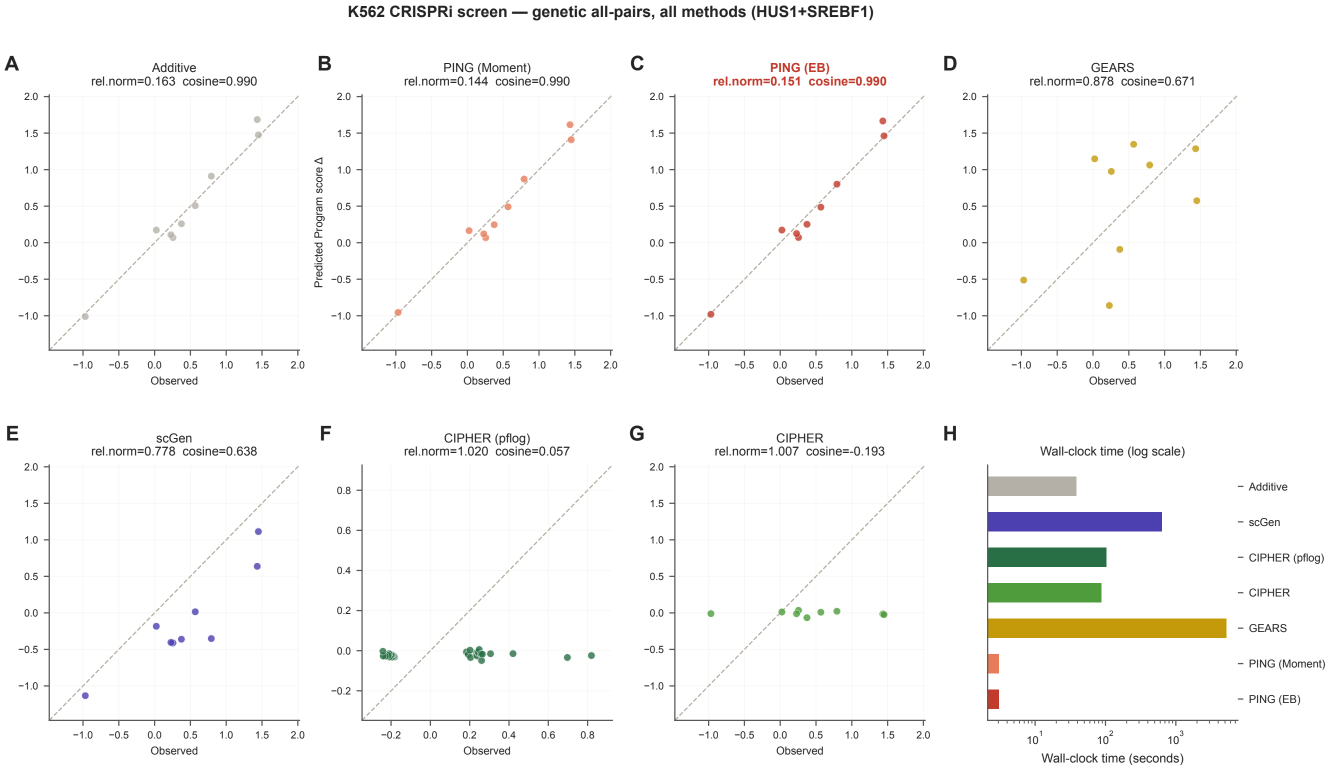



**Supplemental Figure S18. K562 CRISPRi screen, pairs from only singles: all seven methods.** Companion to Supplemental Figure S11, showing every method’s case-study panel for the same held-out pair, each annotated with its relative residual norm and cosine. **(A–G)** Predicted vs. observed responses for Additive, PING (Moment), PING (EB), GEARS, scGen, CIPHER (PFlog), and CIPHER (logcp10k), each in the response space in which it is scored (program space, except CIPHER (PFlog) in its native gene space; Methods). **(H)** Wall-clock training time per seed (log scale).

**Supplemental Table S1. PBMC all-pairs drug-pair prediction.** All benchmarked methods on 65 held-out double-perturbation conditions (mean across three seeds). Bold indicates best value per column. All non-PING methods are gene-space-trained then projected into PING's program space for scoring (Methods). Every method here, including both PING variants and the additive baseline, is scored against one shared canonical observed response rather than a separately-derived per-method estimate (Methods). Wall-clock is measured training time per seed.

| Method | Mean cosine | RMSE | RRMSE | Wall-clock |
|---|---|---|---|---|
| PING (EB) | **0.864** | 0.549 | 0.507 | 0.4s |
| PING (Moment) | 0.857 | **0.539** | **0.494** | 2.9s |
| Additive baseline | 0.857 | 0.593 | 0.551 | 2.9s |
| scGen | 0.801 | 0.608 | 0.558 | 1.2m |
| biolord | 0.801 | 0.632 | 0.617 | 1.5m |
| CellOT | 0.785 | 0.764 | 0.676 | 6.5h |
| scVIDR | 0.752 | 0.709 | 0.674 | 5.1m |
| CPA | 0.730 | 0.810 | 0.703 | 4.9m |
| PerturbNet | 0.711 | 0.740 | 0.713 | 18.7m |
| chemCPA | 0.608 | 0.906 | 0.826 | 2.5m |
| CellFlow | 0.519 | 1.023 | 0.928 | 5.2m |

**Supplemental Table S2. PBMC leave-one-combination-out (LOCO) prediction.** All LOCO-capable methods on 65 held-out drug pairs (mean across three seeds). PING is the pair model fit on the 64 retained pairs (Methods); the additive baseline is the plain sum of the two single-drug effects, scored on the same LOCO folds and using none of the retained pairs. The two come from one run and share its measured time. Bold indicates best value per column. As in Supplemental Table S1, PING is scored against the same shared observed response as every other method here, the expected matched response (Methods). Wall-clock is measured training time per seed; the three deep baselines were trained on a GPU.

| Method | Mean cosine | RMSE | RRMSE | Wall-clock |
|---|---|---|---|---|
| PING | **0.927** | **0.344** | **0.311** | 26.2s |
| Additive baseline | 0.857 | 0.593 | 0.551 | 26.2s |
| biolord | 0.913 | 0.395 | 0.446 | 3.2h |
| PerturbNet | 0.872 | 0.451 | 0.512 | 8.0h |
| CellFlow | 0.643 | 0.825 | 0.758 | 2.1h |

**Supplemental Table S3. Hyperparameters of PING's pair model.** Each fit on all pairs whose two single perturbations are profiled (Methods): the typical retention; the prior variances of a perturbation's fractional change along its own effect ($\lambda_{\parallel}$) and of its orthogonal correction relative to a typical single effect ($\lambda_{\perp}$), both relative to the unexplained variance $\sigma^2$; $\sigma^2$ relative to the median measurement variance of a training pair; and $\rho$, how the unexplained variance grows with a pair's additive size. On the K562 CRISPRa screen $\sigma^2$ reaches its numerical upper bound; the fit depends on the variances only through the ratios shown. Under leave-one-combination-out each fold re-chooses them.

| Dataset | Pairs | Typical retention | $\lambda_{\parallel}/\sigma^2$ | $\lambda_{\perp}/\sigma^2$ | $\sigma^2$ / measurement variance | $\rho$ |
|---|---|---|---|---|---|---|
| PBMC | 65 | 0.616 | 169 | 16.6 | 0.192 | 1.00 |
| K562 CRISPRa | 130 | 0.977 | 0.069 | 0.375 | $8.3 \times 10^5$ | 0.47 |
| K562 CRISPRi | 37 | 0.731 | 2.97 | 5.86 | 1.56 | 0.00 |


1. Jialong Jiang, Sisi Chen, Tiffany Tsou, Christopher S. McGinnis, Tahmineh Khazaei, Qin Zhu, Jong H. Park, Inna-Marie Strazhnik, Jost Vielmetter, Yingying Gong, John Hanna, Eric D. Chow, David A. Sivak, Zev J. Gartner, and Matt Thomson. D-SPIN constructs regulatory network models from scRNA-seq that reveal organizing principles of perturbation response. *Cell*, page S0092867426004630, May 2026. ISSN 00928674. doi: 10.1016/j.cell.2026.04.028.
2. Joseph M. Replogle, Thomas M. Norman, Albert Xu, Jeffrey A. Hussmann, Jin Chen, J. Zachery Cogan, Elliott J. Meer, Jessica M. Terry, Daniel P. Riordan, Niranjan Srinivas, Ian T. Fiddes, Joseph G. Arthur, Luigi J. Alvarado, Katherine A. Pfeiffer, Tarjei S. Mikkelsen, Jonathan S. Weissman, and Britt Adamson. Combinatorial single-cell CRISPR screens by direct guide RNA capture and targeted sequencing. *Nature Biotechnology*, 38(8):954–961, August 2020. ISSN 1546-1696. doi: 10.1038/s41587-020-0470-y.
3. A. Sina Booeshaghi, Ingileif B. Hallgrímsdóttir, Ángel Gálvez-Merchán, and Lior Pachter. Normalization for sampled count data, May 2022. Pages: 2022.05.06.490859.

**Supplemental Table S4. K562 CRISPRa screen, pairs of individually profiled genes (mean across 3 seeds).** All ten methods of Figure **??** on held-out doubles whose two genes were each profiled alone in training (main-text Section **??**). Every method is scored on the identical pairs in each seed ($N = 15, 16, 9$; Supplementary Methods). PING uses its pair model, the same as for drug pairs (Methods). CIPHER, scGen and SAMS-VAE are calibrated on every single-gene profile regardless of split, which on this stratum matches the other methods' information (Methods). CIPHER (logcp10k), scGen, the additive baseline, GEARS and Scouter are projected into PING's program space and scored against the shared observed response; scFoundation-GEARS, AttentionPert, SAMS-VAE and CIPHER (PFlog) are scored in their native response spaces (Methods). MSE and Pearson metrics are omitted because they are comparable only within one response space. Per-seed values are in Supplemental Table S7. Wall-clock is measured training time per seed.

| Method | Mean cosine | RRMSE | Wall-clock |
|---|---:|---:|---:|
| PING | 0.970 | 0.366 | 4.6s |
| Additive baseline | 0.972 | 0.533 | 2.1m |
| GEARS | 0.633 | 1.096 | 5.0h |
| CIPHER (logcp10k) | 0.541 | 0.840 | 4.1m |
| CIPHER (PFlog) | 0.618 | 0.784 | 6.1m |
| scGen | 0.855 | 0.696 | 20.8m |
| scFoundation-GEARS | 0.303 | 2.160 | 139.0h |
| Scouter | 0.949 | 0.390 | 45.1m |
| AttentionPert | 0.724 | 0.717 | 2.7h |
| SAMS-VAE | 0.418 | 1.141 | 16.9m |

**Supplemental Table S5. PBMC dosage-interaction model comparison (overall, 55 held-out combination-dosage conditions).** Permutation $p < 0.0001$ for mean cosine and for global $R^2$ in every row. The median relative residual norm over the 55 combinations is 0.281 for D-SPIN (unscaled), against 0.273 for the beta-scaled reading and 0.287 for PING. The two “D-SPIN” rows are D-SPIN's model, reimplemented under both textual readings of their interaction term (beta-scaled vs. unscaled; the two readings come from an inconsistency between D-SPIN's narrative and STAR Methods equations, unresolved by their public code release – Supplementary Methods). “PING (no dose kernel)” is PING's pair model with independent per-dose corrections, as for drug pairs; “PING” correlates each drug's corrections across its doses (Methods). Per-grid breakdown for the three headline models (additive baseline, D-SPIN in the beta-scaled reading, PING) is in the main text, Table **??**; without the dose kernel PING attains cosine 0.953 and RRMSE 0.271 on Dasatinib–Halcinonide and 0.954 and 0.294 on Motolimod–Tacrolimus. See Supplemental Table S6 for accuracy versus the number of training combinations, a separate ablation.

| Model | Cond. | Mean cosine | RRMSE | Global $R^2$ |
|---|---:|---:|---:|---:|
| Additive baseline | 55 | 0.776 | 0.869 | 0.070 |
| D-SPIN ($\beta$-scaled) | 55 | **0.959** | **0.257** | **0.919** |
| D-SPIN (unscaled) | 55 | 0.949 | 0.278 | 0.905 |
| PING (no dose kernel) | 55 | 0.953 | 0.279 | 0.904 |
| PING | 55 | 0.954 | 0.283 | 0.901 |

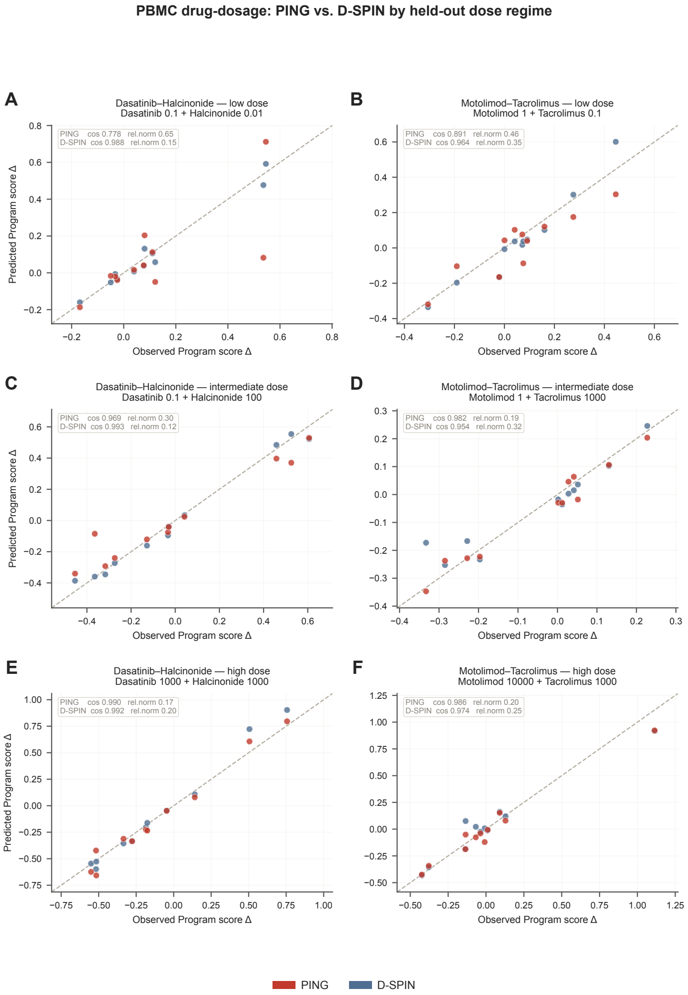


**Supplemental Figure S19. PBMC drug-dosage combination prediction — PING vs. D-SPIN by held-out dose regime.** Predicted vs. observed program-score responses for PING and D-SPIN on individual held-out combination-dose conditions under leave-one-combination-out cross-validation, one low-, one intermediate-, and one high-dose condition per grid: Dasatinib–Halcinonide **(A, C, E)** and Motolimod–Tacrolimus **(B, D, F)**. Each panel is annotated with both models’ cosine and relative residual norm on that condition. The model comparison over all held-out conditions is in Supplemental Table S5.

**Supplemental Table S6. PBMC dosage: accuracy versus number of training combinations**, reproducing D-SPIN’s ablation (their Fig. 7H) and extending it to PING’s pair model and to larger training sets ($n = 10, 15, 20$; theirs stops at $n = 3$). “D-SPIN” is their model, reimplemented in the beta-scaled reading (Supplementary Methods). “Random” rows average 200 randomly drawn $n$-combination training sets, each scored on its own held-out combinations (Supplementary Methods). At $n = 1$ each grid has only 30 (Dasatinib–Halcinonide) or 25 (Motolimod–Tacrolimus) possible training sets, so every one is evaluated once (“exhaustive”). “Saturating dose” is D-SPIN’s own single-combination choice, both doses at their highest profiled value, reported as a single point; D-SPIN’s values there are bolded because their headline claim concerns that point. With few training combinations D-SPIN’s per-program interaction term is underdetermined, and a few badly overfit draws dominate its pooled RRMSE and global $R^2$ (given in scientific notation where large); Supplemental Figure S20 shows how this resolves as $n$ grows.

| Grid | $n$ train (selection) | Draws | Model | Mean cosine | Global $R^2$ | RRMSE |
|---|---|---:|---|---:|---:|---:|
| Dasatinib–Halcinonide | 0 (fixed) | 1 | Additive baseline | 0.792 | $-0.827$ | 0.835 |
| | | | D-SPIN | 0.788 | $-0.782$ | 0.825 |
| | | | PING | 0.792 | $-0.827$ | 0.835 |
| | 1, exhaustive | 30 | Additive baseline | 0.792 | $-0.831$ | 0.835 |
| | | | D-SPIN | 0.651 | $-4.56 \times 10^{18}$ | $2.33 \times 10^{8}$ |
| | | | PING | 0.810 | 0.054 | 0.600 |
| | 1, saturating dose | 1 | Additive baseline | 0.791 | $-0.813$ | 0.838 |
| | | | D-SPIN | **0.775** | $\mathbf{-0.526}$ | **0.769** |
| | | | PING | 0.811 | 0.044 | 0.609 |
| | 3, random | 200 | Additive baseline | 0.792 | $-0.834$ | 0.835 |
| | | | D-SPIN | 0.808 | $-3.42 \times 10^{19}$ | $2.46 \times 10^{8}$ |
| | | | PING | 0.865 | 0.331 | 0.494 |
| | 10, random | 200 | Additive baseline | 0.790 | $-0.925$ | 0.837 |
| | | | D-SPIN | 0.944 | $-5{,}395$ | 5.848 |
| | | | PING | 0.930 | 0.648 | 0.349 |
| | 15, random | 200 | Additive baseline | 0.790 | $-0.920$ | 0.839 |
| | | | D-SPIN | 0.974 | 0.824 | 0.239 |
| | | | PING | 0.945 | 0.739 | 0.304 |
| | 20, random | 200 | Additive baseline | 0.791 | $-1.092$ | 0.833 |
| | | | D-SPIN | 0.977 | 0.858 | 0.213 |
| | | | PING | 0.956 | 0.761 | 0.277 |
| Motolimod–Tacrolimus | 0 (fixed) | 1 | Additive baseline | 0.757 | $-1.298$ | 0.931 |
| | | | D-SPIN | 0.745 | $-1.162$ | 0.903 |
| | | | PING | 0.757 | $-1.298$ | 0.931 |
| | 1, exhaustive | 25 | Additive baseline | 0.757 | $-1.303$ | 0.932 |
| | | | D-SPIN | 0.493 | $-5.62 \times 10^{11}$ | $1.60 \times 10^{5}$ |
| | | | PING | 0.811 | 0.138 | 0.567 |
| | 1, saturating dose | 1 | Additive baseline | 0.751 | $-1.382$ | 0.960 |
| | | | D-SPIN | **0.905** | **0.511** | **0.435** |
| | | | PING | 0.790 | $-0.274$ | 0.702 |
| | 3, random | 200 | Additive baseline | 0.756 | $-1.308$ | 0.931 |
| | | | D-SPIN | 0.760 | $-6.14 \times 10^{18}$ | $1.58 \times 10^{8}$ |
| | | | PING | 0.868 | 0.389 | 0.472 |
| | 10, random | 200 | Additive baseline | 0.758 | $-1.393$ | 0.937 |
| | | | D-SPIN | 0.907 | $-3.94 \times 10^{5}$ | 32.72 |
| | | | PING | 0.917 | 0.596 | 0.381 |
| | 15, random | 200 | Additive baseline | 0.758 | $-1.485$ | 0.946 |
| | | | D-SPIN | 0.925 | $-5.976$ | 0.474 |
| | | | PING | 0.934 | 0.664 | 0.343 |
| | 20, random | 200 | Additive baseline | 0.755 | $-2.200$ | 0.973 |
| | | | D-SPIN | 0.931 | 0.539 | 0.357 |
| | | | PING | 0.944 | 0.633 | 0.325 |

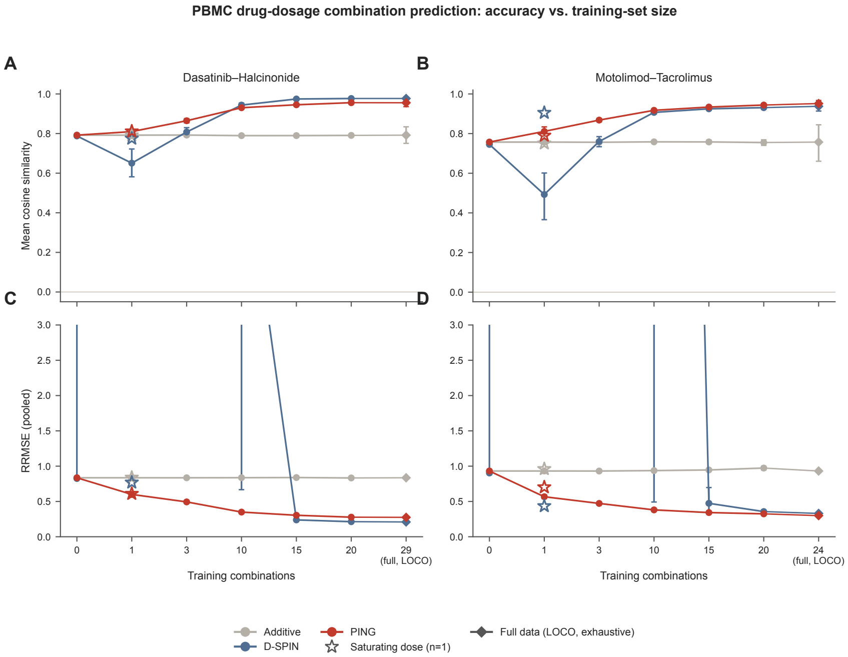


**Supplemental Figure S20. PBMC dosage: accuracy versus number of training combinations**, plotting Supplemental Table S6's mean cosine and pooled RRMSE directly against training-set size (error bars: bootstrap 95% CI; exhaustive at $n{=}1$, pooled over 200 random draws at every other sweep size), for both dose grids – Dasatinib–Halcinonide (**A, C**) and Motolimod–Tacrolimus (**B, D**). **(A, B)** Mean cosine similarity, linear $[0, 1]$ axis. **(C, D)** Pooled RRMSE, on a linear axis clipped at 3; D-SPIN's values beyond it (up to $\sim 10^8$ at $n \leq 3$) are given in the table, alongside the additive baseline's and PING's values, which stay below 1 across the whole range – global $R^2$ is not plotted here (it can swing an equally extreme range but through negative territory, awkward on one shared log axis with RRMSE; see the table for those values). D-SPIN and PING are scored against the same control-relative-response target throughout this figure (Methods), so their RRMSE magnitudes are directly comparable here, unlike a cross-pipeline comparison against another paper's separately-normalized numbers. Unfilled stars mark each model at D-SPIN's specific “saturating dose” choice of single training combination at $n{=}1$; D-SPIN's is far better than its exhaustive-$n{=}1$ average in both grids on every metric. The rightmost point (diamond marker) is the main-text leave-one-combination-out evaluation itself (Table **??**), plotted at $n =$ grid combination count $-1$: exhaustively enumerating every size-$(n{-}1)$ leave-one-out subset of an $n$-condition grid is identical to LOCO, since there are exactly $n$ such subsets (one per held-out condition) – so this is the exact value the sweep converges to at that training size, not a rough full-data stand-in. The wider $n = 10, 15, 20$ range shows that D-SPIN's low-$n$ RRMSE collapse resolves gradually rather than in one jump to its full-data value. PING's RRMSE falls steadily with $n$ on both grids and stays below D-SPIN's at every size from $n{=}1$ to $n{=}10$; D-SPIN's fit has stabilized by $n{=}15$ on Dasatinib–Halcinonide (RRMSE 0.239 against PING's 0.304, and 0.213 against 0.277 at $n{=}20$) and by $n{=}20$ on Motolimod–Tacrolimus (0.357 against PING's 0.325). D-SPIN's saturating-dose point beats PING's on Motolimod–Tacrolimus (RRMSE 0.435 vs. 0.702) but not on Dasatinib–Halcinonide (0.769 vs. 0.609): on the former a single, well-chosen training combination informs D-SPIN's per-program interaction term more than it informs PING's per-dose corrections, of which it constrains only two. Training sizes are evenly spaced on the x-axis, not linear in $n$ (which would compress the sweep's points into an unreadable sliver).

**Supplemental Table S7. K562 CRISPRa screen per-seed results, pairs of individually profiled genes.** Per-seed values underlying Supplemental Table S4. $N$ is the number of held-out pairs scored; every method is scored on the identical pairs (Supplementary Methods).

| Method | Seed | $N$ | Mean cosine | RRMSE |
|---|---|---|---|---|
| PING | 1 | 15 | 0.964 | 0.424 |
| PING | 2 | 16 | 0.973 | 0.371 |
| PING | 3 | 9 | 0.974 | 0.302 |
| Additive baseline | 1 | 15 | 0.968 | 0.633 |
| Additive baseline | 2 | 16 | 0.970 | 0.396 |
| Additive baseline | 3 | 9 | 0.976 | 0.568 |
| GEARS | 1 | 15 | 0.683 | 0.882 |
| GEARS | 2 | 16 | 0.633 | 1.027 |
| GEARS | 3 | 9 | 0.584 | 1.380 |
| CIPHER (logcp10k) | 1 | 15 | 0.618 | 0.763 |
| CIPHER (logcp10k) | 2 | 16 | 0.502 | 0.788 |
| CIPHER (logcp10k) | 3 | 9 | 0.504 | 0.970 |
| CIPHER (PFlog) | 1 | 15 | 0.722 | 0.688 |
| CIPHER (PFlog) | 2 | 16 | 0.644 | 0.709 |
| CIPHER (PFlog) | 3 | 9 | 0.488 | 0.954 |
| scGen | 1 | 15 | 0.853 | 0.659 |
| scGen | 2 | 16 | 0.897 | 0.636 |
| scGen | 3 | 9 | 0.814 | 0.794 |
| scFoundation-GEARS | 1 | 15 | 0.136 | 1.556 |
| scFoundation-GEARS | 2 | 16 | 0.624 | 0.920 |
| scFoundation-GEARS | 3 | 9 | 0.149 | 4.005 |
| Scouter | 1 | 15 | 0.957 | 0.473 |
| Scouter | 2 | 16 | 0.942 | 0.399 |
| Scouter | 3 | 9 | 0.948 | 0.298 |
| AttentionPert | 1 | 15 | 0.730 | 0.695 |
| AttentionPert | 2 | 16 | 0.740 | 0.696 |
| AttentionPert | 3 | 9 | 0.700 | 0.759 |
| SAMS-VAE | 1 | 15 | 0.435 | 1.155 |
| SAMS-VAE | 2 | 16 | 0.427 | 1.026 |
| SAMS-VAE | 3 | 9 | 0.392 | 1.242 |

**Supplemental Table S8. K562 CRISPRa screen, pairs from only singles: no double-gene condition in training, every single-gene effect disclosed.** Scored on each seed's full held-out double-gene pool of the standard split ($N = 73, 82, 74$), which no method here trains on; means across 3 seeds. The two standard-split rows are reference points: GEARS and PING trained on the standard split, which includes double-gene conditions, scored on the same pool (main-text Section **??**). GEARS (all-pairs) is GEARS retrained with every single-gene condition and the control in training and no doubles. The additive baseline and both PING rows sum a pair's two single-gene effects, drawn from every single-gene condition: PING (EB, all-pairs) sums empirical-Bayes-shrunk effects with no further correction, and PING (Moment, all-pairs) sums unshrunk effects and applies the moment scale (Methods); the two come from one run and share its measured time. CIPHER and scGen are not refit: their per-gene calibration uses every single-gene profile in every setting (Methods), which is this setting's premise. CIPHER's cell-count filter drops a few low-count perturbations ($N = 62, 73, 67$); scGen covers the full pool. Both GEARS rows, CIPHER (logcp10k), scGen and the additive baseline are projected into PING's program space before scoring; CIPHER (PFlog) is scored in its native gene space (Methods). Wall-clock is measured training time per seed.

| Method | Cosine | RRMSE | Wall-clock |
|---|---|---|---|
| GEARS (standard split) | 0.591 | 1.186 | 5.0h |
| PING (standard split) | 0.839 | 0.592 | 4.6s |
| GEARS (all-pairs) | 0.669 | 0.826 | 5.5h |
| Additive baseline (all-pairs) | 0.963 | 0.439 | 2.1m |
| PING (EB, all-pairs) | 0.962 | 0.436 | 7.7s |
| PING (Moment, all-pairs) | 0.963 | 0.408 | 7.7s |
| CIPHER (logcp10k) | 0.451 | 0.875 | 4.1m |
| CIPHER (PFlog) | 0.634 | 0.724 | 6.1m |
| scGen | 0.862 | 0.570 | 20.8m |

**Supplemental Table S9. K562 CRISPRa screen per-seed results, pairs from only singles.** Per-seed values underlying Supplemental Table S8 and Figure **??** (main-text Section **??**). $N$ is each seed's full held-out double-gene pool; CIPHER's cell-count filter drops a few low-count perturbations from it.

| Method | Seed | $N$ | Mean cosine | RRMSE |
|---|---|---|---|---|
| PING (EB, all-pairs) | 1 | 73 | 0.964 | 0.426 |
| PING (EB, all-pairs) | 2 | 82 | 0.961 | 0.416 |
| PING (EB, all-pairs) | 3 | 74 | 0.963 | 0.466 |
| PING (Moment, all-pairs) | 1 | 73 | 0.964 | 0.395 |
| PING (Moment, all-pairs) | 2 | 82 | 0.961 | 0.386 |
| PING (Moment, all-pairs) | 3 | 74 | 0.963 | 0.444 |
| Additive baseline (all-pairs) | 1 | 73 | 0.964 | 0.428 |
| Additive baseline (all-pairs) | 2 | 82 | 0.961 | 0.420 |
| Additive baseline (all-pairs) | 3 | 74 | 0.963 | 0.468 |
| GEARS (all-pairs) | 1 | 73 | 0.679 | 0.906 |
| GEARS (all-pairs) | 2 | 82 | 0.656 | 0.712 |
| GEARS (all-pairs) | 3 | 74 | 0.672 | 0.861 |
| CIPHER (logcp10k) | 1 | 62 | 0.462 | 0.833 |
| CIPHER (logcp10k) | 2 | 73 | 0.444 | 0.869 |
| CIPHER (logcp10k) | 3 | 67 | 0.446 | 0.922 |
| CIPHER (PFlog) | 1 | 62 | 0.606 | 0.707 |
| CIPHER (PFlog) | 2 | 73 | 0.648 | 0.724 |
| CIPHER (PFlog) | 3 | 67 | 0.648 | 0.742 |
| scGen | 1 | 73 | 0.867 | 0.536 |
| scGen | 2 | 82 | 0.854 | 0.545 |
| scGen | 3 | 74 | 0.865 | 0.628 |

**Supplemental Table S10. K562 CRISPRi screen, pairs of individually profiled genes, mean across 3 seeds.** The analogue of Supplemental Table S4: all eight methods on held-out doubles whose two genes were each profiled alone in training ($N = 7, 6, 7$ per seed, identical across methods; Supplementary Methods). PING uses its pair model, the same as for the K562 CRISPRa screen and for drug pairs (Methods). CIPHER, scGen and SAMS-VAE are calibrated on every single-gene profile regardless of split (Methods). PING, GEARS, Scouter, CIPHER (logcp10k), scGen and the additive baseline are scored in program space against the shared observed response; CIPHER (PFlog) and SAMS-VAE in their native gene space (Methods). Wall-clock is measured training time per seed; GEARS's is its GPU training time, two of its three seeds having been trained on CPU and excluded from the timing mean (accuracy is averaged over all three).

| Method | Cosine | RRMSE | Wall-clock |
|---|---|---|---|
| Additive baseline | 0.865 | 0.832 | 38.6s |
| PING | 0.787 | 0.496 | 3.0s |
| GEARS | 0.743 | 2.036 | 2.2h |
| scGen | 0.501 | 0.890 | 10.6m |
| Scouter | 0.729 | 0.592 | 9.8m |
| SAMS-VAE | 0.384 | 1.918 | 6.0m |
| CIPHER (PFlog) | 0.085 | 1.050 | 1.7m |
| CIPHER (logcp10k) | 0.038 | 1.006 | 1.5m |

**Supplemental Table S11. K562 CRISPRi screen per-seed results, pairs of individually profiled genes.** Per-seed values underlying Supplemental Table S10. $N$ is the number of held-out pairs scored, identical across methods (Supplementary Methods).

| Method | Seed | $N$ | Mean cosine | RRMSE |
|---|---|---|---|---|
| PING | 7 | 7 | 0.650 | 0.496 |
| PING | 10 | 6 | 0.855 | 0.468 |
| PING | 15 | 7 | 0.854 | 0.522 |
| Additive baseline | 7 | 7 | 0.834 | 0.884 |
| Additive baseline | 10 | 6 | 0.923 | 0.735 |
| Additive baseline | 15 | 7 | 0.838 | 0.876 |
| scGen | 7 | 7 | 0.287 | 0.964 |
| scGen | 10 | 6 | 0.741 | 0.735 |
| scGen | 15 | 7 | 0.475 | 0.971 |
| SAMS-VAE | 7 | 7 | 0.325 | 1.912 |
| SAMS-VAE | 10 | 6 | 0.349 | 2.256 |
| SAMS-VAE | 15 | 7 | 0.478 | 1.585 |
| GEARS | 7 | 7 | 0.709 | 0.736 |
| GEARS | 10 | 6 | 0.714 | 1.440 |
| GEARS | 15 | 7 | 0.807 | 3.933 |
| CIPHER (logcp10k) | 7 | 7 | 0.094 | 1.011 |
| CIPHER (logcp10k) | 10 | 6 | −0.012 | 1.000 |
| CIPHER (logcp10k) | 15 | 7 | 0.031 | 1.009 |
| Scouter | 7 | 7 | 0.434 | 0.738 |
| Scouter | 10 | 6 | 0.861 | 0.514 |
| Scouter | 15 | 7 | 0.891 | 0.522 |
| CIPHER (PFlog) | 7 | 7 | 0.181 | 1.066 |
| CIPHER (PFlog) | 10 | 6 | 0.010 | 1.025 |
| CIPHER (PFlog) | 15 | 7 | 0.063 | 1.058 |

**Supplemental Table S12. K562 CRISPRi screen, pairs from only singles: no double-gene condition in training, every single-gene effect disclosed.** The analogue of Supplemental Table S8, scored on each seed's full held-out double-gene pool of the standard split ($N = 16, 19, 17$); means across 3 seeds. The two standard-split rows are reference points: GEARS and PING trained on the standard split, which includes double-gene conditions, scored on the same pool; PING there uses the pair model with GO-extrapolated single effects for genes unseen in training (Methods). GEARS (all-pairs) is retrained with no double-gene conditions. PING (EB, all-pairs) and PING (Moment, all-pairs) sum a pair's two single-gene effects as in Supplemental Table S8 and share one measured time. CIPHER and scGen are not refit, as their calibration uses every single-gene profile in every setting (Methods). Wall-clock is measured training time per seed; GEARS (standard split)'s is its GPU training time, two of its three seeds having been trained on CPU and excluded from the timing mean (accuracy is averaged over all three).

| Method | Cosine | RRMSE | Wall-clock |
|---|---|---|---|
| GEARS (standard split) | 0.706 | 2.375 | 2.2h |
| PING (standard split) | 0.701 | 0.837 | 3.0s |
| GEARS (all-pairs) | 0.661 | 1.525 | 1.5h |
| Additive baseline (all-pairs) | 0.862 | 0.805 | 38.6s |
| PING (EB, all-pairs) | 0.860 | 0.784 | 3.1s |
| PING (Moment, all-pairs) | 0.862 | 0.752 | 3.1s |
| CIPHER (logcp10k) | 0.093 | 0.992 | 1.5m |
| CIPHER (PFlog) | 0.103 | 1.010 | 1.7m |
| scGen | 0.486 | 0.874 | 10.6m |

**Supplemental Table S13. K562 CRISPRi screen per-seed results, pairs from only singles.** Per-seed values underlying Supplemental Table S12 and Supplemental Figure S11. $N$ is each seed's full held-out double-gene pool, which on this screen contains no pair with both genes unseen (Methods); CIPHER's cell-count filter drops one condition at seed 7.

| Method | Seed | $N$ | Mean cosine | RRMSE |
|---|---|---|---|---|
| PING (EB, all-pairs) | 7 | 16 | 0.841 | 0.753 |
| PING (EB, all-pairs) | 10 | 19 | 0.865 | 0.711 |
| PING (EB, all-pairs) | 15 | 17 | 0.874 | 0.887 |
| PING (Moment, all-pairs) | 7 | 16 | 0.846 | 0.730 |
| PING (Moment, all-pairs) | 10 | 19 | 0.865 | 0.683 |
| PING (Moment, all-pairs) | 15 | 17 | 0.874 | 0.843 |
| GEARS (all-pairs) | 7 | 16 | 0.684 | 2.035 |
| GEARS (all-pairs) | 10 | 19 | 0.567 | 1.758 |
| GEARS (all-pairs) | 15 | 17 | 0.732 | 0.781 |
| CIPHER (logcp10k) | 7 | 15 | 0.152 | 0.978 |
| CIPHER (logcp10k) | 10 | 19 | 0.058 | 0.993 |
| CIPHER (logcp10k) | 15 | 17 | 0.070 | 1.004 |
| CIPHER (PFlog) | 7 | 15 | 0.227 | 0.955 |
| CIPHER (PFlog) | 10 | 19 | 0.030 | 1.019 |
| CIPHER (PFlog) | 15 | 17 | 0.053 | 1.054 |
| scGen | 7 | 16 | 0.474 | 0.879 |
| scGen | 10 | 19 | 0.527 | 0.782 |
| scGen | 15 | 17 | 0.455 | 0.962 |

**Supplemental Table S14. PING's sensitivity to expression normalization on the K562 CRISPRa screen: PFlog vs. log1p(CP10K).** PFlog (shifted-CLR) is PING's own intended normalization – unlike log1p(CP10K), which corrects only the overall per-cell scale, PFlog additionally removes residual sequencing-depth structure while preserving each gene's rank information and stabilizing technical variance, the combination of which Booeshaghi et al. (3) show PFlog is the only feature-relabeling-equivariant normalization to satisfy jointly (main text). This table compares PING fit under each normalization – log1p(CP10K) (logcp10k, the normalization used for every other benchmarked method in this paper, including Table S4, and so used for PING as well for cross-method comparability – main text) and PFlog – on the identical raw-count input and an identical split at every seed. Each normalization has its own program basis (9 programs under logcp10k, 7 under PFlog, each number chosen by the same rule), fit with the same gene weights and settings, and each PING fit is scored in its own basis's program space against its own observed response, so the table compares PING's accuracy under the two normalizations rather than one set of responses on a common scale. The both-genes-seen stratum uses PING's pair model (Methods) on the same pairs as Table S4 ($N = 15, 16, 9$), so its logcp10k column matches that table's PING row; the unseen-single stratum uses the GO-kernel extrapolation of single-gene effects, and the two unseen-pair strata the pair model with those extrapolated single effects, matching the main-text unseen-gene results. Means across 3 seeds (mean $N$ shown; the per-seed $N$ are identical between the two normalizations). PFlog, PING's intended normalization, has the better RRMSE in all four strata and the better cosine in three, by up to 0.07 in cosine and 0.10 in RRMSE; where both genes are seen the two agree (cosine 0.970 for both). The logcp10k numbers reported throughout the paper are therefore conservative for PING.

| | | logcp10k | | PFlog | |
|---|---|---|---|---|---|
| Stratum | $N$ | Cosine | RRMSE | Cosine | RRMSE |
| Both genes unseen | 8.7 | 0.692 | 0.796 | **0.761** | **0.693** |
| One gene unseen | 48.3 | 0.825 | 0.635 | **0.873** | **0.564** |
| Both genes seen | 13.3 | 0.970 | 0.366 | 0.970 | **0.364** |
| Unseen single gene | 25.7 | 0.652 | 0.864 | **0.722** | **0.781** |

**Supplemental Table S15. Settings held fixed in every analysis.** None of these was tuned per dataset or per task. D-SPIN's rows describe the reimplementation of its dose-response fit (Supplementary Methods).

| Step | Setting | Value |
| --- | --- | --- |
| Gene weights | Genes considered | Detected in at least as many cells as the median condition × cell-type group holds |
| | False-discovery rate | 5% (mirror-null test) |
| Program discovery | Number of programs | Smallest rank from 2 to 60 whose explained variance share in excess of the independent-genes reference is within one standard deviation over starts of the largest excess (Methods) |
| | Restarts | 100, keeping the fit with the most explained variance |
| | Iterations per restart | At most 500, stopping when no gene changes program |
| | Empty program | Re-seeded with the gene the other programs explain worst |
| | Per-gene scale | Standard deviation, floored at its 5th percentile over the genes considered |
| Precision $\Omega$ | Penalty selection | Graphical lasso, 5 folds of contiguous cells in input order (not shuffled); 4 penalties refined 4 times |
| | Fallback | Ledoit–Wolf covariance with a ridge of $10^{-6}$ times its median variance |
| Pair model | Hyperparameters | $\lambda_{\parallel}, \lambda_{\perp}, \sigma^2$ (log scale, within $[10^{-8}, 10^4]$) and $\rho \in [0, 1]$, minimizing the exact leave-one-pair-out squared error (L-BFGS with its exact gradient, three starts; Supplemental Table S3) |
| | Prior on $c_0$ | $c_0 - 1 \sim \mathcal{N}(0, 1)$ |
| | Measurement variance | Per-program sampling variances of the pair response plus posterior variances of the two shrunk singles, independent across programs, carried into the precision metric |
| | Dose-kernel length $\ell$ | $\{2, 1, 0.5, 0\}$ $\log_{10}$ units, by the same error |
| | Ties | Leave-one-pair-out errors within a relative $10^{-9}$ of the smallest are tied; the earlier start and the larger $\ell$ are kept |
| Kernel ridge | Penalty grid | 21 values, $\{1, 3\} \times 10^k$ from $10^{-6}$ to $10^4$, chosen per program by generalized cross-validation |
| | Drug descriptors | 512-bit Morgan fingerprints of radius 2, Tanimoto kernel |
| | Intercept choice | Exact leave-one-out refits with up to 100 training drugs; above that, the closed-form leave-one-out of one fit with the intercept held fixed |
| Shrinkage | Prior variance | Moment estimate per program, floored at zero |
| Permutation tests | Permutations | 10,000; $p$ is the fraction of null values at least the observed one (two-sided, on absolute values, for the co-variation comparison) |
| D-SPIN dose response | Zero dose | Entered as $10^{-6}$ before taking $\log_{10}$; the zero-dose control is a training point on both drug axes |
| | Parameter bounds | Sigmoid steepness at least $10^{-3}$; midpoint within the observed $\log_{10}$-dose range extended by its width on each side; amplitudes and interaction unbounded |
| | Function evaluations | $10^6$ for the warm start, $2 \times 10^4$ for the joint fit |

**Supplemental Table S16. Programs co-vary across perturbation responses as they do between cells.** Pearson correlation, over all pairs of programs, between the cell-to-cell correlation matrix of the programs (from the precision matrix, estimated on within-condition cell residuals) and their correlation matrix across single-perturbation responses (Methods), with each matrix's own leading directions removed first. $p$: two-sided, 10,000 permutations of the program labels. Share removed: the fraction of each matrix's eigenvalue sum held by the removed directions. On the PBMC panel the 12 single drugs cannot determine the co-variation of 20 programs, and the sampling-noise correction is not applied.

| Dataset | Single perturbations | Directions removed | Similarity | $p$ | Cell-to-cell share removed | Between-perturbation share [illegible] |
|---|---|---|---|---|---|---|
| K562 CRISPRa | 103 | 0 | 0.850 | $< 0.0001$ | 0.00 | 0.00 |
| | | 1 | 0.687 | $< 0.0001$ | 0.31 | 0.49 |
| | | 2 | 0.127 | 0.47 | 0.46 | 0.68 |
| | | 3 | 0.234 | 0.15 | 0.60 | 0.79 |
| K562 CRISPRi | 41 | 0 | 0.823 | $< 0.0001$ | 0.00 | 0.00 |
| | | 1 | 0.657 | 0.001 | 0.27 | 0.55 |
| | | 2 | 0.268 | 0.11 | 0.45 | 0.78 |
| | | 3 | 0.205 | 0.24 | 0.58 | 0.90 |
| PBMC | 12 | 0 | 0.032 | 0.66 | 0.00 | 0.00 |
| | | 1 | 0.138 | 0.081 | 0.21 | 0.42 |
| | | 2 | 0.017 | 0.83 | 0.31 | 0.68 |
| | | 3 | $-0.049$ | 0.49 | 0.40 | 0.81 |
